# Coupled hydromechanical and biochemical processes shape long-distance calcium signaling in plants

**DOI:** 10.64898/2026.11.30.770298

**Authors:** Vesna Bacheva, Israel Gabay, Muzhi Jiang, Ian Rodriguez, Weiwei Chen, Eric Wu, Sahil Desai, Nathaniel Ponvert, Jesse D. Woodson, Margaret H. Frank, Abraham D. Stroock

**Affiliations:** Smith School of Chemical and Biomolecular Engineering, Cornell University, Ithaca, NY 14853, USA; School of Integrative Plant Science, Cornell University, Ithaca, NY 14853, USA; Kavli Institute at Cornell for Nanoscale Science, Cornell University, Ithaca, NY 14853, USA; Groningen Research Institute of Pharmacy, Faculty of Science and Engineering, University of Groningen, Groningen, 9712 CP, The Netherlands; The School of Plant Sciences, University of Arizona, Tucson, AZ 85721, USA

## Abstract

Local wounding in plants triggers calcium (Ca²⁺) waves that propagate through the vasculature to distant leaves, activating defense responses. However, how whole-plant hydraulics and local cellular processes interact to determine these waves remains unclear. Here, we combine experiments and biophysical modeling in *Arabidopsis thaliana* and show that (i) wound location sets a geometrical criterion for initiating systemic Ca²⁺ waves; (ii) transpiration is the dominant driver of elicitor transport, with Ca²⁺ wave velocity increasing approximately linearly with whole-plant transpiration rate; and (iii) the temporal dynamics of local Ca²⁺ responses are largely independent of transport velocity and position. To explain these findings, we develop a model coupling whole-plant hydraulics, elicitor transport through a realistic vascular network, and local Ca²⁺ kinetics with Ca²⁺-dependent channel desensitization. Our findings support a mechanism in which whole-plant hydraulics determines whether and when systemic Ca²⁺ waves propagate, while local ion-channel kinetics govern their temporal dynamics.

## INTRODUCTION

Plants respond to localized environmental perturbations through the propagation of signals that coordinate whole-plant responses. In the context of wounding (e.g., cutting, crushing, or herbivore attack), these signals can travel locally within the damaged leaf as well as systemically through the vasculature to distant, unwounded leaves (Fig. 1a). Century-old studies of long-distance signaling in plants showed that wound-induced signals could propagate through nonliving tissues(*1–3*), leading to a hypothesis that chemical elicitors released at the wound site, referred to as ‘Ricca factors’ are transported through the xylem to trigger responses in distant tissues(*1*, *3*) (yellow points in Fig. 1b). One of the most studied responses to wounding is an increase in cytosolic calcium (Ca²⁺), which can trigger downstream defense responses (expanded view in Fig. 1b). More recent studies have identified molecular components involved in the generation and propagation of wound-induced Ca²⁺ waves. In particular, glutamate receptor-like channels GLR3.3 and GLR3.6 have been shown to be essential for systemic Ca²⁺ and electrical signaling(*4*, *5*) with distinct contributions from phloem- and xylem-associated cells(*6*). The dynamics of these responses (amplitude and duration) are further regulated by cellular processes, including Ca²⁺/calmodulin-mediated regulation of GLR channels(*7*), mechanosensitive ion channels(*8*) and plasma-membrane H⁺-ATPase pumps(*9*, *10*). Despite significant progress in identifying the underlying molecular components and processes, it remains unclear how the transport of elicitors through the vasculature is coupled to local cellular Ca²⁺ dynamics, and how this coupling depends on the physiological state, architecture of the plant, the wound location, and the kinetics of downstream reception and ion transport.

**Fig. 1.**
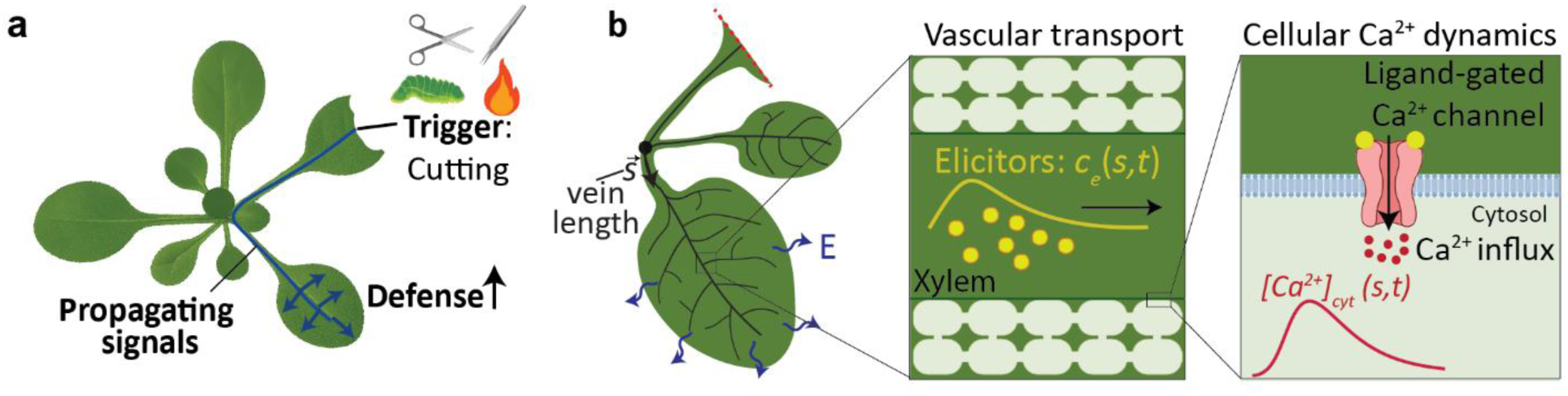
Wound-induced signaling in plants. **a**, Local wounding (e.g., burning, crushing, cutting, herbivore attack) triggers propagating signals that can travel locally in the damaged leaf or via the vasculature to distant leaves to induce systemic defense responses. **b,** Wounding one leaf by cutting, shown as the red dashed line. In the hypothesis explored in this study, the wound releases chemical elicitors at concentration *C_e_*(***s***,*t*) [M] that are carried by mass flow in the xylem along the vein path, ***s***; transpiration, *E*, from tissues downstream of the signal drives the flow (vascular transport). Along the path, the elicitors bind to ligand-gated Ca²⁺-permeable channels in the plasma membrane of the cells next to the xylem and trigger a flux of Ca²⁺ into the cytosol; the transient in cytosolic calcium, [Ca²⁺]_cyt_ (***s***,*t*), is defined by this influx balanced by Ca²⁺ efflux into the vacuole, ER, and apoplast.

Several theoretical frameworks have been developed to explain the propagation of long-distance signals based on vascular transport of chemical elicitors by mass flow from the wound site to distal tissues. These models have assumed that cellular responses, such as Ca²⁺ influx, are triggered upon arrival of elicitors exceeding a concentration threshold.(*11–13*) Our recently developed poroelastic framework provided a biophysical explanation for the origin of this mass flow by accounting for the poroelastic relaxation of tissues upon wounding coupled with transpiration.(*14*) Our framework predicted that the transport of wound-induced elicitors strongly depends on plant water relations, vascular connectivity, and wound location, although these predictions have yet to be experimentally tested. We also note a distinct set of hypotheses and models for the movement of long-distance signals based on self-propagating processes. In these models electrical or biochemical signals are regenerated through the sequential activation of neighboring cells.(*15*) Because these self-propagating mechanisms require living cells to sustain signal propagation, they cannot alone explain observations of wound-induced signaling through nonliving tissues.(*1–3*) We therefore focus on transport-based mechanisms.

While transport-based models predict the arrival of elicitors in distant leaves, they have not accounted for the cellular kinetics that determine the temporal Ca²⁺ dynamics. Furthermore, it remains unclear whether the temporal dynamics of local Ca²⁺ waves after triggering reflect the transport and availability of elicitors or are primarily determined by downstream cellular processes. Models incorporating ion-channel activity and membrane transport have reproduced the temporal dynamics of wound-induced electrical waves(*16*), while reaction–diffusion models have described the local dynamics of ROS signaling(*17*, *18*). To the best of our knowledge, there is currently no biophysical model that attempts to formally account for the origin and dynamics of mass flow, local cellular processes, and their coupling to predict the full spatiotemporal progression of wound-induced Ca²⁺ waves. Given our incomplete knowledge of the identity of the elicitors and receptors involved in Ricca-like translocation of calcium waves, a variety of biokinetic scenarios must still be considered. These scenarios include rapid local kinetics that closely follow the time evolution of local elicitor concentration, simple ligand-gated opening of ion channels, and ligand gated channels with mechanisms of desensitization.(*19*) A model that couples vascular transport of elicitors with explicit treatment of local kinetic scenarios provides a basis to constrain these scenarios by excluding cases that cannot explain the observed dynamics. Given the significant evidence for the role of glutamate receptor-like (GLR) channels in calcium signaling(*20*), we adapt the recent proposal by Yan et al.(*7*) of a three-state mechanism of calcium- and calmodulin-dependent desensitization of GLR channels to build a hierarchy of biokinetic models within our multi-scale framework (see SI Section S3.B and Fig. S7 for scenarios).

Here, we combine complementary experimental and mathematical modeling approaches to investigate how whole-plant hydraulics and local cellular processes shape wound-induced Ca²⁺ waves. We study wound-induced Ca²⁺ signaling in *Arabidopsis thaliana* using a reporter line that constitutively expresses R-GECO1.2, a genetically encoded, red Ca²⁺ indicator, in which increased cell- and tissue-lever fluorescence intensity scales with increased Ca²⁺ binding(*13*). We therefore assume that changes in fluorescence intensity reflect real-time changes in cytosolic Ca²⁺ concentration (SI Section S1). We perform wounding at different locations along the leaves and introduce an approach that allows simultaneous measurements of whole-plant transpiration and Ca²⁺ dynamics following a wounding event (Materials and Methods; Figs. S3 and S12). Numerically, we extend our previous hydraulic framework to couple whole-plant hydraulics and elicitor transport through a realistic vascular network with a kinetic model of cellular Ca²⁺ processes (SI Section S1 and Fig. S1). We first investigate how wound location and transpiration affect Ca²⁺ wave propagation into unwounded leaves (Figs. 2–3). We then extract local Ca²⁺ waveforms from experimental data to examine their dependence on position along the leaf and transpiration state (Fig. 4) and use the coupled model to explain these experimental observations (Fig. 5).

**Fig. 2.**
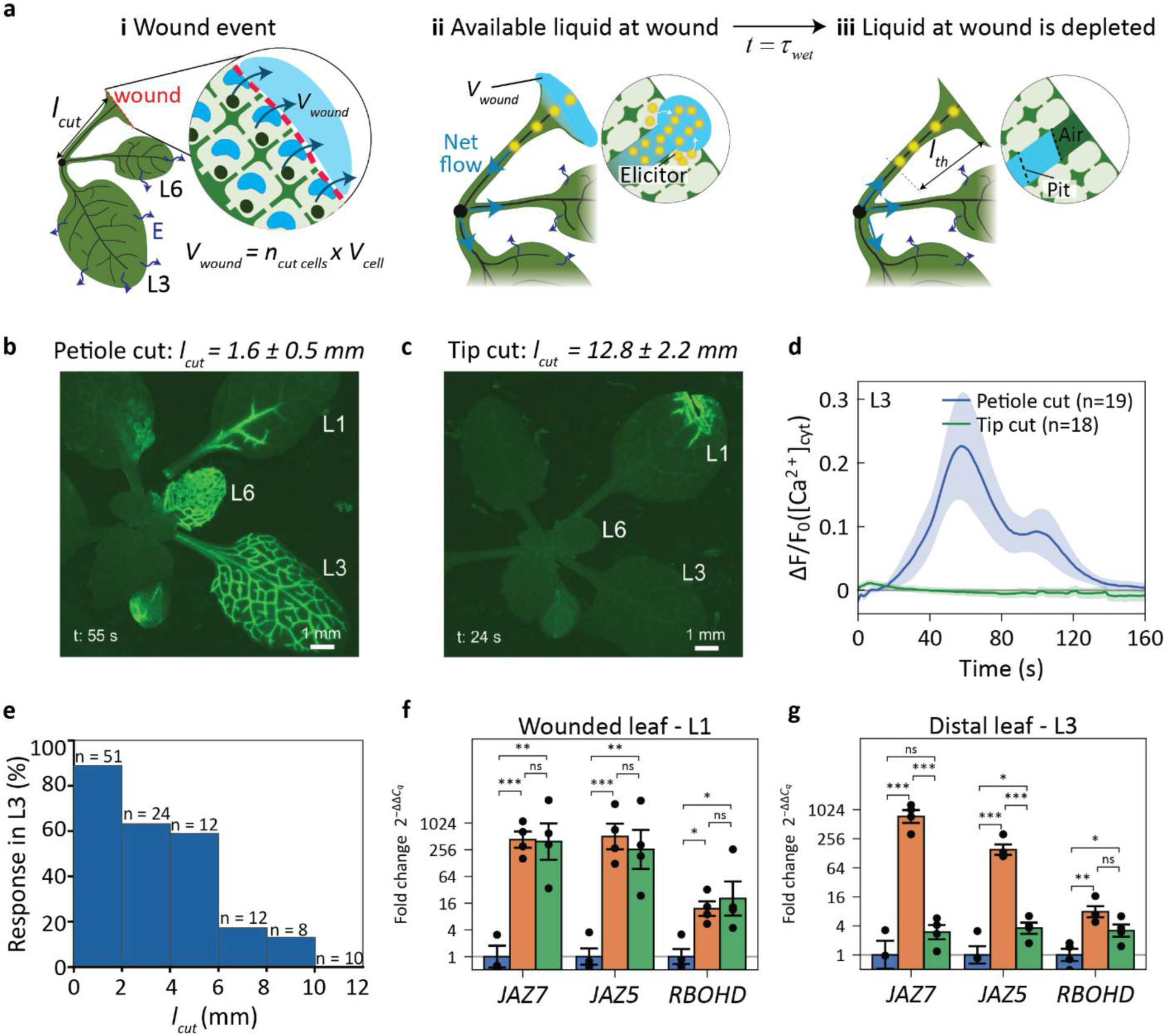
Effect of wound location on wave transmission and gene expression in local and distal leaves. **a,** Detailed representation of steps in wave initiation: (i) A cut on leaf 1 (L1) releases a volume of symplastic water, *V_wound_* [m³] into the apoplast, driving a mass flow that carries chemical elicitors toward non-wounded leaves. The location of the wound is defined by its distance, *l_cut_* [m] from the stem. (ii) The mass flow moves first from the wound toward the stem node, then along the transpiration stream into leaf 3 (L3) and leaf 6 (L6). (iii) Upon water depletion at the wound site (after Δ*t* = τ_wet_ [s]), the xylem water is pinned at pit membranes, tension re-establishes, and flow reverts to the normal transpiration path in all three leaves. The maximum distance an elicitor is carried by the mass flow from the wound surface is denoted as *l_th_* [m]. **b-c,** Fluorescence images of a plant wounded near the stem of L1 (defined as a petiole cut with *l*_cut_ < 2.1 mm) (b) and of a plant wounded at the leaf tip (defined as a tip cut with *l*_cut_ > 10.6 mm) (c). The images show that the Ca²⁺ wave reaches distal L3 and L6 for the petiole cut (b) but remains local and does not propagate into distal leaves for the tip cut (c). Time-lapse videos are provided in Movies S1 and S2. **d,** Average time-courses of area-integrated normalized fluorescence intensity of R-GECO calcium reporter, ΔF/F_0_ (or effective cytosolic concentration of calcium, [Ca²⁺]_cyt_) in L3 as a function of time (t = 0 indicates the cut time) for petiole cuts (blue curve, n = 19) and tip cuts (green curve, n = 18). **e,** Experimental observations of the percentage of cuts for which L3 showed an increased [Ca²⁺]_cyt_ upon cutting leaf L1 (as in the blue curve in Fig. 2d) as a function of the cut length, *l_cut_* (n = 117 cuts; n per bin on the figure). The percentage decreases with increasing *l_cut_*, and no response is observed beyond 10 mm; the model predicts *l_th_* between about 4 and 13 mm (see SI Section S2.A and Fig. S4 on model prediction). **f-g,** Relative expression of the defense marker genes *JAZ7*, *JAZ5* and *RBOHD*, measured by RT-qPCR in the wounded leaf L1 (f) and the distal leaf L3 (g) 30 min after a petiole or tip cut. Values are normalized to unwounded controls. Error bars represent the standard error (n = 3–4). Statistical analysis was performed on ΔCq values for each gene separately using one-way ANOVA followed by Tukey’s HSD test (α = 0.05). Different asterisks indicate significant pairwise differences. In **g**, for tip cut versus control, the differences had p values close to 0.05: for *JAZ5* * indicates p = 0.0473; and for *RBOHD* * indicates p = 0.0431. All pairwise comparisons and corresponding *P* values are provided in SI Table S5.

**Fig. 3.**
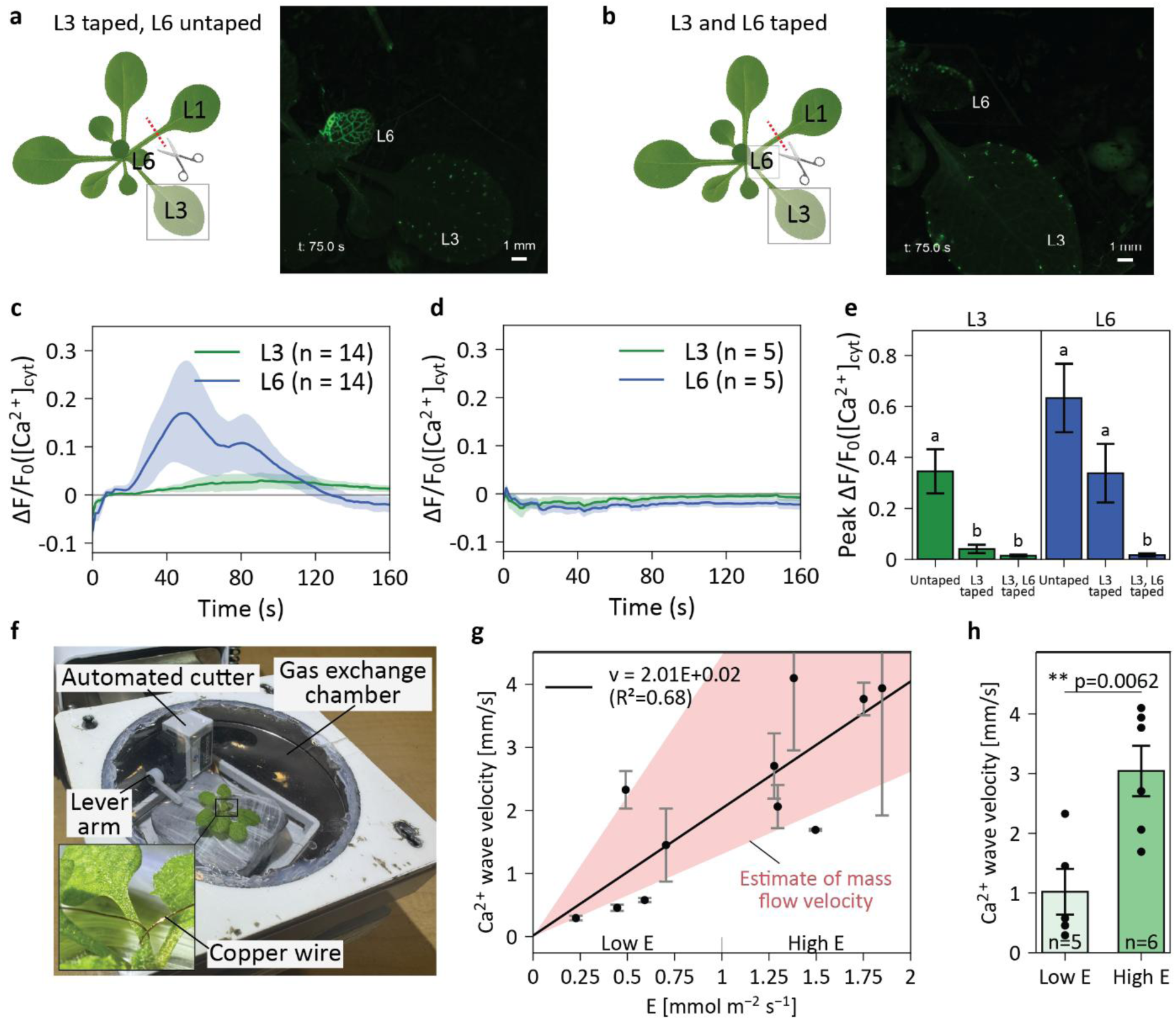
Transpiration rate controls transmission and velocity of distal waves. **a-b,** Illustration and fluorescence image of the *Arabidopsis thaliana* rosettes where transpiration of L3 was suppressed by sealing both leaf surfaces with tape while L1 was wounded by a petiole cut (a) and where transpiration of both L3 and L6 was suppressed by sealing their surfaces while L1 was wounded by a petiole cut (b). Time-lapse videos are provided in Movies S3 and S4. **c-d,** Average time-courses of area-integrated normalized fluorescence intensity from L3 (green curves) and L6 (blue curves) for *n* replicates (*n* = 14 in c, *n* = 5 in d) for the case shown in (a) (L3 taped – (c)) and in (b) (both L3 and L6 taped – (d)). The reported intensities were normalized by leaf area to account for the different leaf areas of L3 and L6. **e,** Normalized peak fluorescence ΔF_max_/F_0_ ([Ca²⁺]_cyt_), for L3 and L6 across the three conditions (L3 taped, L3 and L6 taped, and untaped control) from time-courses shown in c and d; distal wave was detected only in untaped leaves. **f,** Experimental setup for simultaneous wounding and whole-plant gas-exchange measurements. The L1 petiole was wounded by an automated cutter: a motor arm pulled a copper wire (shown in expanded view within inset) that cut through the petiole when triggered. Fig. S12 and Movie S5 provide a detailed illustration of the cutter design and function within the chamber. **g,** Ca²⁺ wave velocity, *v* [mm s⁻¹], in L3 as a function of the whole-plant transpiration flux, *E* [mmol m⁻² s⁻¹]. Each point represents one plant (SI Table S9) in which transpiration, *E*, was set by tuning the light intensity, PAR (0 – 350 μmol m⁻² s⁻¹), at fixed VPD (0.8 kPa) (see SI Table S8 on choice of VPD). The velocity increases approximately linearly with *E* (solid line, linear regression; R² = 0.68). The red shaded region shows a model-predicted estimate of the mass flow velocity as function of *E*. **h,** Binned values of Ca²⁺ wave velocities from (g) in the low-E and high-E regimes (low E, *n* = 5; high E, *n* = 6), velocity is significantly higher at elevated transpiration (**p = 0.0062). Statistical analysis in e and h was performed using two-sided Welch’s *t*-tests. In e, comparisons were performed within each leaf across treatments; different letters indicate significant differences (*p* < 0.05).

**Fig. 4.**
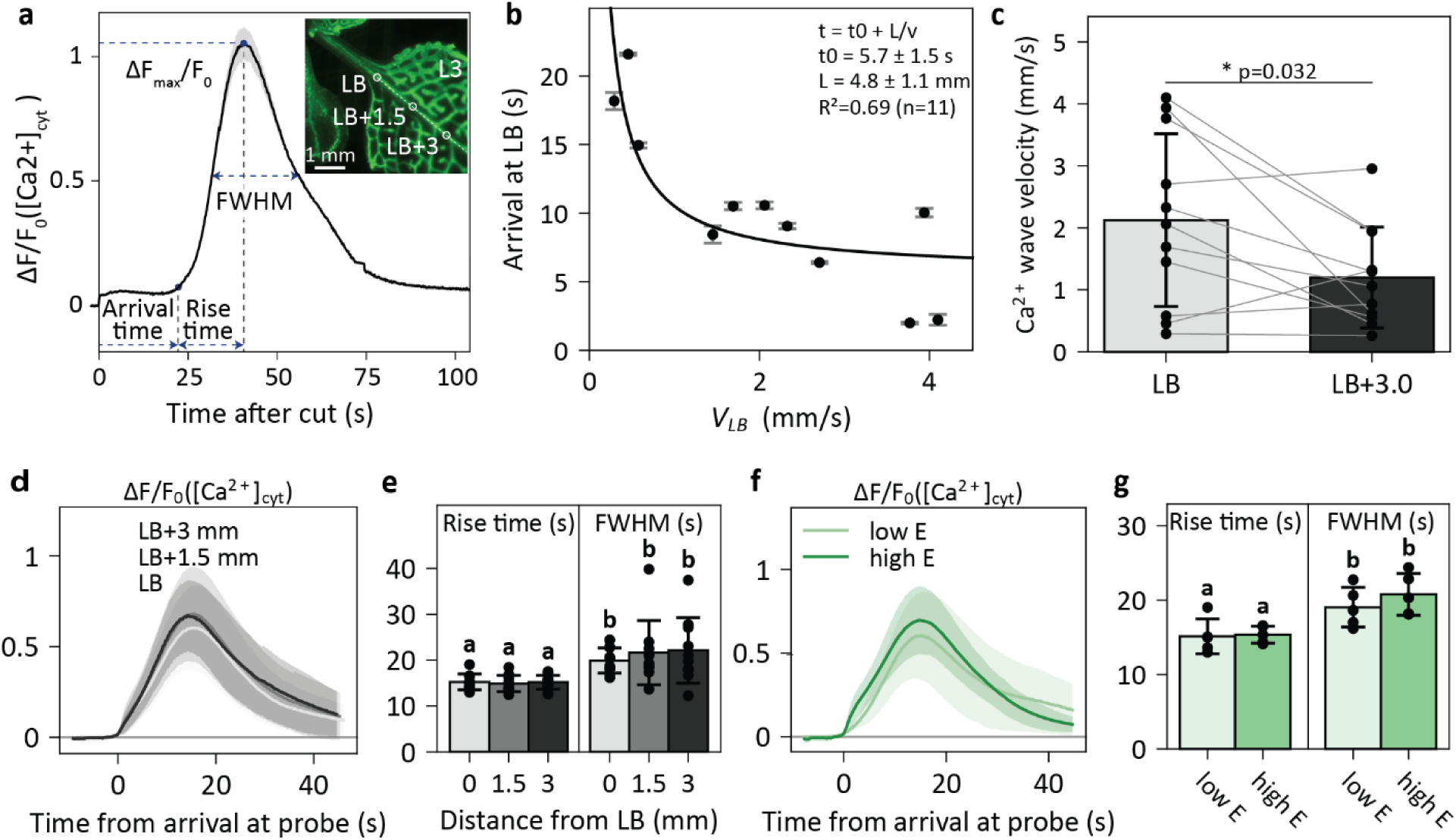
Calcium dynamics in the distal leaf are independent of wave velocity, leaf position and transpiration rate. **a,** Representative time course of the normalized fluorescence intensity of the calcium wave, ΔF/F_0_ ([Ca²⁺]_cyt_) captured in a region of interest along the midrib of a distal leaf (L3) following a petiole cut of L1. The wave was obtained by averaging the fluorescence intensity measured at three slightly shifted positions around the region of interest. The grey shaded region represents the variability across these measurements (see Materials and Methods and Fig. S15 on wave detection). Four waveform parameters were extracted from every recording: arrival time, the delay between the cut and the onset of the local wave; rise time, from the onset to the peak; peak amplitude, Δ*F_max_*/*F_0_*; and the full width at half maximum, FWHM [s]. Inset shows fluorescence image of L3 and indicates the three regions of interest (ROI) at which the local dynamics were measured along the midrib: the leaf base (LB), 1.5 mm distal to it (LB+1.5) and 3 mm distal to it (LB+3). **b,** Arrival time of the wave at the leaf base as a function of the local wave velocity at the leaf base, *v_LB_* (each point is one individual plant and wounding event, *n* = 11). The arrival time decreases with velocity over the measured range (hyperbolic fit, R^2^ = 0.69). **c,** Calcium wave velocity measured at LB and at LB+3 within the same plants for the same wounding event for the replicates in (b) (grey lines connect paired measurements of the same plant; *n* = 11). The velocity decreases significantly between these two regions (p = 0.032). **d,** Mean Δ*F*/*F_0_* traces at the three ROI, aligned to the arrival time of the wave at each probe (shading represents the standard deviation, *n* = 10). The waveforms superimpose, showing that the peak amplitude and the overall shape of the wave are preserved along the leaf**. e,** Rise time (left) and FWHM (right) at the three regions of interest, 0, 1.5 and 3 mm from the leaf base, pooled across experiments (*n* = 10) evaluated on curves in d. **f,** Mean Δ*F*/*F_0_* traces in low-E (E < 1 mmol m^−2^ s^−1^) and high-E (E > 1 mmol m^−2^ s^−1^) regimes, aligned to the arrival time of the wave at the probe (shading represents the standard deviation, n = 5); the two waveforms are indistinguishable within the plant-to-plant variability. **g**, Rise time and FWHM under low and high transpiration, measured at the leaf base (n = 5) extracted from curves in f; individual measurements are overlaid on bars. Data in (b–c) are from the 11 plants shown in Fig. 3g–h. The waveform parameters in (d–g) were extracted from the same dataset, but only 10 plants were included, as the recording duration for one plant was insufficient to determine the FWHM. Statistical analysis in e was performed using one-way ANOVA followed by Tukey’s HSD test, and in g using two-sided Welch’s *t*-tests (α = 0.05).

**Fig. 5.**
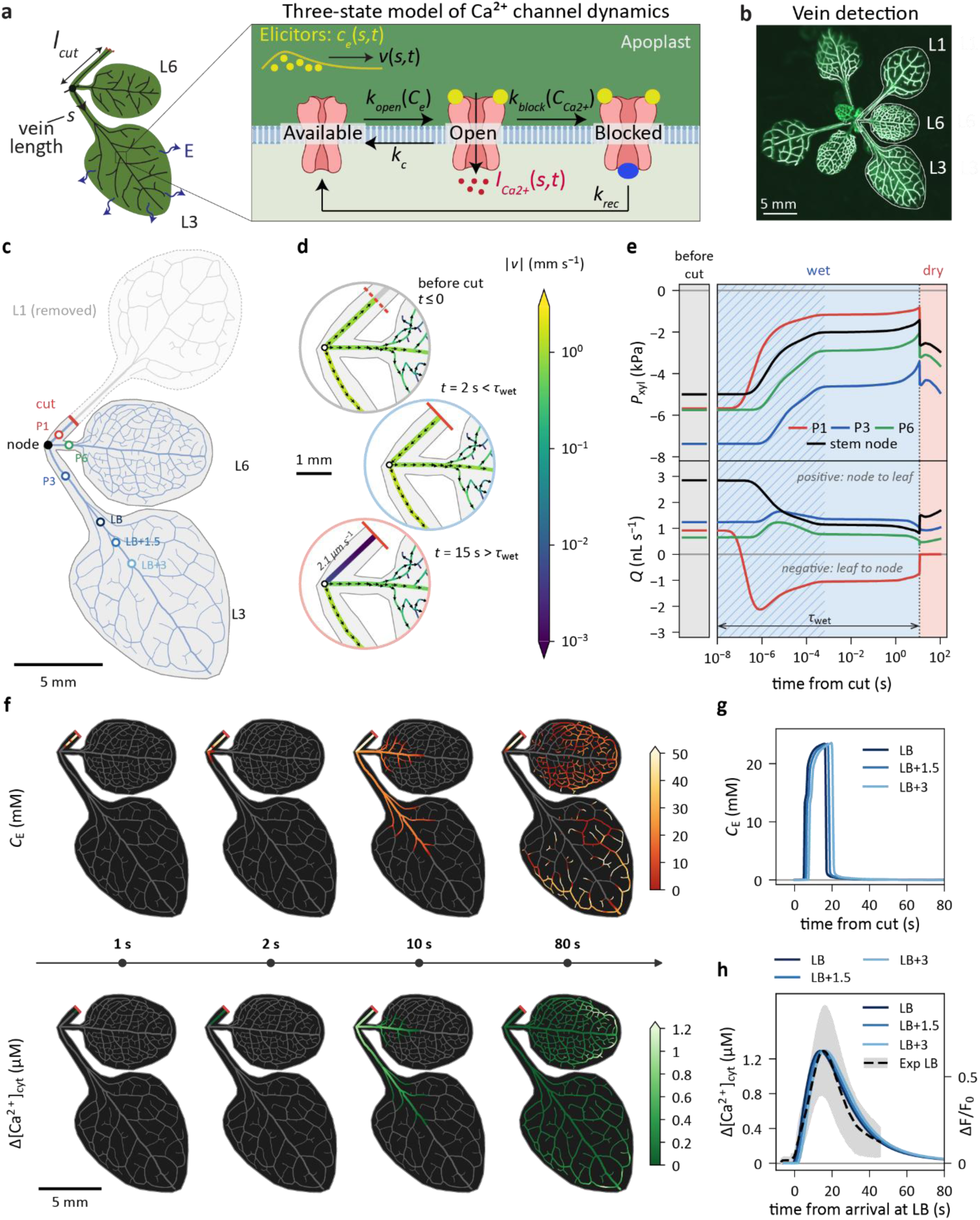
A model of elicitor transport and calcium dynamics reproduces whole-plant calcium signaling. **a**, Three-state model of Ca²⁺ channel dynamics. Left: the wounded leaf, cut at a distance *l*_cut_ from the stem node, the vein path ***s*** to the distal leaves L3 and L6, and their transpiration, *E*. Right: elicitors at concentration *C*_e_(***s***,*t*) are carried by the xylem flow at velocity *v*(*s*,*t*) and bind to ligand-gated Ca²⁺ channels on the cells they pass. Each channel is in one of three states: available, open or blocked. Elicitor binding opens available channels at rate as function of the concentration of elicitors *k*_open_(*C*_e_) [s^−1^]; open channels close at rate *k*_c_ [s^−1^]; or, as cytosolic Ca²⁺ rises, enter the blocked (desensitized) state at rate *k*_block_(*C*_Ca_)[s^−1^], from which they recover at rate *k*_rec_[s^−1^]. Open channels carry the Ca²⁺ influx, *I*_Ca2+_(***s***,*t*), into the cytosol. **b**, Fluorescence image of the rosette, from which the model geometry is extracted. We focus our numerical analysis on three leaves, L1, L3 and L6, which share a direct vascular connection. White lines mark the margins and the venation of these three leaves. **c**, Model geometry: venation and margins of L1, L3 and L6 traced from the image in b, with L1 cut through its petiole (red line). Symbols mark the probes on the petioles of L1, L3 and L6 (P1 in red, P3 in blue and P6 in green) and along the L3 midrib (LB, LB+1.5 and LB+3). **d,** Xylem flow around the node before cut (*t* ≤ 0, top), after cut while the wound supplies water (*t* = 2 s, middle) and after the wound liquid is depleted (*t* = 15 s, bottom). The color map shows the magnitude of the water velocity, |*v*| (log scale), and the arrows show the flow direction. The flow into L3 and L6 remains in the same direction (from stem to leaf margins); only its source changes, from the water supplied by the stem node (through the roots, top), to water released at the wound (*V*_wound_) and from the stem at early times (middle) to water arriving from the stem again at later times (bottom). After depletion, a slow flow (∼2 µm s⁻¹) runs from the node into the remaining L1 petiole. **e,** Xylem pressure, *P_xyl_*, and volume flow, *Q* (positive from the node toward the leaf and negative from the leaf toward the node), at the stem node and at locations P1, P3 and P6 along each petiole (labeled in (c)). The background colors separate the phases: blue, the wet phase, while the wound supplies water; red, the dry phase, after the wound liquid is depleted. Within the wet phase, the hatching marks the initial transient, which represents the fast pressure wave and lasts until P_xyl_ has relaxed to its wet-phase value. The cut relaxes the xylem tension within milliseconds, and wound liquid flows through the remaining L1 petiole toward the node. At *τ_wet_* the wound is empty and the xylem tension recovers. **f**, Predicted elicitor concentration, *C*_e_(***s***, *t*) (top), and concentration of Ca²⁺ above its resting value, Δ[Ca²⁺]*_cyt_*(***s***, *t*) (bottom), at four times after the cut (Movie S6). At *t* = 1 s the elicitors have entered the remaining L1 petiole. At *t* = 2 s the elicitor is carried as one packet by the transpiration stream along the petioles of L3 and L6, with Ca²⁺ elevated along the path behind it. At *t* = 10 s the transpiration stream has carried them along the petioles of L3 and L6 into both leaves, past LB+3, with Ca²⁺ elevated along their path. At *t* = 80 s the elicitors are in the outer veins and Ca²⁺ has spread over the vein network. **g, h,** *C*_e_ (g) and Δ[Ca²⁺]_cyt_ (h) at LB, LB+1.5 and LB+3 (blue lines) against time from the cut (g) and from arrival at LB (h). In h, the measured mean ΔF/F₀ at LB (black dashed line, *n* = 10; shading, standard deviation) is aligned at arrival as in Fig. 4d and scaled to the model peak at LB (right axis). The parameters of this case are given in SI Section S4.A.

## RESULTS

### Wound location affects wave transmission and systemic gene expression

Previous studies have shown that the propagation of systemic wound signals depends on vascular connectivity between wounded and distant leaves.(*4–6*) However, the role of wound location along the leaf in determining whether a systemic signal is triggered remains unclear. To investigate this dependence, we consider a cutting wound made at a distance *l*_cut_ from the stem (Fig. 2ai). We hypothesize that a cutting wound releases symplastic water into the apoplast, initiating a mass flow toward unwounded distant leaves that carries elicitors released at the wound site. Until this volume of wound liquid (*V*_wound_) is depleted, the wound serves as an additional water source, feeding transpiration demand and hydraulic relaxation of all leaves hydraulically coupled to the wounded leaf (Fig. 2aii). During this period, mass flow travels from the wound site toward the stem, i.e., opposite to the usual direction of transpiration. Once this flow depletes *V*_wound_, the xylem re-establishes tension at the border pit membrane at the vessels, the reverse flow from the wound to the stem stops, and the roots are reestablished as the sole source of transpiration to all three leaves (Fig. 2aiii). In order for this process to initiate signals to distant leaves, the distance traveled by elicitors from wound to stem, *l_th_* must be longer than the cut length, *l_cut_*: *l_th_* > *l_cut_*, such that the elicitors can reach the stem, from where they can be then carried by the transpiration stream to distal leaves. See SI Section S2.A, Fig. S4 for additional explanations of *l_th_*.

Snapshots of fluorescence R-GECO responses to Ca²⁺ waves in Figs. 2b and 2c provide qualitative support for this hypothesis. Cutting L1 (leaf 1) at a distance shorter than the threshold (*l*_cut_ < *l*_th_; petiole cut, Fig. 2b) results in a Ca²⁺ wave in L3 (leaf 3) and L6 (leaf 6), while cutting at a longer distance (*l*_cut_ > *l*_th_; tip cut, Fig. 2c) only results in a local response (Movies S1 and S2). Fig. 2d quantifies this reproducible effect in averaged time courses of R-GECO intensity of L3. For cuts made near the stem (petiole cut, blue curve), the Ca²⁺ wave traveled into L3, whereas for cuts far from the stem (tip cuts, green curve), calcium levels remained at baseline. In Fig. 2e, for numerous cuts (one per biological replicate) that span a range of values of *l*_cut_, we quantify this threshold effect: the probability of observing the R-GECO fluorescence in L3 passes from above 50% for *l*_cut_ below 6 mm to below 20% for *l*_cut_ above 6 mm. Our model predictions are consistent with these experimental observations. The threshold distance, *l*ₜₕ, depends on both the volume of liquid available at the wound and the cross-sectional area of the xylem at the cut site. Within the estimated ranges of these two parameters, *l*ₜₕ varies between approximately 4 and 13 mm (SI Section S2.A and Fig. S4b). This broad range, arising primarily from uncertainty in the available wound liquid volume, is consistent with the gradual transition observed experimentally (Fig. 2e): Ca²⁺ waves in L3 are frequently observed for *l*_cut_ below 6 mm, occasionally observed between 6 and 10 mm, and absent beyond 10 mm.

We then ask whether wound location (petiole vs. tip cut), and thus the presence of a distal calcium response, also affects downstream expression of defense marker genes (*JAZ7*, *JAZ5*, *RBOHD* (Materials and Methods, Fig. S13 and Tables S5 and S6). In the wounded leaf, all three marker genes were upregulated under both cut conditions, indicating that the local wound response is not impacted by the cut location (Fig. 2f). In the distant unwounded leaf, petiole cutting led to a significant upregulation of all three wound-response marker genes (Fig. 2g). Tip cutting led to a modest, but significant, upregulation of *JAZ5* and *RBOHD* expression (P = 0.047 and 0.043), whereas expression *JAZ7* was not significantly different from the unwounded control. Together, these results suggest that wound location determines whether a systemic Ca²⁺ wave is triggered and travels into a distant leaf, and that marker genes for defense responses are correlated with the activation of a systemic Ca²⁺ wave into the unwounded leaf. However, the weaker upregulation observed following tip cutting suggests that other signaling pathways may also contribute to systemic defense gene activation.

### Transpiration flux controls waves velocity

A second hypothesis of our model is that both poroelastic relaxation and transpiration fluxes contribute to the mass flow driving elicitor transport after wounding and therefore affect the wave transmission velocity. Early observations by Ricca(*3*) demonstrated that increasing atmospheric humidity could suppress systemic responses in *Mimosa pudica*, which were restored upon exposure to dry air. More recently, Gao et al.(*21*) showed that reducing transpiration in receiving leaves by wrapping them in aluminum foil slowed both the propagation of wound-induced electrical waves and the transport of fluorescent tracers through their petioles.

We therefore first test the role of transpiration by reducing transpiration through similar approach to that used by Gao et al.(*21*) by taping the distant leaf, L3 (Fig. 3a and Fig. S14a) or both leaves, L3 and L6 (Fig. 3b and Fig. S14b). We have shown previously that taping suppresses transpiration in several plant species.(*22*, *23*) As shown qualitatively in the fluorescence micrographs in Figs. 3a and 3b, we only detect distal Ca²⁺ waves in untaped leaves, suggesting that transpiration plays is an essential role in driving the mass flow-based movement of elicitors to distant leaves. In Figs. 3c-3e, we quantify this highly reproducible effect of suppressing transpiration on the time-course of fluorescence in distal leaves (Fig. 3c-d), with significant suppression of the peak intensity (ΔF_max_/F₀) in taped leaves (Fig. 3e).

To quantify this dependence further, we performed experiments in a gas-exchange chamber with an in-situ cutting technique that allowed for simultaneous measurements of transpiration rate and the transient Ca²⁺ dynamics after wounding (Fig. 3f, Materials and Methods and Fig. S3). The in-situ cutter used a copper wire (inset, Fig. 3f). This wire was anchored at both ends, looped around the petiole of leaf one (inset in Fig. 3f), and passed through a lever arm. Remote actuation of a motor rapidly changed the orientation of the lever arm, pulling the copper wire, and cutting all the way through the petiole (Movie S5). This automated cutting mechanism allowed wounding without opening or disturbing the chamber, therefore maintaining controlled conditions while transpiration and Ca²⁺ dynamics were continuously measured. See Materials and Methods and Fig. S5 for the characterization of cuts made by this technique. At fixed vapor pressure deficit (VPD = 0.8 kPa) within the chamber, we adjusted photosynthetically active radiation (PAR = 0 – 350 µmol m^−2^ s^−1^) to vary transpiration rate, *E*. We measure the velocity of Ca^2+^ waves, *v* [mm s⁻¹] by tracking the arrival time of R-GECO fluorescence at adjacent locations along the midrib of leaf 3 (see Materials and Methods and Fig. S15). We observed that Ca²⁺ wave velocity increased with transpiration rate (Fig. 3g) in a manner that is consistent with predictions of linear dependence from a simple model (shaded region in Fig. 3g). This model assumes that the slope is *v̅A_leaf_*/*A_xyl_* [m^3^ mol^−1^], where *v̅* is the molar volume of water, *A_leaf_* is the area of the leaf from which transpiration occurs (in this case leaf 3), and *A_xyl_* is the cross-sectional area of the xylem (parameter values in SI Table S2). This model assumes that the observable velocity of propagation of R-GECO signal is set by the velocity of the elicitors. We will discuss this assumption in the context of a more detailed model below. Taken together, these results suggest that transpiration is the dominant contributor to the mass flow that carried elicitors to distal leaves. As we will discuss in more detail below and in SI Section S4.B, we expect that the contribution of poroelastic relaxations to this process is negligible for the dry cut wounding scenarios explored here.

### Local Ca²⁺ dynamics are independent of mass flow and position

We have shown that wound location and transpiration affect the initiation and propagation of Ca²⁺ signals in distant leaves, consistent with elicitor transport driven by mass flow. However, it remains unclear whether mass flow also determines the local dynamics of Ca²⁺ signals once they are initiated, or whether these dynamics are governed by downstream cellular processes. To address this question, we examine how local Ca²⁺ response depends on the position along the leaf and transpiration rate. We focused on three regions of interest (ROI) along the midvein: the leaf base (LB), 1.5 mm distal to LB (LB + 1.5), and 3 mm distal to LB (LB + 3). Within these ROIs, we characterized the local Ca²⁺ response by four waveform parameters: arrival time (from the wound), rise time, which is time from arrival of wave to the peak, peak amplitude (ΔF_max_/F₀), and full width at half maximum (FWHM) (Fig. 4a). We extracted these measurements from the same experiments plotted in Fig. 3g–h, with one plant removed due to insufficient timelapse data to capture FWHM.

As expected for a wave transported by mass flow, the arrival time at the leaf base decreases with increasing wave velocity (Fig. 4b). In an advection-dominated regime, the time required for an elicitor to reach a given location is set primarily by the distance travelled and the local mass-flow velocity, such that faster flow results in earlier wave arrival. Moreover, the wave slows as it propagates through the leaf, with velocity decreasing significantly between the leaf base and 3 mm downstream (Fig. 4c); this decrease with distance is expected because, by mass conservation, the transpiration stream in the xylem is progressively depleted by lateral efflux into the leaf tissue along its length (Bacheva et al., 2025, See SI Section S1.B). Despite a decrease in velocity along the midvein, the local Ca²⁺ waveforms measured at different positions along the midvein remain largely unchanged (Fig. 4d): neither rise time nor FWHM changes significantly with position (Fig. 4e). We observe the same behavior when altering transpiration rates. Although low and high transpiration produce an approximately threefold difference in wave velocity (Fig. 3h), the local Ca²⁺ waveforms remain similar (Fig. 4f), with no significant differences in rise time or FWHM (Fig. 4g). In other words, once the elicitors arrive and initiate the Ca²⁺ wave, local calcium dynamics are independent of the mass flow that delivered it. This independence suggests that the shape of the downstream Ca²⁺ wave could be set by local cellular downstream processes, a feature not captured by previous transport-only models (see SI Sections S3.B to S3.D, Figs. S7 to S10).

### A coupled mass flow with transport–calcium model explains whole-plant Ca²⁺ dynamics

Our previous hydraulic framework described how wound-induced mass flow transports elicitors through the vasculature.(*14*) However, this framework did not account for the downstream cellular processes governing local Ca²⁺ dynamics. Here, we extend the model by coupling whole-plant hydraulics and elicitor transport with a kinetic model of Ca²⁺ signaling. We examine different assumptions regarding the architecture of the vascular network and cellular Ca²⁺ kinetics (SI Section S1.A and S3) to identify which mechanisms can explain our experimental observations. Below we present a model that is qualitatively and quantitatively consistent with the observed Ca²⁺ wave propagation and local dynamics (Fig. 5). SI Section S1 presents our coupled model of hydrodynamics and biokinetics; we solve this model with COMSOL Multiphysics (SI Section S4).

To model local Ca²⁺ dynamics, we assume that arriving elicitors bind ligand-gated channels, initiating Ca²⁺ influx into the cytosol that is then balanced by efflux into the vacuole, ER, and apoplast. Following Yan et al.(*7*), we assume these channels have three states: available (A), open (O), and blocked (B) (Fig. 5a and Fig. S2). Elicitor binding opens available channels at a rate set by the elicitor concentration, *k*_open_(*C*_e_) [s^−1^]. Open channels either close at a rate *k*_c_ [s^−1^], or, as cytosolic Ca²⁺ rises, become blocked at Ca²⁺-dependent rate, *k*_block_(*C*_Ca_)[s^−1^]. Blocked channels slowly recover to the available state at a rate *k*_rec_[s^−1^] (parameter values in SI Table S2). The blocked state is consistent with Ca²⁺/calmodulin-mediated desensitization of GLR channels through binding to their C-terminal domain.(*7*) To construct the model geometry, we use anatomical data from a plant used in our experiments (Fig. 5b,c; SI Section S1.A and Fig. S1). We trace the veins and leaf margins of L1, L3, and L6 from fluorescence images of the rosette and simulate a cut through the petiole of L1, as in the experiments. We examine the model predictions at the same positions as in the experiments: LB, LB+1.5 mm, and LB+3 mm along the L3 midrib.

Consistent with Bacheva et al.(*14*), the coupled model predicts distinct hydromechanical responses following wounding (Fig. 5d,e). Before wounding, the xylem is under negative pressure, and transpiration drives water flow from the stem toward the leaves (in Fig. 5d, the color shows the magnitude and the arrows the direction of the flow). Cutting the L1 petiole releases water from the surrounding tissues, causing a rapid relaxation of xylem tension that propagates through the vascular network within less than a millisecond (Fig. 5e; hatched area for *t* < 10^−3^ s). This initial pressure disturbance travels at high speeds, but due to its short duration, this disturbance generates minimal mass flow and negligible displacement of elicitors. This pressure wave may trigger some downstream mechanobiological response, but we are not aware of any documentation of distal responses on these short timescales.(*11*, *12*, *14*) Following this initial relaxation, while wound liquid remains available at the wound site (wet phase, *t* < *τ_wet_* = 11.8 s), transpiration draws water from the wound toward the stem through the remaining L1 petiole, reversing the direction of flow relative to the pre-wound state (Fig. 5d). This water subsequently enters the receiving leaves L3 and L6, maintaining flow from the stem toward the leaf tip. Importantly, this reverse flow in L1 persists only while wound liquid is available, providing a finite time window for elicitors to reach the stem and enter the receiving leaves. This mechanism explains the dependence of systemic Ca²⁺ wave initiation on wound location (Fig. 2): wounds farther from the stem (*l_cut_* > *l_th_*) may not sustain reverse flow long enough for elicitors to reach distant tissues (Movie S7). Once the wound liquid is depleted (dry phase), xylem tension recovers, reverse flow in L1 stops, and the stem (fed by the root system) becomes the sole source of water supporting transpiration. The direction of flow in L3 and L6 remains unchanged (bottom plot of flow, *Q* in Fig. 5e). Under these conditions, transpiration governs the sustained mass flow, consistent with the experimentally observed dependence of Ca²⁺ wave velocity on transpiration (Fig. 3); the poroelastically driven flow that we (*14*) and others (*24*) have explored does not play a significant role for the dry cut scenarios studied here (see SI Section S4.B and Fig. S11 for additional discussion). The model also predicts a decrease in axial flow velocity along the receiving leaf (Fig. S17), consistent with the experimentally observed slowing of Ca²⁺ wave propagation (Fig. 4c).

Using this coupled model, we can reproduce the propagation of Ca²⁺ waves along the leaf and the local Ca²⁺ waveforms observed experimentally. Fig. 5f shows the predicted transport of elicitors and the resulting Ca²⁺ dynamics at different times (1, 2, 10, and 80 s) following wounding (Movie S6). The elicitors enter the remaining L1 petiole and reach the stem node (*t* = 2 s). They are then transported by the transpiration stream into L3 and L6, triggering Ca²⁺ waves along their path. In the model, the Ca²⁺ response at a given position begins about 1 s after the elicitors arrive (SI Section S3.C), which supports the assumption that the velocity of the Ca²⁺ wave follows that of the elicitors. Qualitatively, we note that the Ca²⁺ response emerges and then persists after the passage of the plug of elicitors. Fig. 5g-h shows the quantitative predictions from Fig. 5f at three positions along the L3 midrib. Although the elicitor plug passes each position within a about ten seconds (Fig. 5g), cytosolic Ca²⁺ remains elevated for tens of seconds (Fig. 5h). Moreover, the predicted local Ca²⁺ dynamics are largely independent of the mass flow velocity and position along the leaf, consistent with our experimental observations (Fig. 4d-g).

Previous measurements of glutamate, a proposed wound-induced elicitor, have shown that it can remain elevated for much longer than the Ca²⁺ transient.(*13*) This suggests that the return of Ca²⁺ to baseline cannot be explained by elicitor availability alone and instead requires downstream mechanisms regulating channel activity. We find that Ca²⁺-dependent channel desensitization plays a particularly important role in reproducing these observations. With desensitization, Ca²⁺ rises and subsequently decays even while elicitors remain present. In contrast, removing desensitization causes Ca²⁺ to remain elevated for as long as elicitors persist (Fig. S7). Taken together, these results show that while mass flow determines when elicitors arrive and initiate Ca²⁺ waves, the local Ca²⁺ dynamics are governed by downstream cellular processes, including the kinetics of ligand-gated channels.

## DISCUSSION

Wound-induced Ca²⁺ waves have been extensively studied, particularly following the development of genetically encoded Ca²⁺ reporters. However, important questions remain regarding the upstream triggers of these signals, their dependence on plant physiology and architecture and how downstream responses may relate to the details of the kinetics of receptors and ion channels. Here, we combine complementary experimental and modeling approaches to investigate how whole-plant hydraulics and local cellular processes shape wound-induced Ca²⁺ responses. For dry wounds, we show experimentally that there is a threshold wound distance from the stem (∼5 mm in *A.th.)*, beyond which the mass flow induced by wounding is insufficient to transport elicitors to distant leaves and thus trigger systemic Ca²⁺ waves. While previous studies have established the importance of vascular connectivity between wounded and receiving leaves(*4–6*), our results demonstrate that connectivity alone is insufficient to ensure systemic wave initiation. Instead, the location of the wound relative to the maximum distance over which wound-induced mass flow can transport elicitors provides a quantitative criterion for successful wave transmission. This threshold is not expected to be universal but rather to depend on the detailed geometry of the wound and the wounded tissue, plant hydraulic properties, vascular architecture, and the physiological conditions under which wounding occurs (see SI Section S2.A).

We further show that transpiration is the dominant driver of elicitor transport under dry-wound conditions (i.e., without the addition of external water to the wound site). Suppressing transpiration in distant leaves prevents detectable distal Ca²⁺ waves, while increasing transpiration accelerates their propagation velocity. Previous studies have demonstrated qualitatively that transpiration influences systemic wound signaling.(*3*, *21*, *25*) Here, we introduce an experimental approach that enables simultaneous measurements of whole-plant transpiration and Ca²⁺ dynamics following a wounding event. These measurements reveal an approximately linear relationship between transpiration and Ca²⁺ wave velocity, providing quantitative support for an advection-dominated transport mechanism in which the observed Ca²⁺ wavefront reflects the movement of elicitors through the vasculature. These findings highlight the importance of accounting for plant water relations and wound location when interpreting and comparing wound-induced Ca²⁺ signaling across experimental conditions. In addition, our experiments and model predict a slower, or possibly absent, systemic Ca²⁺ wave in non-transpiring plants, raising the question of whether an alternative signaling pathway takes over when transpiration is minimal.

Despite the strong dependence of wave initiation and propagation on hydraulic conditions, we find that the temporal dynamics of local Ca²⁺ responses remain largely unchanged across different positions along the leaf and transpiration rates. In particular, although changes in transpiration produce substantial differences in propagation velocity, the rise time and duration of local Ca²⁺ waves remain similar. This robustness suggests that the temporal evolution of local Ca²⁺ responses is not directly determined by the transport and concentration profile of elicitors. While previous studies have identified molecular components regulating the amplitude and duration of wound-induced signals(*4*, *7–10*), our findings demonstrate that local Ca²⁺ kinetics remain largely unchanged despite substantial differences in the hydraulic conditions governing wave propagation.

To integrate these findings, we introduce a coupled model that explicitly accounts for vascular architecture, the propagation of mechanical stresses and water flow driven by poroelastic transients and transpiration, elicitor advection, and the kinetics of downstream Ca²⁺ responses. Previous transport-based models have primarily addressed the delivery of elicitors to distant tissues(*11*, *12*), while models of cellular signaling have focused on the kinetics of local responses(*16*, *18*). By coupling these processes, our framework reproduces both the spatial propagation and temporal evolution of wound-induced Ca²⁺ waves, including the dependence of wave initiation on wound location, the relationship between transpiration and propagation velocity, and the relative invariance of local Ca²⁺ dynamics. To identify which mechanisms of the local Ca²⁺ kinetics are required to reproduce these observations, we compared models of increasing complexity (SI Section S3.B, Fig. S7). In the simplest model, Ca²⁺ directly follows the elicitor concentration, so the Ca²⁺ response changes with the duration of the elicitor plug, contrary to our experimental observations (Fig. 4). Adding Ca²⁺ influx and efflux, either proportional to elicitor concentration or with saturating channel activation, does not resolve this discrepancy, as Ca²⁺ keeps rising for as long as the elicitors are present, and the response lengthens with the plug. Introducing channel opening and closing kinetics allows Ca²⁺ responses to outlast the elicitor plug, but closed channels reopen while elicitors remain present, causing Ca²⁺ to reach a plateau rather than fall to baseline. Only when we introduce a blocked channel state, based on the Ca²⁺-dependent desensitization mechanism proposed by Yan et al. (*7*), can the influx end while elicitors are still present, allowing the model to reproduce transient Ca²⁺ responses that maintain their shape across different plug durations. The model further distinguishes the rapid propagation of pressure changes following wounding from the slower mass flow-based transport of elicitors through the vasculature. While our experimental observations support a dominant role for advective transport in systemic wave propagation under the conditions investigated here, these rapid hydraulic transients may provide an additional mechanical stimulus to distant tissues, a possibility that remains to be experimentally investigated. Together, these results provide a unified mechanistic framework in which whole-plant hydraulics determines whether and when systemic Ca²⁺ waves are initiated, while downstream cellular processes primarily govern their temporal dynamics.

The experimental and modeling approaches introduced here provide a framework for further investigation into the mechanisms underlying long-distance signaling in plants. In particular, future experiments could manipulate the hydraulic conditions at the wound site, for example by supplying external water or exogenous elicitors, to distinguish the contributions of wound-induced mass flow and elicitor availability to systemic signaling. Applying these approaches to genetic variants with altered ion-channel activity or Ca²⁺ regulation could help identify the cellular mechanisms governing local Ca²⁺ dynamics. Extending the framework to other plant species would allow us to investigate how differences in vascular architecture and water relations influence systemic wave propagation. Finally, while our experimental and modeling framework focuses on Ca²⁺ waves, these approaches could be extended to investigate other systemic responses, including electrical and reactive oxygen species (ROS) waves.

## MATERIALS AND METHODS

### Plant material

*Arabidopsis thaliana* Col-0 plants expressing the genetically encoded calcium indicator R-GECO1.2 under the control of the CaMV 35S promoter (35S::R-GECO1.2)(*13*)be were used in this study. Seeds were kindly provided by Christine Faulkner (Crop Genetics, John Innes Centre, Norwich Research Park, Norwich, UK). Plants were grown in a controlled-environment growth chamber at 20 °C and 50% relative humidity under a 16 h light/8 h dark photoperiod. Plants were watered as needed when the soil surface became dry. To minimize variation in initial plant water status, plants selected for experiments were thoroughly watered on the evening before measurement. Experiments were performed on three-week-old plants with approximately seven to eight true leaves. Leaves were numbered according to the convention described by Atanjaoui *et al.*(*26*).

### Manual leaf wounding

Manual wounding was performed using scissors to compare the calcium waves that follow a tip cut and a petiole cut. L1 was used as the wounded leaf in both treatments. For tip-cut experiments, a transverse cut was made across the distal portion of the leaf blade 2 mm from the tip. For petiole-cut experiments, the petiole was severed within 4 mm of the stem, removing the leaf blade while leaving a segment of petiole attached to the plant. Fluorescence imaging was initiated before wounding and continued afterward to record calcium responses in the wounded region and distal leaves. The length of the remaining petiole was measured using Fiji.

### Taping experiments

To investigate the role of transpiration in systemic Ca²⁺ wave propagation, we selectively blocked transpiration from distal leaves using a low-fluorescence, optically transparent sealing tape (Nunc Sealing, Thermo Scientific, Waltham, MA, USA). We have previously shown that this tape effectively suppresses transpiration in several plant species.(*22*, *23*)

We taped both the adaxial and abaxial surfaces of either L3 alone or both L3 and L6 (Fig. S14). The plants were then kept in the growth chamber for approximately 4 h before wounding.

### Reverse transcription quantitative PCR (RT-qPCR) experiments

#### Sample collection and RNA extraction

To investigate whether the arrival of wound-induced calcium waves in distal leaves is associated with changes in downstream gene expression, L1 was subjected to either a manual petiole cut or a tip cut to induce different systemic signaling responses. Samples were collected from the wounded L1 leaf and the intact L3 and L6 leaves at 30 or 60 min after wounding. For the 0-min control group, leaves at the corresponding positions (L1, L3, and L6) were excised and immediately frozen in liquid nitrogen. Each biological replicate consisted of one leaf from an individual plant, with three to four independent biological replicates per treatment.

Collected tissues were immediately frozen in liquid nitrogen and stored at −80 °C until RNA extraction. Total RNA was extracted using the RNeasy Plant Mini Kit (QIAGEN, Hilden, Germany; Cat. No. 74904) according to the manufacturer’s instructions. RNA concentration and purity were assessed using a DS-11 FX+ spectrophotometer (DeNovix, Wilmington, DE, USA). Complementary DNA (cDNA) was synthesized from 350 ng of total RNA per sample using the QuantiTect Reverse Transcription Kit (QIAGEN, Hilden, Germany; Cat. No. 205313) in a T100 Thermal Cycler (Bio-Rad Laboratories, Hercules, CA, USA), according to the manufacturer’s instructions.

#### Quantitative PCR and statistical analysis

qPCR was performed using a CFX96 Real-Time PCR Detection System with a C1000 Touch Thermal Cycler (Bio-Rad Laboratories, Hercules, CA, USA). Gene-specific primers were used to quantify the expression of *JAZ7*, *JAZ5*, and *RBOHD*, with *ACTIN2* as the reference gene. Primer sequences are provided in Table S7. Reactions were performed in a total volume of 10 µL using PowerUp SYBR Green Master Mix (Applied Biosystems, Thermo Fisher Scientific, Waltham, MA, USA). Each biological sample was analyzed in three technical replicates. The thermal cycling protocol consisted of an initial denaturation at 95 °C for 3 min, followed by 40 cycles of 95 °C for 5 s and 60 °C for 30 s, with fluorescence acquisition at the end of each cycle. Relative transcript abundance was calculated using the 2^−*ΔΔCq*^ method, with expression normalized to *ACTIN2* and expressed relative to the corresponding 0-min control for each leaf position. Statistical comparisons were performed on ΔCq values the from individual biological replicates.

### Assembly of the automated micro-wire cutter

Fig. S12 presents the automated cutting device. This device consisted of a 3D-printed frame fabricated using an X1-Carbon 3D printer (Bambu Lab, Shenzhen, China) and a miniature digital servo motor (FH-2502, Flash Hobby). A copper wire of 0.1 mm diameter (MiOYOOW, China) was passed through a small hole in the motor arm and looped once around the L1 petiole. Both ends of the wire were secured to the frame using binder clips. The servo motor was mounted on the frame and controlled by an Arduino UNO R4 WiFi development board (ABX00087, Arduino S.r.l., Monza, Italy) running a custom program developed in the Arduino IDE. The servo motor was activated by sending a command from the computer through a USB connection. Upon activation, the motor arm rotated by 90°, pulling the wire taut across the petiole and mechanically severing it. The wire position determined the length of petiole remaining attached to the plant. The device was positioned inside the gas-exchange chamber and was activated during fluorescence imaging and transpiration measurements. Representative images and assembly details are provided in Fig. S12 and Movie S5.

### Transpiration measurements using the LI-6800 system

Whole-plant gas-exchange measurements were performed using an LI-6800 Portable Photosynthesis System equipped with a 6800-17 Small Plant Chamber (LI-COR, Lincoln, NE, USA). Chamber vapor pressure deficit was maintained at 0.8 kPa, and CO₂ concentration was maintained at 420 µmol mol⁻¹. We fixed the VPD at 0.8 kPa because, in preliminary experiments, the fraction of plants with a calcium wave in L3 was lower at higher VPD (Table S8). Chamber illumination was provided by a combination of red (90%) and blue (10%) light (r90b10 setting), with light intensity adjusted to obtain different transpiration rates. The applied light intensities ranged from 0 to 350 µmol m⁻² s⁻¹. The pots were wrapped in Parafilm to limit evaporation from the soil.

Plants were allowed to equilibrate in the chamber for approximately 2 h before wounding. Gas-exchange measurements were initiated during the equilibration period and continued until the parameters reached a stable state, defined as fluctuations within 10% of the measured value over 15 min (the last 30 min before the cut are shown in Fig. S3d,f). After equilibration, the light module was removed, and the chamber was positioned under the fluorescence stereomicroscope. The L1 petiole was then severed using the automated micro-wire cutter while fluorescence images were continuously acquired. The time between removal of the light module and initiation of the cutting and imaging procedures was minimized to approximately 10 s to limit changes in transpiration caused by altered illumination. Gas-exchange measurements were recorded throughout the experiment to monitor transpiration before and after the cut. Between the steady transpiration rate before the cut and the first minute after it, *E* changed by less than 10% in 9 of the 11 plants (median, 2%) and increased by 16% and 20% in the other two (Table S9); it increased in 10 of the 11 plants. In the model, we take the transpiration flux as constant while the calcium wave propagates (SI Section S1.A, assumption 6).

The transpiration rates initially reported by the LI-6800 (*E_raw_*) were calculated assuming a leaf area of 10 cm². To determine the actual leaf area (*A_leaf_*), each *Arabidopsis thaliana* plant was photographed together with a quarter coin before the experiment (Fig. S3a). Using a custom MATLAB script, the outlines of the quarter coin and all leaves of the plant were manually traced to determine their respective areas in pixels. The total leaf area was then calculated by converting the pixel area of the leaves to the actual area using the known area of the quarter coin as a reference.

Whole-plant gas-exchange measurements were first performed with the plant in the chamber (Fig. S3b), and the corresponding uncorrected transpiration rates are shown in Fig. S3d. To account for soil evaporation (*E_soil_*), background measurements were subsequently obtained using the same pot after removing the plant (Fig. S3c). The soil evaporation background was also measured first assuming an area of 10 cm², with the corresponding measurements shown in Fig. S3e. Once the soil evaporation measurements had stabilized, data logging was stopped, and the final five recorded data points were subsequently averaged to determine the mean soil evaporation background.

Both the whole-plant and soil-background measurements were normalized to the actual leaf area of the corresponding plant. The soil-background contribution was then subtracted from the whole-plant measurement to obtain the corrected transpiration rate (Equation 1). The resulting corrected transpiration rates are presented in Fig. S3f.

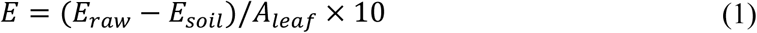

Here, *A_leaf_* is in cm^2^, and the factor of 10 is the leaf area, in cm^2^, assumed by the instrument. For each experiment, the transpiration rate was calculated as the mean of the corrected measurements recorded during the 1-min interval immediately before cutting. An enlarged view of the cutting period is shown in Fig. S3g, illustrating the relatively small variation in transpiration rate (0 to 20%; Table S9) during the measurement period, supporting the approximation of *E* as constant over the short propagation period of the calcium wave.

### Propidium iodide staining experiment and confocal imaging

To verify that petiole severing produced by the automated wire cutter was comparable to conventional manual cutting with scissors, wound morphology and tissue integrity were examined using propidium iodide (PI) staining and confocal microscopy. L1 leaves were collected immediately after a petiole cut with either scissors or the automated wire cutter. Samples were immediately immersed in FAA fixative consisting of 50% ethanol, 10% of 37% formaldehyde solution, 5% glacial acetic acid, and 35% water (v/v), and were subsequently transferred to tissue cassettes for processing.

Tissue processing was performed using a custom automated tissue processor(*27*). Fixed samples were sequentially dehydrated through 50%, 70%, 85%, 95%, and 100% ethanol, followed by a second incubation in 100% ethanol. Each dehydration step was performed for 5 min. Samples were subsequently rehydrated through a descending ethanol series of 95%, 85%, 70%, 50%, 30%, and 15% ethanol, with each step performed for 5 min, followed by two 5-min rinses with Milli-Q water.

Samples were stained with 20 µg mL⁻¹ PI (Acros Organics, CAS 25535-16-4) for 1 h and rinsed with phosphate-buffered saline (PBS). Following staining, samples were sequentially dehydrated through 15%, 30%, 50%, 70%, 85%, 95%, and 100% ethanol, followed by a second incubation in 100% ethanol, with each step performed for 5 min.

After dehydration, tissues were cleared in a 1:1 (v/v) mixture of ethanol and methyl salicylate for 1–2 h. Samples were then transferred to 100% methyl salicylate and stored at room temperature for up to 10 days or at 4 °C for longer-term storage.

PI-stained samples were mounted in methyl salicylate on microscope slides (Fisherbrand, Thermo Fisher Scientific, Waltham, MA, USA) and imaged using a Zeiss LSM 710 confocal laser scanning microscope. PI fluorescence was excited using a DPSS 561-10 laser, and emission was collected from 565 to 651 nm using an MBS 488/561 dichroic beam splitter. Images were acquired using a Plan-Apochromat 20×/0.8 objective (420650-9901), with the detector gain set to 600. The lateral pixel size was 0.83 × 0.83 µm in the x and y dimensions. Z-stacks were acquired with a z-step size of either 1 µm or 5 µm. Confocal image stacks were analyzed using Fiji.

Comparison of the resulting wound sites showed similar overall tissue disruption following manual scissor cutting and automated wire cutting. In both cases, the vascular bundle was severed at the wound site. Although wire cutting tended to cause additional partial cuts in the surrounding ground tissue and some narrowing of the wounded region, the resulting wound morphology remained characteristic of a cut rather than a crush injury. The additional tissue damage caused by wire cutting could potentially increase the volume of the wound liquid (SI Section S2.A) and the amount of elicitors released from damaged cells. However, because both methods involved a petiole cut close to the stem, the relatively short transport distance likely allowed wound-derived elicitors to reach the stem by mass flow in the xylem in both cases. Therefore, these differences in local wound morphology are not expected to substantially affect the initiation of calcium waves in distal leaves.

### Fluorescence microscopy and image analysis

Fluorescence imaging of R-GECO signals was performed using a Leica M205 FCA fluorescence stereomicroscope equipped with a Leica mercury light source and a Leica K5 digital camera (Leica Microsystems, Wetzlar, Germany). R-GECO1.2 fluorescence was detected using an RFP filter set.

For manual-wounding experiments performed outside the gas-exchange chamber, images were acquired with an exposure time of 500 ms and a frame interval of 1.5 s. For experiments performed inside the gas-exchange chamber using the automated wire cutter, the exposure time was 100 ms and the frame interval was 0.155 s. The total recording durations were around 5 min.

Fluorescence image sequences were analyzed using custom Python scripts. A region of interest (ROI) was manually selected for each leaf, and the mean fluorescence intensity within the ROI was calculated for every frame to generate a fluorescence intensity–time (*I* − *t*) curve. Baseline fluorescence *F*_0_ was calculated from the stable frames after the cut and before the arrival of the calcium wave, and the normalized fluorescence was calculated as

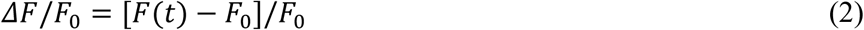

The presence of a calcium response in a leaf was determined by visual inspection of the recordings. The responses at the three positions along the midrib of L3 are shown for the 10 plants used for the waveform analysis in Fig. S16.

### Calculation of the calcium wave velocity

The calcium wave velocity was quantified using custom Python scripts. The midrib was traced manually by placing anchor points from base to tip on a reference frame in which the vein was highlighted by the calcium wave. The anchors were interpolated with a shape-preserving piecewise cubic (PCHIP) spline and smoothed with a Gaussian filter (σ = 15 pixels). The leaf base was marked manually and projected onto this path, and positions along the vein were measured as arc length from the leaf base. Five circular regions of interest (ROIs; radius 15 pixels, ≈51–54 µm) were placed on the vein at −0.75, −0.375, 0, +0.375 and +0.75 mm from the leaf base (Fig. S15a). The velocity at LB+3 (Fig. 4c) was measured in the same way with the five ROIs centered 3 mm from the leaf base (yellow ROIs in Fig. S15a). For each ROI and time point, fluorescence intensity was calculated as the mean of the pixels between the 30th and 95th percentiles of the intensity distribution within the ROI. This reduces the influence of dim pixels outside the vein, which carry no signal, and of very bright pixels that do not reflect the propagating calcium wave (e.g., pixels already bright at baseline or affected by touch or other artefacts).

An intensity–time (I–t) trace was obtained for each ROI, with time measured from the cut (Fig. S15b). Baseline fluorescence (*F₀*) and its standard deviation (SD) were calculated over a manually selected window of 10 consecutive frames (7 frames for one plant with an early arrival). The window preceded the arrival of the calcium wave and, where possible, followed the cut, because cutting often caused transient leaf displacement. The baseline SDs of the five ROIs were averaged to give a pooled SD, and each ROI’s detection threshold was its own F₀ plus five times the pooled SD. The arrival time was taken as the first threshold crossing after which fluorescence stayed at or above the threshold for at least 10 s (≈65 frames at 0.155 s per frame). This criterion excludes brief threshold crossings caused by noise. The arrival time was refined by linear interpolation between the frames immediately before and after the crossing.

The velocity was obtained from the relationship between arrival time and position along the vein. Arrival time was regressed on distance by ordinary least squares, and velocity was calculated as the inverse of the fitted slope. ROIs without a detected arrival were excluded from the fit. To reduce sensitivity to the exact ROI placement, the procedure was repeated with all five ROIs shifted along the vein by −0.1, 0 and +0.1 mm (Fig. S15c). The reported velocity for each plant is the mean ± SD of the three estimates. Table S10 compares the arrival time at the leaf base of L3, *t_ar_*, with the time needed to travel the visible path, *l_cut_* + *l_3,LB_* at the velocity measured at the leaf base, *v_LB_*. The difference, *t_stem_*, estimates the time that the calcium wave spends in the part of the path within the stem, which the images do not resolve (SI Section S1.A); it ranges from −1.0 to 8.2 s (mean, 3.6 s) across the 11 plants.

## Artificial intelligence disclosure

In this study, we used large language models (Claude, Anthropic; ChatGPT, OpenAI) to assist with coding and to improve the clarity and presentation of the text. The authors reviewed and edited all generated code and take full responsibility for the content of the article.

## Acknowledgments

We thank C. Faulkner (John Innes Centre) for providing seeds of the 35S::R-GECO1.2 *Arabidopsis thaliana* line. We thank Michelle Henney and Sam Yanders for their support with the RT-qPCR experiments and propidium iodide staining.

## Author contributions

Conceptualization: All authors.

Methodology: V.B., I.G., M.J., I.R., W.C., E.W., S.D.

Investigation: V.B., I.G., M.J., M.H.F., A.D.S.

Supervision: V.B., I.G., M.J., M.H.F., A.D.S.

Writing—original draft: V.B., I.G., M.J., A.D.S.

Writing—review & editing: V.B., I.G., M.J., M.H.F., A.D.S.

## Data, code, and materials availability

All data needed to evaluate the conclusions in this paper are present in the paper and/or the Supplementary Materials. The COMSOL files and Python scripts used in this study are available in the repository: https://github.com/IsraelGabay1/Coupled-hydromechanical-and-biochemical-processes-shape-long-distance-calcium-signaling-in-plants

