## Supplementary Information for "Coupled hydromechanical and biochemical processes shape long-distance calcium signaling in plants"


Vesna Bacheva *et al*.

*Corresponding author. Email: v.bacheva@rug.nl; ig333@cornell.edu; abe.stroock@cornell.edu


**This PDF file includes:**

Supplementary Text
Figs. S1 to S17
Tables S1 to S10
Legends for Movies S1 to S9
References

**Other Supplementary Materials for this manuscript include the following:**

Movies S1 to S9

### Table of contents



S1. Derivation of the coupled hydromechanical and biochemical model of the wounded plant ... 3
- A. Framework statement and assumptions ... 3
- B. Water transport in the vein network ... 6
- C. Transport of the elicitors ... 10
- D. Channel and calcium kinetics ... 11

S2. Model parameters ... 13
- A. Hydraulic and geometrical parameters ... 13
- B. Calcium, elicitors, and channels kinetics ... 16

S3. Fit of the calcium kinetics parameters to the measured calcium response ... 18
- A. Fitting procedure ... 18
- B. Model orders ... 20
- C. Fitted parameters and comparison with the measured response ... 22
- D. Parameters that the data constrain: sensitivity test ... 23

S4. Numerical solutions and other analyses and considerations ... 24
- A. Petiole cut near the stem (Fig. 5) ... 24
- B. Comparisons between wet and dry wounding conditions ... 24
- C. Effect of the osmotic potential of the elicitors ... 26
- D. Effect of xylem relaxation on displacement of elicitors from the wound site ... 27

S5. Supplementary figures ... 28

S6. Supplementary tables ... 44

Legends for Movies S1 to S9 ... 55

S7. References ... 56

### S1. Derivation of the coupled hydromechanical and biochemical model of the wounded plant

*Note: The full model, including the geometry, governing equations, and initial and boundary conditions, is implemented and solved in COMSOL Multiphysics, with the model files available on GitHub: https://github.com/IsraelGabay1/Coupled-hydromechanical-and-biochemical-processes-shape-long-distance-calcium-signaling-in-plants.*

The entire model (geometry, governing equations, and initial and boundary conditions) is implemented and solved in COMSOL Multiphysics (see section S4), and the COMSOL files are available in the repository given in the main text (Data, code, and materials availability). We consider a three-week-old *Arabidopsis thaliana* rosette in which one leaf is wounded by a cut (Fig. 1a). The cut opens the xylem vessels at the cut face to allow the liquid released by the ruptured cells to enter. Because the xylem is typically at reduced pressure relative to ambient, this liquid is drawn into the plant until the wound liquid is depleted and becomes pinned at the pit membranes of the open vessels. The liquid that comes from the wound carries the elicitors with it toward the stem node, $N$, (black dot at stem in Fig. S1a), i.e., the point where the petioles of the modeled leaves join the stem and through which they exchange water with the soil-root system. Past this point, the mass flow in the xylem of the distal leaves carries the elicitors, where they bind to calcium-permeable channels in the cells along the veins, causing the channels to open and promote an influx of calcium into the cytosol. The model couples the following processes (Fig. 1; Fig. S2): water transport in the xylem bundles and in the surrounding tissue, transport of the chemical elicitors in the xylem, channel states (i.e., available, open, and blocked), and cytosolic calcium dynamics in the living parenchymatous cells along the veins. To compare the model with experimental measurements, we assume that the fluorescence of the calcium reporter follows the cytosolic calcium concentration without delay, such that $\Delta F/F_0$ is proportional to the rise of this concentration above its resting value. Water transport follows the poroelastic framework of Bacheva *et al.*(*1*). Section S1.A states the assumptions and the model geometry. Sections S1.B to S1.D give the governing equations and the boundary and initial conditions for water transport, for the transport of the elicitors, and for the channel and calcium kinetics.

#### A. Framework statement and assumptions

The model is derived under the following assumptions:

- **Assumption 1:** Treat each leaf as a two-dimensional surface, as the leaf thickness is much smaller than its width and length (see Model geometry and Fig. S1). The leaf is composed of two coupled compartments: xylem bundles and tissue.
- **Assumption 2:** Neglect changes in the osmotic pressure of the tissue and treat the tissue as a ‘composite’ material in which the symplast and apoplast are in local equilibrium.

**Assumption 3:** Treat each xylem bundle as a one-dimensional line along the centerline of its vein, formed of parallel xylem vessels that are modeled as hollow tubes. The bundle is resolved along its length only. The geometrical, and hydraulic properties of the bundle enter the model as parameters (see Equations S4 to S10, Section S1.B).

- **Assumption 4:** Treat the xylem bundle and tissue domains as connected via a semi-permeable membrane, the xylem-tissue interface, that is permeable to water in both directions and perfectly impermeable to the elicitors, i.e., we neglect the loss of elicitors from the xylem to the surrounding tissue (Section S1.C).
- **Assumption 5:** The wounding event releases a finite volume of liquid, $V_{wound}$, at atmospheric pressure, that contains the elicitors. This wound liquid is drawn into the xylem bundles at the cut, and once it is depleted the liquid meniscus is pinned at the closest pit membrane.
- **Assumption 6:** Transpiration from all leaf surfaces remains constant and uniform throughout the wounding event. This assumption builds on the further assumption that the calcium wave is tracked over a period too short for significant changes in the stomatal conductance to occur (see Fig. S3).

Assumptions 1 to 4 correspond to assumptions 1 to 5 of Bacheva *et al.*,(*1*) where they are justified (their assumptions 2 and 4 are combined in assumption 2, and their assumption 3 is adapted to the one-dimensional vein network); assumption 5 replaces their assumption of an excess of liquid water with a negligible concentration of solutes at the wound site.

#### Model geometry

Fig. S1 illustrates the model geometry. We model an *Arabidopsis thaliana* plant that consists of three leaves, L1, L3 and L6, as shown in Fig. **S1a**. Each leaf is modeled as a two-dimensional domain that represents the non-vascular tissue, $\Omega$ (gray), in which the xylem bundles of the major veins (midrib, blue; secondary veins, yellow; tertiary veins, green) are represented as one-dimensional lines along the vein centerlines, $\Gamma$ (colored lines). Each petiole is represented by three parallel xylem bundles, one that continues into the midrib and two secondary veins branching near the leaf base (close-ups in Fig. S1a). The tissue is a single continuous domain that covers, and transpires over, the whole leaf area, and the vein network is embedded in it as a set of interior curves (blue, yellow and green lines). The vein curves meet at the stem node, $N$ (filled black circle) and at junctions (the points where veins branch) (Fig. S1a(i)); they terminate at free vein ends (open circles) or at the cut point (orange circle); see the legend in Fig. S1a. In the plant, the petioles of these leaves connect through the vasculature of the stem, which our 2D model does not resolve (dashed circle and question mark in the middle close-up of Fig. S1a). In the model, the three petioles meet at a single point, the stem node, such that the path within the stem has no length. See Table S10 and Materials and Methods (Calculation of the calcium wave velocity) for an estimate of the time that the calcium wave spends in the actual “hidden length” of the vascular path through the stem further (dashed purple curves in Fig. S1a(ii)). To account for the three-dimensional nature of the problem, the leaf thickness, $d_{th}$, the cross-section of the vessels of each bundle, $A_{xyl}$, and the perimeter of its interface with the tissue, $\wp_{bs}$, are parameters that enter the model through the governing equations (Section S1.B), and their values are taken from the measured anatomy of each vein order (Section S2).

To obtain the venation and margins of the three leaves, we imaged R-GECO1.2 plants wounded at the root tips to elicit a calcium response along the veins of the whole plant (Fig. **S1b**). To isolate the vein network from the fluorescence image, we created a maximum-intensity image of the recorded fluorescence data set and filtered it with a Sato filter (Fig. **S1c**; see Vein network below). The xylem bundles and the tissue are treated as linear poroelastic media. Each leaf transpires from both faces at a constant flux per unit area of each face, $E = 2 * E_{face}$ $[\text{mol m}^{-2}\text{ s}^{-1}]$. We represent the stem node as a water source that supplies the water lost through transpiration, with a conductance, $h_{stem}$ $[\text{mol m}^{-2}\text{ Pa}^{-1}\text{ s}^{-1}]$ (shown as a zigzag line for a resistance, $1/h_{stem}$) set by the path from the soil through the roots to the stem. The other leaves of the rosette are not represented, yet the soil-to-stem conductance is scaled to the modeled leaf area, so that the pre-cut xylem pressure at the node is that of the intact plant (Equation S14). The wound is a cut through L1 at a distance $l_{cut}$ [m] from the stem node, measured along the petiole and the midrib; the part of L1 beyond the cut is removed, so that changing $l_{cut}$ moves the cut along L1 (Fig. S1a). The wound liquid enters the plant through the cut ends of the xylem bundles (the cut point); we neglect its uptake through the cut face of the tissue, denoted $\partial\Omega_{cut}$. Table S1 lists the symbols used in the model.

#### Vein network

The image processing described in this section was performed in Python. We isolated L1, L3, and L6 from a RFP fluorescent timelapse (75 seconds long) of a three-week-old R-GECO1.2 plant that was wounded at its roots, causing a calcium wave throughout the plant (Fig. S1b). We generated a maximum-intensity projection from frames 35-145 (collected 0.5 s apart), (Fig. S1c, left), and then applied a Sato filter(*2*) to the maximum-intensity image (function sato of the scikit-image library(*3*) in Python, with sigma of 1, 1.5 and 2 px, i.e., 42, 63 and 84 µm) (Fig. S1c, right). This filter responds to narrow bright lines of about these widths and gives values close to zero for flat tissue and for a smooth background. Pre-filter, the veins were 3.5 times brighter than background tissue; post-filter, the veins were 113 times brighter than background tissue, enabling direct isolation of the leaf venation networks.

We generated an initial trace of the vein network directly from the filtered image. Using our custom tracing tool, we made corrections to the automated assignment based on Arabidopsis vein patterning reported in the literature(*4*, *5*). We removed false veins, redrew connections that were not captured during image processing, and drew marginal veins that were not captured due to curling around the leaf periphery. Where the filtered image was not clear, we used the frames of the calcium video to decide the path of the vein. We assigned the order of each vein (midrib, secondary or tertiary) by hand: the midrib is the vein that runs from the leaf base to the leaf tip, the secondary veins branch from the midrib and extend towards the leaf tip, typically reaching the margin, and the tertiary veins branch from the secondary veins or connect them(*6*). Finally, we converted the traced network from pixels to millimeters with the scale of the image (about 24 pixels per mm) to obtain the vein network of the model (Fig. S1a).

#### B. Water transport in the vein network

The movement of water in plant tissues depends on both gradients of mechanical pressure ($P$) and osmotic pressure ($\pi$), components of the water potential, $\psi$ [Pa]. Neglecting the gravitational contribution, the water potentials in the xylem bundle, $\psi_{xyl}$, and in the tissue, $\psi_t$, are(*1*):

$$\psi_{xyl}(s,t) = P_{xyl}(s,t) - \pi_{xyl}(s,t), \quad \pi_{xyl}(s,t) = RT\, C_e(s,t), \tag{S1}$$

$$\psi_t(x,y,t) = P_t(x,y,t) - \pi_t, \tag{S2}$$

where $s$ [m] is the arc length along a xylem bundle, $x$ and $y$ are the in-plane coordinates of the tissue sheet, $P_{xyl}$ and $P_t$ [Pa] are the xylem pressure and the turgor pressure in the tissue, respectively, both gauge pressures (i.e., relative to atmospheric pressure), and $\pi_{xyl}$ and $\pi_t$ [Pa] are the osmotic pressures, given by the van't Hoff relation with $R$ [$\text{J mol}^{-1}\ \text{K}^{-1}$] the gas constant and $T$ [K] the temperature. Prior to the wounding event, the xylem water carries a negligible concentration of solutes, such that $\pi_{xyl} = 0$ and $\psi_{xyl} = P_{xyl}$. After wounding, the osmotic pressure of the xylem is set by the elicitors released at the wound site, at the concentration $C_e$ [$\text{mol m}^{-3}$], as defined in Equation S1. In the tissue, the osmotic pressure has a uniform and constant value ($\pi_t$; assumption 2), such that changes in the tissue water potential are reflected as changes in turgor pressure, $\nabla\psi_t = \nabla P_t$ and $\partial\psi_t/\,\partial t = \partial P_t/\,\partial t$. The wound liquid at the cut surface is at atmospheric pressure (assumption 5), such that its water potential is set by its elicitor concentration, $C_{wound}$ [$\text{mol m}^{-3}$]:

$$P_{wound} = 0, \quad \psi_{wound} = -RT\, C_{wound}. \tag{S3}$$

All potentials are taken relative to the soil of a well-watered plant, $\psi_{soil} = 0$, and $RT = 2.479$ kPa per $\text{mol m}^{-3}$ at 25 °C. As all pressures are gauge pressures, the wound liquid is at $P_{wound} = 0$.

**From 2D to 1D representation of the xylem bundles (the vein network).** In the one-dimensional representation of the vein network, the paths that are followed by bundles are represented as lines in the plane of the leaves (assumption 3 – Fig. S1a); the hydraulic properties of the bundles are encoded in parameters of the size and number of vessels within a bundle. We obtain the governing equations for slow on the network in three steps: the flow along a bundle (i), the water balance of a short length of bundle (ii), and the exchange of water between the bundle and the tissue (iii).

(i) *Flow along a bundle.* In a vessel of radius $l_{ves}$, Poiseuille flow gives the water flux $J_{xyl} = -\frac{\mathcal{k}_{ves}\,\partial P_{xyl}}{\partial s}$ $[\text{mol m}^{-2}\text{ s}^{-1}]$, where $\mathcal{k}_{ves} = l_{ves}^2/(8\bar{\nu}\eta)$ $[\text{mol m}^{-1}\text{ Pa}^{-1}\text{ s}^{-1}]$ is the hydraulic conductivity of the vessel and $\eta$ [Pa s] is the viscosity of water. Integrating the flux over the vessels of the bundle, of cross-sections $A_{ves,i}$ $[\text{m}^2]$, gives the volume flow along the bundle, $Q$ $[\text{m}^3\text{ s}^{-1}]$:

$$Q = \bar{\nu} \sum_i \int_{A_{ves,i}} J \, dA = -\bar{\nu}\, \mathcal{K}_{xyl} \frac{\partial P_{xyl}}{\partial s}, \tag{S4}$$

where

$$\mathcal{K}_{xyl} = f \sum_i \mathcal{k}_{ves,i} \, A_{ves,i} = f \sum_i \frac{\pi \, l_{ves,i}^4}{8\eta\bar{\nu}}, \tag{S5}$$

is the axial hydraulic conductivity of the bundle, and the dimensionless factor $f$ accounts for the effect of the end walls (border pit membranes) between vessels on this conductivity. As the bundles of different vein orders have different numbers of vessels, and thus a different total cross-sectional area of the vessels in a bundle, $A_{xyl} = \sum_i A_{ves,i}$ $[\text{m}^2]$, we take $A_{xyl}$ and $\mathcal{K}_{xyl}$ of each vein order from published anatomical and hydraulic data(*7–9*) (Section S2.A).

(ii) *Water balance of the bundle.* The local conservation of water in the vessels (Bacheva *et al.*(*1*)),

$$\xi_{xyl} \, \partial P_{xyl} / \, \partial t = -\nabla \cdot \boldsymbol{J}_{xyl} \tag{S6}$$

is integrated over the cross-section of the bundle, which is bounded by its interface with the bundle sheath tissue, of perimeter $\wp_{bs}$ [m]. The result is a balance on the line, in which the water is stored in the vessels, flows along them, and leaves the bundle through the xylem-tissue interface. Assuming a perfectly reflective membrane separating xylem from tissue, the water flux from a xylem bundle into the tissue, $J_{x\text{-}t}$ $[\text{mol m}^{-2}\text{ s}^{-1}]$, is

$$J_{x\text{-}t}(s,t) = \frac{L_{x\text{-}t}}{\bar{\nu}} \left( \psi_{xyl}(s,t) - \psi_t(s,t) \right), \tag{S7}$$

where $L_{x\text{-}t}$ $[\text{m Pa}^{-1}\text{ s}^{-1}]$ is the xylem-tissue permeability, and $\psi_{xyl}(s,t)$ and $\psi_t(s,t)$ are the water potentials in the xylem and in the adjacent tissue, and $\bar{\nu}$ is the molar volume of liquid water. Thus, we can rewrite the balance, Equation S6, per unit length of the bundle as:

$$A_{xyl} \, \xi_{xyl} \frac{\partial P_{xyl}}{\partial t} = \frac{\partial}{\partial s} \left( \mathcal{K}_{xyl} \frac{\partial P_{xyl}}{\partial s} \right) - \wp_{bs} \, J_{x\text{-}t}, \tag{S8}$$

where $\xi_{xyl}$ $[\text{mol m}^{-3}\text{ Pa}^{-1}]$ is the hydraulic capacity of the vessels.

(iii) *Xylem-tissue transport.* In the tissue, the water flux is $\boldsymbol{J}_t = -\mathcal{k}_t \nabla \psi_t$ $[\text{mol m}^{-2}\text{ s}^{-1}]$, where $\mathcal{k}_t$ $[\text{mol m}^{-1}\text{ Pa}^{-1}\text{ s}^{-1}]$ is the hydraulic conductivity of the tissue, which lumps the symplastic and cross-membrane pathways (assumption 2) (see SI of Bacheva *et al.*(*1*) for details). The water that the bundle releases per unit length, $\wp_{bs}J_{x\text{-}t}$, enters the tissue on the two sides of its path, $\Gamma$ over the full thickness of the tissue sheet, $d_{th}$. Thus, the boundary condition for the tissue on $\Gamma$ becomes

$$d_{th}(\boldsymbol{J}_t^{+} \cdot \boldsymbol{n}^{+} + \boldsymbol{J}_t^{-} \cdot \boldsymbol{n}^{-}) = \wp_{bs} J_{x\text{-}t} \quad \text{on } \Gamma, \tag{S9}$$

where $\boldsymbol{J}_t^{+}$ and $\boldsymbol{J}_t^{-}$ are the water fluxes in the tissue on the two sides of $\Gamma$, and $\boldsymbol{n}^{+}$ and $\boldsymbol{n}^{-}$ are the unit normals pointing from $\Gamma$ into the tissue on these sides of the vein. The left-hand side is the water that enters the tissue on the two sides of the vein curve, and the right-hand side is the water that leaves the bundle through its interface. The bundles act on the tissue only through this boundary condition, Equation S9.

**Governing equations.** Dividing the balance of step (ii), Equation S8, by $A_{xyl}$ gives the xylem equation per unit volume of the bundles. The tissue equation (simply taken from Bacheva et al.) represent the conservation of water in the tissue sheet: the water stored per unit volume of tissue, $\xi_t\, \partial\psi_t / \partial t$, with $\xi_t$ [$mol\ m^{-3}\ Pa^{-1}$] the hydraulic capacity of the tissue, changes by the net flow of water within the sheet, at the flux $\boldsymbol{J}_t = -\mathcal{k}_t \nabla\psi_t$ (step iii), and by transpiration. As the sheet of thickness $d_{th}$ loses water at the flux $E$ per unit leaf area, the loss per unit volume is $E/d_{th}$. The poroelastic governing equations are

$$\text{Xylem: } \xi_{xyl}\, \frac{\partial P_{xyl}(s,t)}{\partial t} = \frac{1}{A_{xyl}} \frac{\partial}{\partial s}\left(\mathcal{K}_{xyl}\, \frac{\partial P_{xyl}(s,t)}{\partial s}\right) - \frac{\wp_{bs} J_{x\text{-}t}(s,t)}{A_{xyl}}, \tag{S10}$$

$$\text{Tissue: } \xi_t\, \frac{\partial \psi_t(x,y,t)}{\partial t} = \nabla \cdot \left(\mathcal{k}_t\, \nabla\psi_t(x,y,t)\right) - \frac{E}{d_{th}}, \tag{S11}$$

where $E$ [$mol\ m^{-2}\ s^{-1}$] is the transpiration flux per leaf area, from both faces of the leaf (assumption 6). Equation S11 holds on the whole tissue sheet, $\Omega$, in which the vein curves, $\Gamma$, are interior boundaries across which $\psi_t$ is continuous. We keep Equations S10 and S11 in conductivity and capacity form, rather than in terms of the poroelastic diffusivities, $\kappa = \mathcal{k}/\xi$, because $\mathcal{K}_{xyl}$, $A_{xyl}$ and $\wp_{bs}$ change between vein orders.

**Boundary conditions.** On the vein curves, the balance of step (iii) (Eq. S9), divided by $d_{th}$, couples the tissue to the bundles:

$$\boldsymbol{J}_t^{+} \cdot \boldsymbol{n}^{+} + \boldsymbol{J}_t^{-} \cdot \boldsymbol{n}^{-} = \frac{\wp_{bs} J_{x\text{-}t}(s,t)}{d_{th}} \quad \text{on } \Gamma, \tag{S12}$$

At a vein junction (where veins branch), $P_{xyl}$ is continuous and the flows that leave the junction along its bundles sum to zero, and no water leaves through the free vein ends or through the leaf margins. This is written as the following boundary conditions,

$$
\begin{array}{cc}
\text{junctions:} & P_{xyl} \text{ continuous}, \quad \displaystyle\sum_{i} Q_i = 0, \\
\text{free vein ends:} & Q = 0, \\
\text{leaf margins:} & \boldsymbol{J}_t \cdot \boldsymbol{n} = 0,
\end{array}
\tag{S13}
$$

where the sum runs over the bundles that meet at the junction, $Q_i$ is the volume flow in bundle $i$ evaluated with Eq. S4, taken as positive when the water flows away from the junction and negative when the water flows to the junction, and $\boldsymbol{n}$ is the unit normal to the leaf margin, pointing out of the tissue. The water from the soil carries no elicitors and enters the network at the stem node, $N$, where the flows that leave the node along its bundles sum to the supply of the roots and the stem:

$$
\sum\nolimits_{i} \left( \mathcal{K}_{xyl} \, \partial P_{xyl} / \, \partial s \right)_i = -h_{stem} A_{plant} \left( \psi_{soil} - P_{xyl}(N, t) \right), \tag{S14}
$$

where $h_{stem}$ [$\text{mol m}^{-2}\ \text{Pa}^{-1}\ \text{s}^{-1}$] is a lumped parameter that represents the soil-to-stem conductance of the whole plant per unit leaf area and $A_{plant}$ [$\text{m}^2$] is the leaf area of the modeled plant, such that $h_{stem} A_{plant}$ is the total conductance of the roots and the stem together.

At the wound, the plant draws the wound liquid in through the open vessels at the cut point while liquid remains at the wound site (wet state); once it is depleted (dry state), the menisci are pinned at the closest pit membranes to the cut (assumption 5), and the cut passes no more water:

$$
\begin{array}{cc}
\text{wet:} & P_{xyl} = 0 \text{ at the cut point}, \quad \boldsymbol{J}_t \cdot \boldsymbol{n} = 0 \text{ on } \partial\Omega_{cut}, \\
\text{dry:} & Q = 0 \text{ at the cut point}, \quad \boldsymbol{J}_t \cdot \boldsymbol{n} = 0 \text{ on } \partial\Omega_{cut}.
\end{array}
\tag{S15}
$$

The wound site stays wet until the plant has drawn in the volume of the wound liquid, $V_{wound}$ [$\text{m}^3$]. We follow the fraction, $\hat{V}$, of $V_{wound}$ that the plant has drawn in, through the open vessels at the volume flow $Q_{cut}$ [$\text{m}^3\ \text{s}^{-1}$], summed over the three bundles of the petiole that the cut crosses (i.e., the sum of $Q$ at the cut point), and when the liquid is depleted the boundary condition become no flux:

$$
\frac{d\hat{V}}{dt} = \begin{cases} \dfrac{Q_{cut}}{V_{wound}} & , \ \hat{V} < 1 \\ 0 & , \ \hat{V} \geq 1 \end{cases} \tag{S16}
$$

The wound site becomes dry at the time $\tau_{wet}$ [s] at which $\hat{V} = 1$, so that $V_{wound}$ is an input of the model and $\tau_{wet}$ an output. On the cut face of the tissue, $\partial\Omega_{cut}$, we impose no flux in both states: the wound liquid enters the plant through the open vessels only (Section S1.A). Bacheva *et al.*(*1*) instead set the tissue at the wound face to the water potential of the wound liquid while the wound is wet (their Equation S10). The choice between the two conditions has a negligible effect, as the conductance of the open vessels is far larger than that of the tissue.

**Initial conditions.** Before the cut, the plant transpires at steady state, with the cut sealed and no elicitors in the xylem. The cut occurs at $t = 0$, at which point the wound site becomes wet. The initial pressure and potential are therefore the steady state solution of the water equations:

$$P_{xyl}(s,0) = P_{xyl}^{s.s}(s), \quad \psi_t(x,y,0) = \psi_t^{s.s}(x,y), \quad \hat{V}(0) = 0, \tag{S17}$$

where $P_{xyl}^{s.s}$ and $\psi_t^{s.s}$ solve Equations S10 and S11 with the time derivatives set to zero, under the conditions of Equations S12 to S14, the dry-state condition of Equation S15 at the cut, and $C_e = 0$ ($\pi_{xyl} = 0$). In this state the stem node supplies all the transpiration, $Q_N = 2\bar{\nu}E_{face}A_{plant}$, and sits at $P_{xyl} = -E/h_{stem}$. Because $h_{stem}$ is a conductance per unit leaf area, this pre-cut pressure is that of the intact plant and does not depend on the number of leaves represented in the model.

#### C. Transport of the elicitors

**Governing equations.** The elicitors move by advection and diffusion in the mass flow ($Q$ [$m^3$ $s^{-1}$]) generated by the cut and by the transpiration of the plant. Their conservation in a tube of varying cross-sectional area can be written as

$$\frac{\partial C_e(s,t)}{\partial t} + \frac{1}{A_{xyl}} \frac{\partial}{\partial s} \left( Q(s,t)\, C_e(s,t) - A_{xyl} D_{eff}\, \frac{\partial C_e(s,t)}{\partial s} \right) = 0, \tag{S18}$$

where $QC_e - A_{xyl}D_{eff}\,\partial C_e/\,\partial s$ [$\text{mol s}^{-1}$] is the convection-diffusion of elicitors along the xylem bundle, and $D_{eff}$ [$\text{m}^2\ \text{s}^{-1}$] is the effective diffusivity of the elicitors; $D_{eff}$ accounts for both diffusion and dispersion. Unlike Equation S10, Equation S18 has no exchange term, because the elicitors do not cross the interface with the tissue (assumption 4). Within a xylem bundle, Equation S18 is the one-dimensional advection-diffusion equation of the elicitors carried at the mean velocity in the vessels, $v_{ves} = Q/A_{xyl}$ [$\text{m s}^{-1}$].

For the Poiseuille flow in a vessel of radius $l_{ves}$ [m], the dispersion of the elicitors is described by the Taylor-Aris effective diffusivity(*10*, *11*):

$$D_{eff} = D + \frac{v_{ves}^2\, l_{ves}^2}{48\, D} = D \left( 1 + \frac{Pe^2}{48} \right), \quad Pe = \frac{v_{ves}\, l_{ves}}{D}, \tag{S19}$$

where $D$ [$\text{m}^2\ \text{s}^{-1}$] is the molecular diffusion coefficient of the elicitors and $Pe$ the radial Péclet number.

**Boundary and initial conditions.** At the cut point, the wound liquid brings in the elicitors at the concentration $C_{wound}$ while the wound site is wet ($\hat{V} < 1$); once it is dried ($\hat{V} \geq 1$), the pinned menisci (Equation S15) let no elicitors through:

$$\begin{cases} Q\, C_e - A_{xyl} D_{eff}\, \dfrac{\partial C_e}{\partial s} = Q_{cut}\, C_{wound} & , \quad \hat{V} < 1 \\ \dfrac{\partial C_e}{\partial s} = 0, & , \quad \hat{V} \geq 1 \end{cases} \tag{S20}$$

where the left-hand side, with $\boldsymbol{s}$ pointing into the plant, is the flow of elicitors into the network, and $Q_{cut}$ is the inflow of wound liquid through the open vessels (Equation S16). This condition admits the elicitors at the rate at which the wound liquid enters, so that the cut delivers at most $C_{wound}V_{wound}$

(moles) of elicitors. In the model, after the wound site is dry, the elicitors that remain in the petiole of L1 cannot leave through the cut (Equation S20) or through the interface with the tissue (assumption 4). At the junctions, which include the stem node, the elicitor concentration is continuous (the liquid mixes fully) and the flows of elicitors balance, and no elicitors leave through the free vein ends:

$$
\begin{aligned}
\text{junctions:} \qquad & \sum_i \left( Q\, C_e - A_{xyl} D_{eff} \frac{\partial C_e}{\partial s} \right)_i = 0, \\
\text{free vein ends:} \qquad & \frac{\partial C_e}{\partial s} = 0,
\end{aligned}
\tag{S21}
$$

where the sum runs over the bundles that meet at the junction, and the flow of elicitors in each bundle is taken as positive when it leaves the junction and negative when it enters the junction. Initially there are no elicitors in the xylem,

$$
C_e(s, 0) = 0. \tag{S22}
$$

#### D. Channel and calcium kinetics

**Governing equations.** The elicitors open calcium-permeable glutamate receptor-like (GLR) channels in the plasma membranes of the cells along the veins,(*12–14*) and the resulting rise of cytosolic calcium promotes $Ca^{2+}$/calmodulin binding to the channels, which desensitizes them and terminates the influx.(*15*) We therefore represent each channel as available ($A$), open ($O$) or blocked ($B$), and write $A$, $O$ and $B$ for the fractions of the channels in each state at a point of the network, such that $A + O + B = 1$ (Fig. S2). Elicitor binding opens available channels ($A \rightarrow O$), open channels close when the elicitors unbind ($O \rightarrow A$), calcium-driven calmodulin binding blocks open channels ($O \rightarrow B$), and blocked channels recover when calmodulin unbinds ($B \rightarrow A$). With the kinetic formalism for ligand-gated channels,(*16*)

$$
\frac{dO}{dt} = k_{open}(C_e) A - [k_c + k_{block}(C_{Ca})] O, \tag{S23}
$$

$$
\frac{dB}{dt} = k_{block}(C_{Ca})\, O - k_{rec}\, B, \tag{S24}
$$

where $k_c$ $[\text{s}^{-1}]$ is the closing rate constant and $k_{rec}$ $[\text{s}^{-1}]$ the recovery rate constant from the blocked state. We can write the available fraction of the channels as $A = 1 - O - B$, and thus solve only for the open and blocked states. The opening rate process, $k_{open}(C_e)$, and blocking rate process, $k_{block}(C_{Ca})$, are modeled as Hill functions of the elicitor and calcium concentrations. The block is due to the binding of the calcium-calmodulin complex to the channel(*15*). Bose *et al.*(*17*) report that cytosolic calmodulin is in excess compared to calcium, even at its peak levels under stress; we therefore assume that its free concentration is not affected by the binding to calcium and the process is zeroth order in this concentration (see Section S2.B). Thus, we write the blocking rate as a function of the cytosolic calcium alone. The opening and blocking rates are written as

$$k_{open}(C_e) = k_o \frac{C_e^{n_e}}{K_e^{n_e} + C_e^{n_e}}, \quad k_{block}(C_{Ca}) = k_b \frac{C_{Ca}^{n_c}}{K_{Ca}^{n_c} + C_{Ca}^{n_c}}, \tag{S25}$$

where $k_o$ and $k_b$ $[\text{s}^{-1}]$ are the maximal opening and blocking rates, $K_e$ $[\text{mol m}^{-3}]$ and $K_{Ca}$ $[\text{μM}]$ are the opening and blocking thresholds, and $n_e$ and $n_c$ are the Hill exponents of the opening and of the blocking processes, respectively. The cytosolic calcium concentration, $C_{Ca}$ $[\text{μM}]$, rises by influx through the open channels and returns to rest by efflux

$$\frac{dC_{Ca}}{dt} = J_{max}\, O - k_{off}\left(C_{Ca} - C_{Ca,0}\right), \tag{S26}$$

where $J_{max}$ $[\text{μM s}^{-1}]$ is the influx when all channels are open, $C_{Ca,0}$ $[\text{μM}]$ is the resting concentration and $k_{off}$ $[\text{s}^{-1}]$ is the efflux rate; this latter process lumps export to the apoplast, uptake into internal stores and binding to cytosolic buffers(*17*, *18*). In Equations S26, we assume the influx (the rate of change of the cytosolic concentration when all channels are open), $J_{max}$ to be constant. Since the apoplastic calcium concentration (1–10 mM) is several orders of magnitude higher than the cytosolic calcium concentration, even at its peak values under stress (around 1 μM) (*17*), changes in cytosolic calcium concentration have a negligible effect on the concentration difference across the channel. Equations S23 to S26 hold at every point of the vein network, driven by the local elicitor concentration governed by Equation S18: the channels and the cytosolic calcium on the vein network represent the cells along the veins (e.g., xylem parenchyma cells), with no exchange of calcium between neighboring points.

**Initial conditions.** Before the elicitors arrive, all channels are available and the cytosolic calcium is at rest:

$$O(s,0) = B(s,0) = 0, \quad C_{Ca}(s,0) = C_{Ca,0}. \tag{S27}$$

A detailed explanation of the parameter set presented in this section is provided in Section S2.B.

### S2. Model parameters

In this section we introduce all the parameters that we used, including a summary of the derived values. Table S2 lists the values of the model parameters.

#### A. Hydraulic and geometrical parameters

**Hydraulic conductivity, $\boldsymbol{\mathcal{K}_{xyl}}$, and cross-sectional area of the xylem bundle, $\boldsymbol{A_{xyl}}$, of each vein order.** For the hydraulic conductivity, $K_{xyl}$, we take the Hagen–Poiseuille conductivities of the xylem bundles of each vein order from Scoffoni *et al.*(*8*): $6.78 \cdot 10^{-5}$, $1.56 \cdot 10^{-5}$ and $3.56 \cdot 10^{-6}$ [mmol m $s^{-1}$ $MPa^{-1}$] for vein orders 1 to 3. We multiply these values by $f = 0.59$, the ratio of the measured to the Hagen–Poiseuille conductivity of *Arabidopsis* stem xylem(*9*), to account for the resistance of the bordered pits through which water passes from one vessel to the next.

To estimate the number of vessels in a bundle, $n_{ves,i}$, and to their total cross-sectional area, $A_{xyl,i}$ as function of the vein order, i, we use the anatomical measurement of Caringella et al.(*7*). We assign their measurements of the midrib and minor veins to the first ($i = 1$) and fourth ($i = 4$) vein orders, respectively. They report that the midrib has in average $n_{ves,1}=18$ vessels of 32.4 $\mu m^2$, therefore $\mathrm{A}_{\mathrm{xyl},1} = 18\mathrm{x}32.4 \approx 580$ $\mu m^2$, and that the minor veins have in average $n_{ves,4} = 6.5$ vessels of 6.44 $\mu m^2$, so $A_{xyl,4} = 6.5x6.44 \approx 42$ $\mu m^2$.

To estimate the corresponding values for the secondary ($i = 2$) and tertiary ($i = 3$) veins, we follow the approach of Scoffoni *et al.*(*8*), who estimated the hydraulic conductivity of these vein orders by interpolating between the measured values for the midrib and minor veins. We apply the same interpolation to the number of vessels in a bundle, $n_{ves,i}$, and to their total cross-sectional area, $A_{xyl,i}$, assuming that both decrease similar to the hydraulic conductivity, with the vein order, $i$:

$$X_i = X_1 \left(\frac{X_4}{X_1}\right)^{i-1/3}, \quad i = 1 \text{ (midrib)}, 2 \text{ (secondary)}, 3 \text{ (tertiary)}, \tag{S28}$$

where $X$ stands for $n_{ves}$ or $A_{xyl}$, and $X_1$ and $X_4$ are the values measured in the midrib and in the minor veins. This relationship (Equation S28) gives $n_{ves} \approx 13$ and 9 and $A_{xyl} \approx 240$ and 100 $\mu m^2$ for the secondary and tertiary veins. These values are consistent with Equation S5, which gives $K_{xyl} \propto A_{xyl}^2/n_{ves}$ for a bundle of $n_{ves}$ vessels of similar size: from one vein order to the next, $A_{xyl}^2/n_{ves}$ decreases by a factor of 0.24.

**Exchange between the xylem bundle and the tissue.** Water leaves the vessels of a vein into the surrounding tissue across the bundle sheath, the layer of cells that encloses the vascular bundle. The perimeter, $\wp_{bs}$ [µm] is the perimeter of this interface. It has been measured only for the minor veins of Col-0, 202 µm (Scoffoni *et al.*(*8*)), whose bundles have a total cross-sectional area of the vessels of 42

$\mu m^2$ (Caringella *et al.(7)*). We assume that the bundles of all vein orders have the same shape and the same fraction of xylem, so that the perimeter scales with the square root of the total cross-sectional area of the vessels, $\wp_{bs,i} = \wp_{bs,4}\left(A_{xyl,i}/A_{xyl,4}\right)^{1/2}$, with $i = 4$ the minor veins. This gives $\wp_{bs} = 750$, 480 and 310 µm for the midrib, secondary and tertiary veins. For the permeability of this interface, we take $L_{x-t} = 10^{-12}$ m $Pa^{-1}$ $s^{-1}$ (Bacheva *et al.(1)*). These two parameters enter the model only through their product, the exchange conductance per unit length of vein, $L_{x-t}\wp_{bs}/\overline{\nu} = 4.2$, 2.7 and $1.7 \cdot 10^{-11}$ mol $m^{-1}$ $s^{-1}$ $Pa^{-1}$ for the three vein orders. These values are of the same order as the leaf-level value of Buckley *et al.(19)* when evaluated for the total vein length of Col-0, $2.8 \cdot 10^{-11}$ mol $m^{-1}$ $s^{-1}$ $Pa^{-1}$.

**Soil-to-stem conductance, $h_{stem}$.** $h_{stem}$ (mol $m^{-2}$ $Pa^{-1}$ $s^{-1}$) lumps the conductance of the root system and of the stem node per unit leaf area of the modeled plant (Equation S14). The pre-cut xylem pressure at the node $N$, $P_{xyl}(N) = -2E_{face}/h_{stem}$ (see text after Equation S17), is therefore that of the whole plant: the supply scales with the leaf area it serves, and the leaves that are not represented in the model (Section S1.A) change neither the demand nor the supply per unit leaf area. Scoffoni *et al.(8)* obtained the root hydraulic conductance per leaf area of well-watered Col-0 rosettes from their whole-plant and leaf hydraulic conductance, $1/K_{root} = 1/K_{plant} - 1/K_{leaf}$, assuming no stem resistance. This gives $K_{root} = 198 \text{ mmol m}^{-2}\text{ s}^{-1}\text{ MPa}^{-1}$. We likewise take the stem resistance as negligible and set $h_{stem}$ = $2.0 \cdot 10^{-7}$ mol $m^{-2}$ $Pa^{-1}$ $s^{-1}$.

**Volume of the wound liquid at the cut site**, $V_{wound}$.

The cut ruptures the cells at the cut face, and their liquid content is the wound liquid (assumption 5; Fig. **S4**). We estimate its volume as

$$V_{wound} = \varphi_{liq}\, A_{pet}\, d_{rup}, \tag{S29}$$

where $A_{pet}$ [$m^2$] is the cross-sectional area of the petiole at the cut, $d_{rup}$ [m] is the depth of the ruptured tissue on the plant side of the cut, and $\varphi_{liq}$ [-] is the liquid fraction of the tissue. We estimate the three quantities in turn. We use the case of wire cuts (see Fig. S5 and materials and methods) in the following reasoning.

*Cross-sectional area.* In the confocal images of the cut petioles (Fig. **S5**), the petiole of L1 is about 550 µm wide. We did not measure its thickness, so we take it equal to the leaf thickness, $d_{th} = 200$ µm (Table **S2**). For an elliptic section, $A_{pet} = (\pi/4) \times 550\ \mu m \times 200\ \mu m = 8.6 \cdot 10^4\ \mu m^2$.

*Liquid fraction.* The liquid fraction is $\varphi_{liq} = (1 - \varphi_{air})(1 - \varphi_{wall})$, where $\varphi_{air}$ is the air-space fraction of the tissue volume and $\varphi_{wall}$ is the cell-wall fraction of the cellular volume. Air spaces occupy 23% of the mesophyll of Col-0 leaf 8,*(20)* and cell walls occupy 2.7% of the cellular volume of

Col-0 leaf 6,(*21*) which gives $\varphi_{liq} = 0.75$. These values are for the leaf blade; we did not find values for the petiole.

*Depth of the ruptured tissue.* We estimate the depth of the wound, $d_{rup}$, to an order of magnitude from two lengths: the diameter of the wire, $d_{wire} = 100$ µm (Materials and Methods), and the length of the cells along the petiole, $l_{cell} = 50$ to $100$ µm (Fig. **S5**; well withing the reported lengths of 20 to 400 µm for the cells of Arabidopsis petioles, depending on the cell type and the growth conditions(*22*, *23*)). The wire crushes the tissue over its diameter, and it loops over the petiole. The cut plane is at the center of the wire, so the crushed tissue reaches $d_{wire}/2$ into the part of the petiole that stays on the plant. The cells at the edge of the crushed tissue are opened, and an opened cell loses its content over its whole length. The part of such a cell that lies beyond the crushed tissue is between zero and $l_{cell}$, so we consider the dimension of half a cell to one cell. This gives $d_{rup} \approx d_{wire}/2 + (0.5 \text{ to } 1)l_{cell} \approx 75 \text{ to } 150$ µm. The cuts with scissors show a similar overall disruption of the tissue (Materials and Methods and Fig. S5), and we use the same estimate for them.

With these values, the volume of the wound liquid for a petiole cut of leaf 1 is:

$$V_{wound} = 0.75 \times 8.6 \cdot 10^4 \ \mu\text{m}^2 \times (75 \text{ to } 150 \ \mu\text{m}) \approx 5 \text{ to } 10 \text{ nL}. \tag{S30}$$

From a given $V_{wound}$ and the total cross-sectional area of the vessels at the petiole, we estimate the threshold distance, $l_{th}$, over which the wound liquid can push the elicitors toward the other leaves (Fig. S4):

$$l_{th} = \frac{V_{wound}}{A_{xyl,midrib} + 2A_{xyl,2°}}, \tag{S31}$$

where $A_{xyl,midrib}$ and $A_{xyl,2°}$ are the total cross-sectional areas of the xylem bundles of the midrib and of each of the two secondary bundles at the petiole. With a total cross-sectional area of the vessels at the petiole of about $1.1 \cdot 10^3 \ \mu\text{m}^2$, $l_{th} \approx 1$ mm for each nL of wound liquid drawn into the xylem (solid blue line in Fig. S4b).

We note that these values are order-of-magnitude estimates, as several parameters with large variability affect this process. First, the depth of the ruptured tissue may differ between plants, as may the total cross-sectional area of the vessels and the bundle (the midrib, the secondary bundles or a combination of both) that takes up most of the wound liquid. The blue shaded area in Fig. S4b illustrates the resulting range of $l_{th}$ for a given value of $V_{wound}$ for a range of values of $A_{xyl} = 800 \text{ to } 1350 \ \mu\text{m}^2$ based on the measured area by Caringella *et al.*(*7*). Second, part of the wound liquid may not be available to the xylem, as it may be lost with the portion of the leaf that is cut off. In Fig. S4b, we illustrate the influence of a two-fold increase in $V_{wound}$ (5 to 10 nL) on $l_{th}$ (from about 5 mm, with a range from 4 to 6 mm, to about 9 mm, with a range from 7 to 13 mm). Finally, to reach the distant leaf, the elicitors must travel not only the distance from the cut to the stem but also the “hidden length” within the stem connecting the two leaves (Section S1.A and Fig. S1). Variability in this additional distance may therefore also affect $l_{th}$. Given these uncertainties, we predict a range of $l_{th}$ values, from about 4 to 13 mm, rather than a single value. This range is consistent with our experimental observations in Fig. 2e, where the transition is gradual: most cuts within 6 mm of the stem trigger a $Ca^{2+}$ wave in the distant leaf, and some cuts farther from the stem, up to about 10 mm, still do.

#### B. Calcium, elicitors, and channels kinetics

Here, we discuss the values of the eleven parameters that define the calcium kinetics (Table S2) via Equations S23 to S26. The advection-diffusion of the elicitors involves one additional chemical parameter: the initial concentration of elicitors in the wound liquid, $C_{wound}$ [mM]. See Section S2.A for a discussion of the geometric and hydraulic parameters that govern the advection-diffusion of the elicitors (Equation S18). We divide the parameters into three groups: we take the concentrations, the thresholds and the Hill exponents from the literature, we estimate the efflux and recovery rates from observations, and we fit the remaining four parameters to our measured responses (Section S3).

**Resting cytosolic calcium, $C_{Ca,0}$.** In a typical plant cell, the free calcium concentration in the cytosol at rest is 0.1 to 0.2 µM (Bose *et al.(17)*). We take $C_{Ca,0}$ = 0.1 µM.

**Elicitor concentration in the wound liquid, $C_{wound}$.** Toyota *et al.(13)* estimated, from an in vivo calibration, an apoplastic glutamate concentration of about 50 mM at the cut site of *Arabidopsis* plants and applying 50 mM glutamate to a leaf reproduced the calcium response to wounding. We therefore take $C_{wound} = 50$ mM.

**Opening threshold, $K_e$, and the Hill exponent, $n_e$.** In protoplasts from root cells of Arabidopsis, the glutamate-gated responses reach half of their maximal activation at 0.2 to 0.5 mM (Demidchik *et al.(18)*). Recently, Alfieri *et al.(24)* reported that, in root tips, glutamate triggers no calcium response at 1 and 10 µM, and that the response reaches its plateau between 100 and 500 µM. Here, we take $K_e$ = 0.5 mM, the upper end of this reported range.

With these values $C_{wound}/K_e$ = 100, and the opening is saturated whenever the wound liquid is present,

$$\frac{{C_e}^{n_e}}{{K_e}^{n_e} + {C_e}^{n_e}} \approx 1, \quad k_{open} \approx k_o,$$

and $K_e$ and $n_e$ hardly affect the response. The opening is then a switch: the channels open at the rate $k_o$ while the elicitors are present. We thus take $n_e$ = 2, the number of agonist molecules needed to open the mammalian AMPA receptor (Clements *et al.(25)*).

**Blocking threshold, $K_{Ca}$, and the Hill exponent, $n_c$.** The reported cytosolic calmodulin is between 5 and 40 µM in plant cells (Bose *et al.(17)*), well above the peak calcium concentration, which ranges between 0.3 and 1.4 µM, depending on cell type and stimulus (Martí *et al.(26)*). We therefore write the blocking rate as a function of calcium alone (Equation S25) because calmodulin is in excess compared to calcium.

The block is the binding of the calcium-calmodulin complex to the channel (Yan *et al.(15)*). In cells co-expressing GLR3.3 and calmodulin, the glutamate-gated current is strongly reduced with 1 µM free calcium inside the cell and not without calcium (Yan *et al.(15)*). This concentration is within the range that the cytosolic calcium reaches during a wound response as mentioned above. We therefore take $K_{Ca}$ = 1 µM.

For the Hill exponent of the block we take the simplest form, $n_c$ = 1. This matches the binding of one calmodulin to a single site on the C-terminal domain of GLR3.3 (Yan *et al.(15)*), but the dependence of the block on the calcium concentration has not been measured, so $n_c$ = 1 is an assumption.

**Efflux rate, $k_{off}$.** We set $k_{off}$ from our own record: after the peak, the measured response falls to half in about 10 s and returns to rest within about 30 s (Fig. 4d). We thus choose $k_{off}$ = 0.10 $s^{-1}$. For comparison, Toyota *et al.(13)* showed that the calcium response (measured over the whole distal leaf area) falls from its peak over about 100 s, similar to what we observe for this type of measurement (Fig. 2d).

**Recovery rate, $k_{rec}$.** Blocked channels return to the available state at the rate of $k_{rec}$. We bound this rate from below and from above using observations from other studies. For the lower bound, Shao *et al.(27)* show that fifteen minutes after a root wound, glutamate applied at the wound site triggers a second systemic calcium response of similar size. This suggests that the channels are largely recovered after 900 s, and thus $k_{rec}$ is on the order of 1/900 $s^{-1}$. For the upper bound, Toyota *et al.(13)* imaged glutamate with an apoplastic fluorescent reporter (iGluSnFR). Glutamate was still present 300 s after a cut, when the recording ended (Toyota *et al.(13)*, Fig. 4), although the calcium response had already ended. Under the assumption that the glutamate seen by the reporter is available to bind the channels, the channels have entered the blocked state and have not yet recovered, which suggests that $k_{rec}$ is below 1/300 $s^{-1}$. We thus take $k_{rec}$ = $10^{-3}$ $s^{-1}$, close to the lower estimate of 1/900 $s^{-1}$.

The four remaining parameters, the maximal opening rate $k_o$, the closing rate $k_c$, the maximal blocking rate $k_b$ and the maximal influx $J_{\max}$, are fitted to our measured response. The opening rate sets how fast the channels open while the elicitors are present. The closing rate and the blocking rate both end the influx, but in different ways: closing does not depend on the calcium concentration and returns the channel to the available state, whereas the blocking rate increases with the calcium concentration and thus acts as negative feedback on the influx. The maximal influx sets the amplitude of the calcium peak.

### S3. Fit of the calcium kinetics parameters to the measured calcium response

In this section, we describe the fit of the four free parameters to the calcium response measured at the leaf base (LB) of L3, (Section S3.A). We then test a series of four kinetic mechanisms of increasing complexity for compatibility with the measured responses (Section S3.B). We present the fitted parameters of our model and its comparison with the measured response and explain why the response of the model has weak dependence on the duration of the elicitor plug (Section S3.C). Finally, we examine which parameters the data constrain and what the model fails to capture (Section S3.D).

#### A. Fitting procedure

The data that we fit are the calcium responses measured at the leaf base (LB) of leaf 3 in $n = 10$ plants (Fig. 4d). We align each trace at the arrival of the calcium wave, average the traces, and divide the mean and the standard deviation (SD) across plants by the peak of the mean, such that the measured responses peak at 1. We characterize a response by its rise time, i.e., the time from the arrival to the peak, and by its full width at half maximum (FWHM), as shown in Fig. 4a. The measured rise time is $15.3 \pm 1.7$ s and the FWHM is $19.9 \pm 2.7$ s (mean ± SD).

The input to Equations S23 to S26 is the temporal profile of the elicitor concentration at LB, which we refer to as the elicitor plug. We obtain this profile from the COMSOL simulation of the transport of elicitors through vein network (Fig. 5g). Since we measure the fluorescence of the calcium reporter rather than the elicitor concentration, the duration of the plug in each plant is not known experimentally. In the model, the plug duration depends on the volume of the wound liquid, $V_{wound}$, and the transpiration rate, $E$, scaling approximately as $V_{wound}/E$. Fig. S6. shows how the plug duration at LB of leaf 3 and $V_{wound} = 5$ nL changes for transpiration rates ranging from 0.25 to 2 mmol $m^{-2}$ $s^{-1}$ which covers the range of our experiments in the gas-exchange chamber (0.22 to 1.85 mmol $m^{-2}$ $s^{-1}$; Table S9). Furthermore, a larger volume of wound liquid will result in longer plugs. Despite this expected variability in plug duration, the temporal dynamics of the measured $Ca^{2+}$ responses remain largely independent of transpiration rate (Fig. 4f,g). To capture this, we consider five elicitor plugs with durations of 3, 6, 12, 24 and 40 s, and seek for a single set of parameters that reproduces the measured calcium response across all five plug durations.

To compare the response of the model with the measured response, we align the two (measured and simulated data) at the arrival of the calcium wave. In the experiments, we define the arrival as the time at which the fluorescence signal rises above its baseline by 5 SD. Across our dataset, this threshold corresponds to $3.0 \pm 1.9\%$ of the peak fluorescence. To maintain consistency between the experiments and the simulations, we apply an equivalent criterion to the model and define the arrival as the time at which the rise of the cytosolic calcium concentration reaches 3% of its peak.

We quantify the difference between the model and the data with a mismatch parameter, $\delta$, which combines the shape of the calcium response and its peak for the five plugs:

$$\delta = \frac{1}{5}\sum_{p}\sum_{i}\left(\frac{m_{p,i} - d_i}{s_i}\right)^2 + \sum_{p}\left(\frac{P_p - 1.2}{0.24}\right)^2. \tag{S32}$$

In the first term, $m_{p,i}$ is the normalized calcium response of the model, to plug $p$ at the time point $i$, $d_i$ is the measured calcium response, and $s_i$ is its SD across plants. This term thus accounts for the disagreement between the shapes of the simulated and the measured calcium responses. In the second term, $P_p$ [µM] is the peak of the response of the model to plug $p$, which we compare with the reference peak of 1.2 µM above the resting concentration, i.e., a peak calcium concentration of 1.3 µM (within the range of peak concentrations given in Section S2.B). We scale this difference by 0.24 µM (±20% of the reference peak, i.e., 40% from the highest value to the lowest), similar to the variability in the measured fluorescence peak across experiments at LB. Since the same reference is used for all plugs, this term penalizes a peak that changes with the plug duration. We note that the two terms do not contribute equally to the mismatch: the first term sums over 346 time points for each plug, whereas the second term has a single value for each plug, such that the mismatch is set mainly by the shape of the response while the second term forces the calcium concentration to be in the reported range.

We define the best set of parameters as the one that minimizes $\delta$. Since $\delta$ is a sum of squares (Equation S32), we minimize it with a least-squares method, which we apply to the logarithms of the four parameters, since their possible values span several orders of magnitude; the logarithm also keeps the rates and the influx positive. This method moves from a starting set toward the nearest minimum of $\delta$. For the starting values of the three rates, we select values from a range of 0.001 to 10 $s^{-1}$. For the influx, reaching a peak of 1.2 µM within a rise time of around 15 s requires $J_{\max}$ of around 0.1 µM $s^{-1}$, and we select values from a range of 0.1 to 10 µM $s^{-1}$. We spread the starting sets evenly on a logarithmic scale with a Sobol sequence(*28*), which covers the range without the clusters and the gaps that random points leave. We use 64 ($2^6$) sets since the balance properties of a Sobol sequence hold when the number of points is a power of two. These ranges apply to the starting values only and do not bound the fit, such that a fitted parameter can end outside them, as the closing rate did (see Section S3.C).

We then group the resulting sets, i.e., the end values of each of the 64 fits after convergence, by the following rule: two sets belong to the same group when their converged $\delta$ differ by less than 0.1% and each parameter differs by less than 1% (values of $k_c$ that are both below $10^{-4}$ $s^{-1}$ count as the same). The lowest minimum is the fitted set. Of the 64 starting sets, 60 ended at the fitted set. We implemented the model and the fit in Python with SciPy(*29*), where Equations S23 to S26 were solved with the LSODA solver and the mismatch was minimized with the trust-region reflective least-squares algorithm.

#### B. Model orders

Before presenting the fit of our model, we test which mechanisms of the kinetics our modeling requires. To do so, we compare five models of increasing order for the cytosolic calcium concentration at LB, where each order adds one mechanism to the one before it, and the highest order, O4, is the model presented in Section S1.D (Equations S23 to S26). All orders are driven by the same five elicitor plugs and share the resting concentration $C_{Ca,0}$. We fit each order with the procedure described above.

We start with the simplest representation of the Ricca hypothesis(*30*) (as we interpret it), in which the calcium wave replicates the elicitors (Ricca factors) traveling through the xylem. In this zero-order model, O0, the calcium follows the elicitors with no dynamics, i.e., the rise of the calcium concentration is proportional to the elicitor concentration:

$$C_{Ca} - C_{Ca,0} = \mathcal{A}\, C_e(t), \tag{S33}$$

with a single free parameter, $\mathcal{A}$, which is the proportionality constant.

In the next order, O1, we add the simplest dynamics of the calcium: a first-order influx that is proportional to the elicitor concentration and a first-order efflux that is proportional to the calcium level above rest, $C_{Ca,0}$:

$$\frac{dC_{Ca}}{dt} = k_{on}\, C_e(t) - k_{off}\left(C_{Ca} - C_{Ca,0}\right), \tag{S34}$$

where the free parameters are $k_{on}$ and $k_{off}$.

Next, for model order two, O2, we add the nonlinearity of the GLR channels, where the influx saturates with the elicitor concentration through a Hill function,

$$\frac{dC_{Ca}}{dt} = J_{max}\, \frac{C_e^{n_e}}{K_e^{n_e} + C_e^{n_e}} - k_{off}\left(C_{Ca} - C_{Ca,0}\right), \tag{S35}$$

where the free parameters are $J_{max}$, $k_{off}$ and $K_e$.

Orders O0 to O2 share one property: none of them can end the calcium influx while the elicitors are present. In O0, the calcium response is the elicitor plug itself. In O1 and O2, the influx continues for as long as the plug lasts, so the calcium keeps rising until the plug has passed and falls only afterward, at the rate $k_{off}$. In these three orders, the rise time of the response therefore follows the duration of the plug, which we expect to range from 3 to 40 s between plants (Section S3.A). The measured response, in contrast, keeps its shape, with a rise time of 15.3 ± 1.7 s (Fig. 4f,g). We thus do not expect O0 to O2 to reproduce the measured response for all plugs with a single set of parameters. We nevertheless fit these orders, to find the set of parameters that comes closest to our measured data.

For the next order, model order three, O3, we add the dynamics of a channel with two states and no blocking. Thus, the channels open at a rate set by the elicitors and close at a rate $k_c$, and the influx is proportional to the open fraction,

$$\frac{dO}{dt} = k_o \, \frac{C_e^{n_e}}{K_e^{n_e} + C_e^{n_e}} (1 - O) - k_c \, O, \tag{S36}$$

$$\frac{dC_{Ca}}{dt} = J_{\max} \, O - k_{off} \left( C_{Ca} - C_{Ca,0} \right), \tag{S37}$$

where the free parameters are $k_o$, $k_c$, $k_{off}$, $J_{\max}$ and $K_e$. In principle, this model can give calcium responses that outlast the elicitor plug, since the channels open and close with their own dynamics and the influx does not end immediately once the elicitor plug is gone.

Finally, O4 adds a third state to the model, based on the work of Yan *et al.*(*15*), the blocked state, which open channels can enter at a rate that increases with the cytosolic calcium and leave slowly, at the rate $k_{rec}$ (Equations S23 to S26).

Table S3 provides the fitted values of each order, and Fig. S7 shows the responses to the five plugs. As mentioned above, orders O0 to O2 have no state that ends the influx while the elicitors are present. In O0, the response is simply the plug itself. In O1 and O2, the calcium keeps rising for as long as the plug lasts and falls only after the elicitors are gone, such that the response lengthens with the plug (Fig. S7b). From the 3 s to the 40 s plug, the FWHM grows from 14.9 to 41.7 s in O1 and from 19.6 to 45.9 s in O2, and the peak grows 6.6-fold and 2.8-fold, respectively. None of these orders can thus give a response with the same shape for short and long plugs.

The order O3 can end the influx only by closing, and closed channels open again as long as the elicitors are present. As a result, the open fraction settles at a steady level, and for long plugs the calcium reaches a plateau instead of falling (Fig. S7b). From the 3 s to the 40 s plug, the peak grows 3.5-fold and the FWHM grows from 21.9 to 46.5 s. We note that the fit does not determine $k_o$ and $K_e$ of O3 separately. The fit drives $K_e$ far above the elicitor concentration at LB (~24 mM at its peak), where the opening rate in Equation S36 reduces to $k_o C_e^2 / K_e^2$ and depends only on the ratio $k_o / K_e^2$. Accordingly, 38 of the 64 fits end within 1% of the lowest $\delta$, with $K_e$ between 34 and 1259 mM and with values of $k_c$, $k_{off}$ and $J_{\max}$ that differ by less than 7%. We thus report $k_o / K_e^2$ in Table S3.

Only O4 ends the response while the elicitors are still present and keeps its shape across the plugs, with a FWHM of 25.2 to 26.7 s from the 3 s to the 40 s plug. Since blocked channels recover slowly, once the calcium has blocked the channels, the influx ends even if the elicitors remain. The mismatch of O4 ($\delta$ = 79.5) is about five times lower than that of O3, although O4 has one fitted parameter less, $K_e$. The block is thus the minimal mechanism that our modeling requires, and in the following sections we present the fit of O4 in detail.

#### C. Fitted parameters and comparison with the measured response

We now interrogate the predictions and parameter values of the O4 model further. Fig. S8a shows the response of the model with the fitted parameters to the five plugs together with the measured response. We obtain $k_o$ = 0.189 $s^{-1}$, $k_b$ = 0.209 $s^{-1}$ and $J_{\max}$ = 0.384 $\mu M\ s^{-1}$, while the fit drives the closing rate toward zero, with a mismatch of $\delta$ = 79.5 (shape term, 76.8; peak term, 2.7). The four fits that did not converge to this set of parameters ended with a much larger mismatch value ($\delta$ of 158 or more).

The fitted opening and blocking rates correspond to timescales of about 5 s ($1/k_o$ and $1/k_b$). We note that these rates are orders of magnitude slower than the gating of a channel, which are usually in the milliseconds range. This is expected, as each of these rates lumps several processes together. $k_o$ lumps the delivery of the elicitors from the xylem vessels to the nearby cells, their binding to the channel receptor and the opening of the channel (which is the fast step), and $k_b$ lumps the binding of calcium to calmodulin and the mechanical blocking of the channel by the calmodulin-calcium complex.

The response of the model begins about 1 s after the elicitors arrive at LB, where we take the arrival of the elicitors as the time at which their concentration reaches 3% of its peak. The calcium response thus follows the elicitors closely, in line with the similar dynamics of the calcium wave and of a tracer carried by the flow that were reported by Bellandi *et al.*(*14*)

Table S4 provides the rise time, the FWHM and the peak of the response of the model to each plug, together with the difference of the rise time and of the FWHM from their measured values (Fig. S8b,c). For plugs of 12 s and longer, the response hardly depends on the plug duration: from the 12 s to the 40 s plug, the rise time changes by 0.7 s, the FWHM by 2.4 s and the peak by 1%. Shorter plugs give a response of similar shape but with a lower peak. The peak of the 3 s plug is 34% lower than that of the 40 s plug (Fig. S8c). The reason for this behavior is the closing rate. The fit drives $k_c$ toward zero, i.e., it keeps lowering $k_c$ until $\delta$ no longer changes, which we denote by $k_c \rightarrow 0$. Closing therefore does not help the fit, and open channels leave the open state by the block alone. The comparison of the model orders shows why (Section S3.B): a channel that closes becomes available again, and the elicitors reopen it as long as they are present, such that the response grows with the plug duration, as in O3. Without closing, a channel that the elicitors have opened stays open until the calcium blocks it. The plug duration then only sets how many channels open, while the block and the efflux set the dynamics of the response once the opening has ended.

The absence of closing also explains the lower peaks of the short plugs. For a rectangular plug of duration $\tau$ with saturated opening and no closing, the available fraction decreases as $dA/dt = -k_o A$ during the plug, such that the fraction of the channels that the plug opens is $1 - e^{-k_o \tau}$. For $k_o$ = 0.189 $s^{-1}$, this fraction is 0.43 for a 3 s plug and 0.90 for a 12 s plug. A short plug thus opens only a part of the channels, whereas plugs of 12 s and longer open most of them.

#### D. Parameters that the data constrain: sensitivity test

To examine which parameters shape the response, we start from the fitted set (Section S3.C) and change one parameter at a time, while keeping all the others at their fitted or set values, without refitting. We multiply the rates and the concentrations by ¼, ½, 2 and 4, and set the Hill exponents to $n_e$ = 1 and 4 and to $n_c$ = 2 and 4. Since the fit drives the closing rate toward zero, we instead give it the values 0.0025, 0.005, 0.02 and 0.04 $s^{-1}$. Fig. S9 shows the resulting responses to the 12 s plug, and Fig. S10 shows the changes of the rise time, the FWHM and the peak for the 3, 12 and 40 s plugs.

Figs. S9 and S10 show that, within the tested range, five parameters affect the calcium response the most: the blocking rate, the efflux rate, the opening rate, the maximal influx and the blocking threshold. Slower rates of blocking or efflux ($k_b$ or $k_{off}$ multiplied by ¼) lengthen the rise time by 5.3 to 7.3 s, improving agreement with the data, but also widen the FWHM by 20 to 25 s and raise the peak by 52% to 70%. A faster block or efflux (multiplied by 4) narrows the FWHM toward the data, by 3.5 to 9.7 s, but shortens the rise time by 3.1 to 4.7 s. Similarly, a slower opening ($k_o$ multiplied by ¼) lengthens the rise time by 2.6 to 7.8 s and widens the FWHM by 3.0 to 14.4 s. The influx mainly sets the amplitude: the peak changes by −67% to −69% for $J_{\max}$ multiplied by ¼ and by +209% to +215% for $J_{\max}$ multiplied by 4, while the rise time does not change much.

Of these parameters, we set the efflux rate and the blocking threshold and do not fit them (Section S2.B). To test the choice of the efflux rate, we fit $k_{off}$ together with the four fitted parameters. From four starting values between 0.05 and 0.4 $s^{-1}$, the fit returns $k_{off}$ = 0.102 $s^{-1}$ with the same mismatch ($\delta$ = 79.5), which is consistent with the value of 0.10 $s^{-1}$ that we set from the decay of the measured response.

The blocking threshold and the Hill exponent of the blocking act through the blocking rate, $k_{block}(C_{Ca})$. A higher $K_{Ca}$ means that more calcium is needed to block the channels and thus acts like a slower block: for the 12 s plug, multiplying $K_{Ca}$ by 4 lengthens the rise time by 2.9 s, widens the FWHM by 8.2 s and raises the peak by 39%. A higher $n_c$ makes the block switch on more sharply: for the 12 s plug, $n_c$ = 4 shortens the rise time by 1.3 s and narrows the FWHM by 2.8 s. Importantly, $K_{Ca}$ and $k_b$ and $n_c$ compensate each other all through the rate $k_{block}(C_{Ca})$: when we multiply $K_{Ca}$ by ½ or by 2 and refit the four parameters, $\delta$ changes by at most 1.8, with $k_b$ between 0.16 and 0.31 $s^{-1}$. The data therefore cannot determine $K_{Ca}$ separately from $k_b$, which is why we set $K_{Ca}$ from the literature (Section S2.B).

The closing rate has little effect up to 0.02 $s^{-1}$. For $k_c$ between 0.0025 and 0.02 $s^{-1}$, the rise time and the FWHM change by 1.8 s or less and the peak by about 8% or less for the three plugs. At $k_c$ = 0.04 $s^{-1}$, the closing becomes visible: the peak of the 3 s plug drops by 15% and its FWHM by 3.3 s, while the FWHM of the 40 s plug widens by 2.6 s. Finally, the response hardly depends on $K_e$, $n_e$, $k_{rec}$ and $C_{Ca,0}$.

The model does not fully reproduce the shape of the measured response. As shown in Section S3.C, the model rises faster than the measured response and its response is wider. The sensitivity test shows that no single parameter can correct both differences, since each parameter moves the rise time and the FWHM in the same direction, whereas the data require a longer rise time together with a narrower width (Fig. S10). This suggests that the difference is a limit of the kinetic scheme, which has a single opening step and a first-order efflux, and not of the values of its parameters. It may point to a mechanism that is missing from the model, or to a nonlinear relation between the fluorescence of the reporter and the calcium concentration.

#### S4. Numerical solutions and other analyses and considerations

The model (Equations S1 to S27) was solved with the finite element method in COMSOL Multiphysics 6.2. The tissue of each leaf is a two-dimensional domain, $\Omega$ (Fig. S1a), and the xylem bundles (the veins) are one-dimensional curves, $\Gamma$, embedded in it, on which Equations S10, S18 and S23 to S26 are solved and coupled to the tissue through Equation S12.

##### A. Petiole cut near the stem (Fig. 5)

Fig. 5 shows the solution of the model for a cut of the petiole of L1 at $l_{cut}$ = 2 mm from the stem node. We use the geometry of Fig. **S1**, where the leaf area of the modeled plant is $A_{plant}$ = 1.58 $cm^2$; after the cut, the remaining plant (leaves 3 and 6) has an area of 1.08 $cm^2$ and 260 mm of veins. The volume of the wound liquid is $V_{wound}$ = 10 nL (Section S2.A), and the transpiration flux per leaf area is $E$ = 1 mmol $m^{-2}$ $s^{-1}$. All other parameters take the values of Table **S2**.

As a check of the solution, we verify that the total quantity of elicitors in the plant after the wound site dries equals the initial amount in the wound liquid, $V_{wound}C_{wound}$ = 500 pmol. Movie S6 shows this solution. Movies S7 to S9 show the solutions for a cut at the tip of L1 and for the same petiole cut with simulated L3 taped and with both L3 and L6 taped, meaning that we blocked their transpiration; these cases are described in the legend of each movie.

##### B. Comparisons between wet and dry wounding conditions

In our previous work, we considered wounds with excess available water (Bacheva *et al.*(*1*) SI, Section S12). For such “wet wounds”, the wound site remains a source of water forever ($\tau_{wet} \rightarrow \infty$) and the wound volume is infinite ($V_{wound} \rightarrow \infty$). Such wounds can allow for full poroelastic relaxation of the initial stress in the xylem and tissue, because they provide liquid to the xylem in the stem through a lower resistance than that of the roots. We showed that this relaxation of the tissues (not of the xylem which occurs too quickly – see Section S4.D) can make a significant contribution, alongside transpiration, to the mass flows that carried elicitors to distal parts of the plant.(*1*) In contrast, in the present work, we focus on dry wounds for which no external water is added at the wound site. Instead, the volume of wound liquid originates only from the symplastic content of the ruptured cells (assumption 5) such that the available volume is small ($V_{wound} \cong 10$ nL for a petiole cut) and the duration of the wet condition is brief ($\tau_{wet} \cong 12\ s$ for the case of Section S4.A). For this dry case, we find that transpiration serves as the dominant origin of the mass flow that carries elicitors, as illustrated by the extinction of signals in leaves with obstructed transpiration (Fig. 3a-e) and the linear trend in signal speed with transpiration rate (Fig. 3g). To explain these distinct behaviors, we assess the time scale ($\tau_t$) and volume ($V_{relax}$) for tissue relaxation for comparison with the depletion time ($\tau_{wet}$) and wound volume ($V_{wound}$).

The relaxation of the tissue is characterized by the timescale for poroelastic diffusion of changes in pressure from the xylem into the surrounding tissues: $\tau_t = W^2/\kappa_t$ (Bacheva *et al.(1)* SI, Eq. S30), where $2W$ [m] is the vein spacing (Fig. S11a). For the parameters of our previous work ($2W$ = 0.4 mm and $\kappa_t$ = $10^{-10}$ $m^2$ $s^{-1}$), the tissue relaxes on the order of hundreds of seconds (Bacheva *et al.(1)*, Fig. 2D, E). For the plant of Section S4.A, with a mean vein spacing of $2W \approx 0.4$ mm (260 mm of veins on 1.08 $cm^2$ of leaf) and $\kappa_t = \mathcal{k}_t/\xi_t = 6 \cdot 10^{-10}$ $m^2$ $s^{-1}$ (Table S2), $\tau_t \approx 70$ s. For a wet wound ($\tau_{wet} \rightarrow \infty$), this full relaxation can occur ($\tau_t \ll \tau_{wet}$) and can drive mass flow rates of the order of those driven by transpiration for the full period during which calcium signals are observed. For a dry wound, the relaxation of the tissue will be truncated long before it is completed ($\tau_t \cong 70\ \text{s} > \tau_{wet} \cong 12\ s$). For these dry wounds, the poroelastic flow driven by tissue relaxation does contribute to the movement of the elicitors from the cut site to the stem ($t < \tau_{wet}$ in Fig. 5d-e) but is quickly eliminated once the wound no longer serves as a source ($t > \tau_{wet}$); beyond this moment, flow of elicitors from the stem to distal tissues is entirely driven by transpiration.

We can also make this assessment in terms of the volume of water required to achieve a complete poroelastic relaxation of the tissue: $V_{relax} = |\psi_{t,0}|\, \xi_t\, \bar{\nu}\, V_t$, where $V_t$ [$m^3$] is the volume of the tissue that the wound liquid can relax, i.e., the tissue of the plant that remains after the cut (Bacheva *et al.(1)* SI, Eq. S12). For the plant geometries considered in this study (Fig. 2b; Fig. S1 – three-week-old *Arabidopsis*), the volume required for complete tissue relaxation, $V_{relax} \cong 190$ nL (for the plant of Section S4.A, with $|\psi_{t,0}| \approx 100$ kPa on average and $V_t \approx 20$ μL) such that $V_{wound}$ (~10 nL) can only provide ~5% of the volume required to relax the tissue. Once the wound liquid is depleted, the tension in the xylem is re-established, and the mass flow driven by the poroelastic tissue relaxation stops. Again, we conclude that transpiration from the distal leaves is therefore the dominant contributor to the mass flow that carries the elicitors (Fig. 5d, e).

In our previous study focused on younger, smaller plants (*Arabidopsis* with only cotyledons), $V_{relax} \cong 0.2$ μL (Bacheva *et al.(1)* SI, Section S12) and, for wet wounds, $V_{wound} \rightarrow \infty$. For this case ($V_{wound} \gg V_{relax}$), we assumed that there was enough water for the tissue to completely relax, and the mass flow associated with this relaxation added to transpiration as an equal contributor to the transport of elicitors to distal parts of the plant (Bacheva *et al.*(*1*), Fig. 4b, c). Non-transpiring plants were therefore predicted to exhibit slower, but not absent, propagation (gray shade in Bacheva *et al.*(*1*), Fig. 4b). Under these wet-wound conditions, elicitors can, in principle, reach the ends of vascularly connected distal leaves, and the threshold length, $l_{th}$, is the length of the vascular path from the wound to a distal leaf.

##### C. Effect of the osmotic potential of the elicitors

In our previous work, we neglected the osmotic potential of the elicitors, but here we account for the contribution of elicitors to the water potential of the xylem, $\pi_{xyl} = RTC_e$ (Equation S1). The governing equations for this case were introduced in Bacheva *et al.*(*1*), SI Section S3.B (Eqs. S58–S65), although their implications for systemic signaling were not explored in detail.

As the plug of elicitors passes through a vein, it locally reduces the xylem water potential, $\psi_{xyl}$, relative to the adjacent tissue, $\psi_t$. For $C_e = C_{wound} = 50$ mol $m^{-3}$, $\pi_{xyl} = RT\ C_{wound}$ = 124 kPa at the cut, and the plug that reaches LB peaks with $C_e = 23$ mM (Fig. 5g), i.e., $RT\ C_e$ = 57 kPa. For comparison, this osmotic contribution is larger than the xylem tension before the cut and than the difference between the water potential of the xylem and of the adjacent tissue before the cut. As a result, water can be drawn from the tissue into the xylem across the xylem–tissue interface (Equation S7). This local influx of water from the tissue into the xylem generates an additional pressure transient. Unlike the initial, fast pressure transient in the xylem, this secondary transient is generated at the location of the moving elicitor plug and thus propagates through the xylem with the velocity of the elicitor plug. This process suggests that elicitor transport may not only activate ligand-gated channels directly but also induce local changes in xylem pressure and tissue turgor pressure, which could potentially activate mechanosensitive channels and trigger calcium waves in the surrounding tissue.

To examine this possibility, we followed the water potential of the xylem and the change of the water potential of the tissue from its value before the cut (Fig. **S11**). While the wound is wet and before the elicitors arrive, the potential rises by about 3 kPa in the xylem and by less in the tissue next to the veins, as described above for the dry cut (Section S4.B). These changes are too small to be seen on the color scales of the maps (Fig. **S11**b and c). When the elicitors arrive, the potential of the xylem falls by 54 kPa at LB and at LB+3, and the tissue next to the veins loses water to the xylem (Fig. **S11**c to e). This change spreads from the veins into the tissue and decreases with the distance from the vein (Fig. **S11**g): at LB+3, $\psi_t$ falls by 44 kPa at the midrib, by 19 kPa at 0.1 mm and by 8 kPa at 0.2 mm, and it reaches its minimum later with distance, 22 s after the cut at 0.1 mm and 30 s at 0.2 mm (Fig. **S11**h). After the elicitors pass, the xylem recovers at once, and the tissue at 0.1 mm from the midrib returns to within 1 kPa of its value before the cut about 60 s after the cut (Fig. **S11**f, h).

These predictions suggest that the passage of elicitors can indeed generate a secondary hydraulic wave that extends beyond the vasculature and could potentially contribute to the activation of mechanosensitive channels in the surrounding tissue. However, the predicted changes in tissue water potential attenuate with distance from the veins and last less than a minute (Fig. S11g, h). Whether these perturbations are sufficient to trigger calcium waves, particularly at locations farther from the veins, remains unclear. A direct comparison between the spatial and temporal evolution of the predicted tissue pressure changes and the observed calcium responses would be needed to establish whether this mechanism contributes to the propagation of calcium waves into the surrounding tissue.

#### D. Effect of xylem relaxation on displacement of elicitors from the wound site

In Section S4.B above, we considered the mass flows associated with the poroelastic relaxation of the tissue. Here, we consider the faster relaxation of the xylem. Following the wounding event, changes in the xylem pressure propagate with the poroelastic diffusive timescale $\tau_{xyl} = L^2/\kappa_{xyl}$, where $L$ [m] is the length of the plant (Bacheva *et al.(1)* SI, Eq. S29). For a small plant ($L \approx 1$ cm), the xylem relaxes within less than a millisecond (Bacheva *et al.(1)*, Fig. 2C, E; current work, Fig. 5e). Unlike tissue relaxation (Section S4.B), we predict that the xylem can fully relax even for dry wounds ($\tau_{xyl} \ll \tau_{wet}$). Now considering the volume of water required to relax the xylem, we have $V_{xyl,relax} = |P_{xyl0}| \, \xi_{xyl} \, \bar{\nu} \, V_{xyl}$, where $V_{xyl}$ [$m^3$] is the volume of the connected xylem vessels (by analogy with Bacheva *et al.(1)* SI, Eq. S12). This volume is less than 1 pL (0.5 pL for the plant of Section S4.A, with $|P_{xyl0}| \approx 10$ kPa and $V_{xyl} = 55$ nL). Therefore, the relaxation of the xylem is too short-lived and involves too little water to displace elicitors over macroscopic distances; we do not expect relaxation of the xylem to contribute to the movement of elicitors from the wound site to the stem.

### S5. Supplementary figures

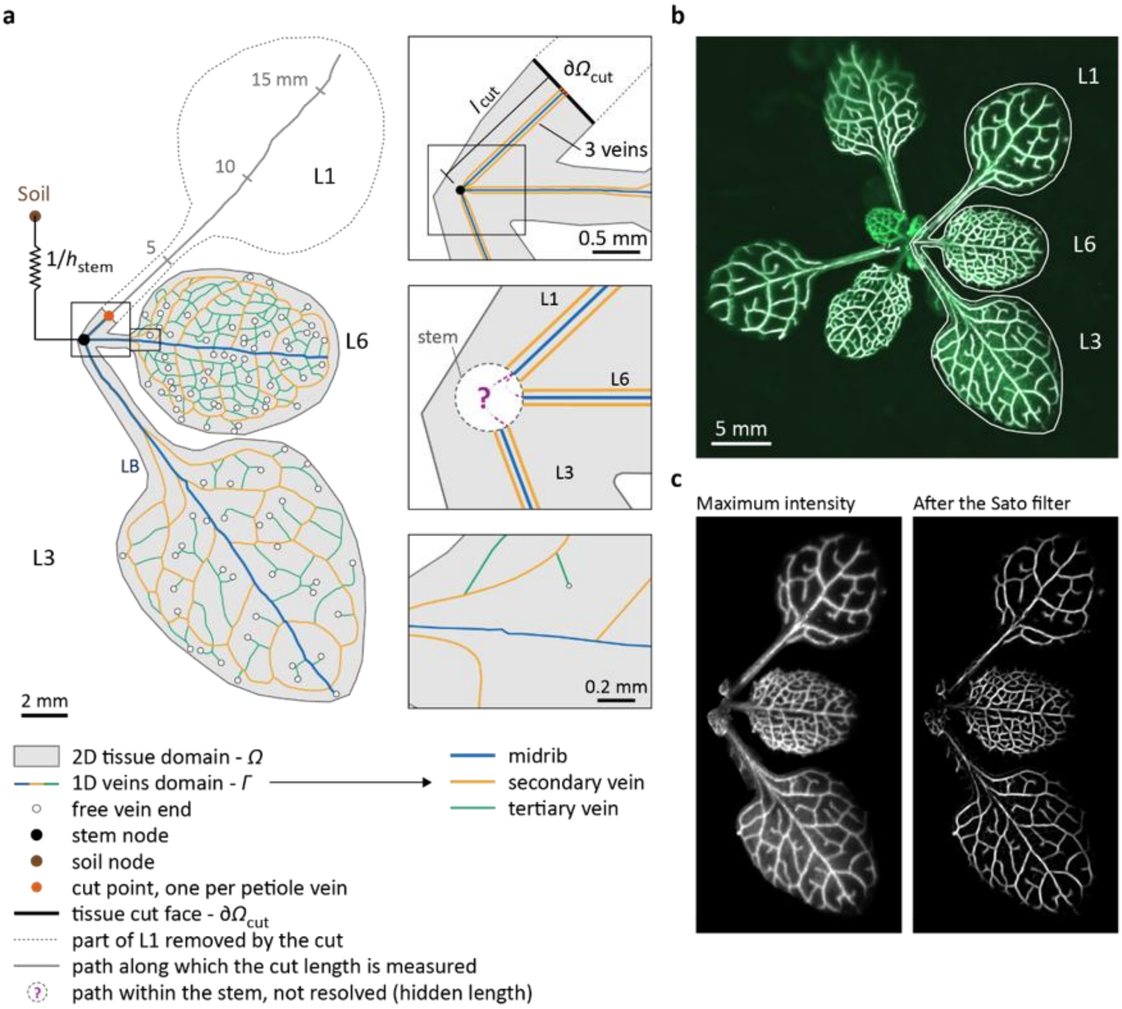


**Fig. S1. Model geometry and vein network. a,** Model domain for the reference cut, $l_{cut} = 1.5$ mm: tissue sheets (gray) and vein network, colored by vein order. The cut position, $l_{cut}$, is measured from the stem node along the petiole and the midrib of L1 (gray line), and the part of L1 beyond the cut (dashed) is removed; squares mark the close-ups. Close-ups, from top: the stem node in the model, where the three bundles of each petiole meet at a single point (the square marks the next close-up); the same region in the plant (schematic, not to scale), where the petioles connect through the vasculature of the stem over a path that the model does not resolve, the hidden length (dashed circle and question mark); and the leaf base of L6, where the three bundles of the petiole join the midrib and the two secondary veins. **b,** Fluorescence image of an R-GECO1.2 plant wounded at the root tips, from which the veins and the outlines of L1, L3 and L6 were traced. **c,** Maximum of each pixel over frames 35 to 145 of the calcium video (0.5 s apart), cropped around L1, L3 and L6 (left), and the same image after the Sato ridge filter (right; Section S1.A). The leaf thickness, $d_{th}$, the cross-section of the vessels of each bundle, $A_{xyl}$, and the perimeter of its interface with the tissue, $\wp_{bs}$, are not part of the geometry; they enter the model as parameters (Section S1.B).

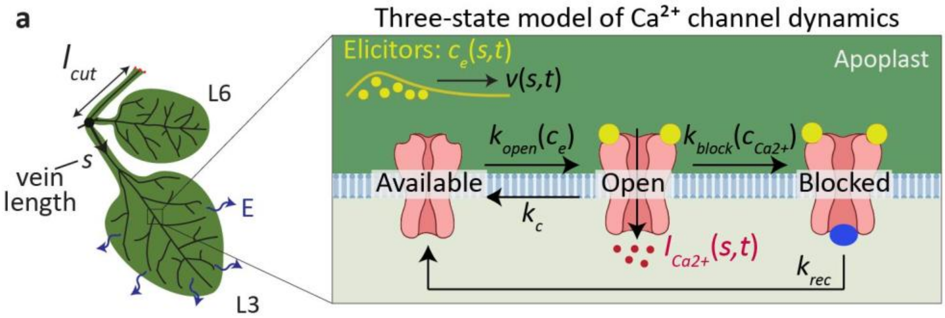



**Fig. S2. Channel and calcium kinetics.** Each channel is available ($A$), open ($O$) or blocked ($B$). Elicitor binding opens available channels at the rate $k_{open}(C_e)$. Open channels close in a first order process with a rate constant, $k_c$ and a $Ca^{2+}$/calmodulin-dependent rate constant, $k_{block}(C_{Ca})$. Blocked channels recover in a first order process with a rate constant, $k_{rec}$ (Equations S23-S25). Calcium enters the cytosol through the open channels in a zeroth order process with a mass transfer rate, $J_{max}O$ and is cleared in a first order process with a mass transfer rate constant, $k_{off}$ (Equation S26).

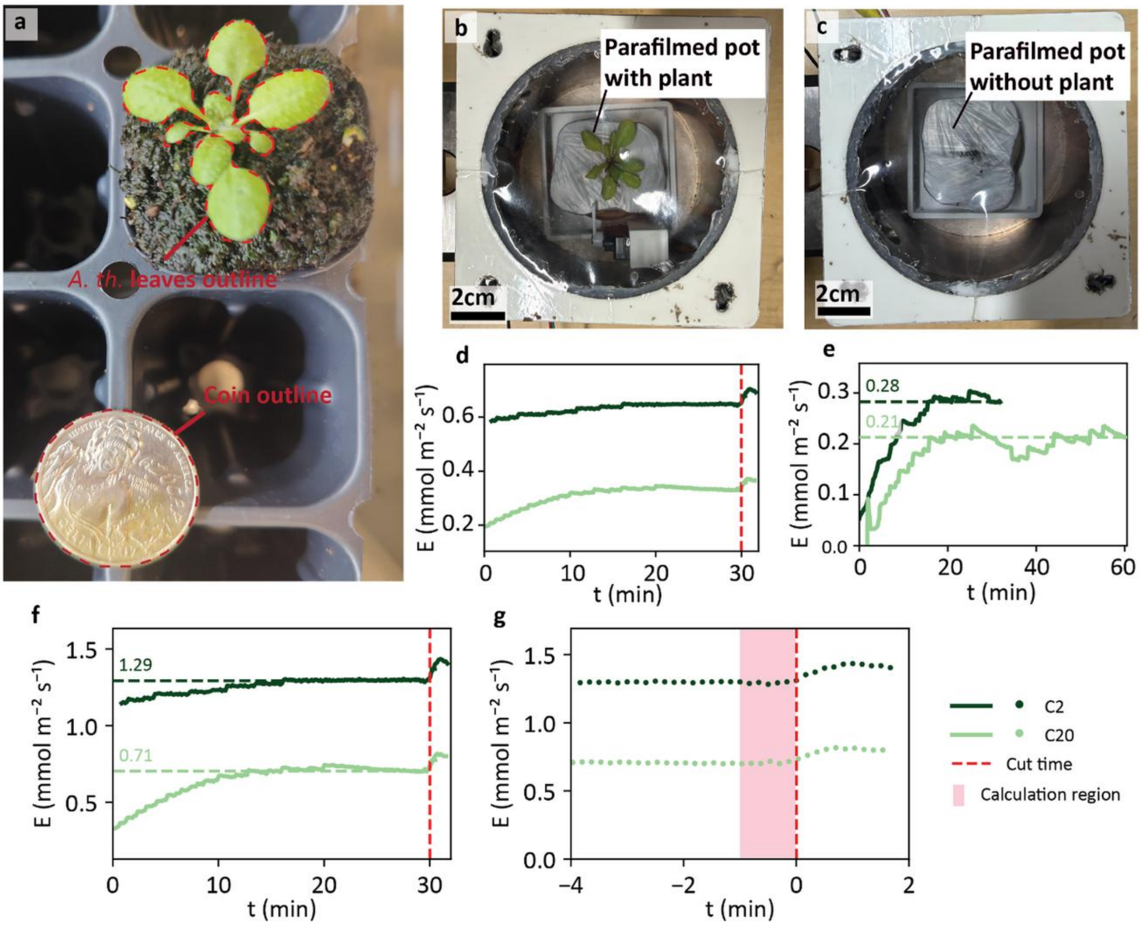



**Fig. S3. Measurement and correction of the transpiration rate, and transpiration rate before and after the petiole cut. a,** Representative image of an *A. thaliana* plant photographed alongside a US quarter coin before the experiment, used to determine the actual leaf area for correcting the gas-exchange measurements. **b, c,** Representative setups of the LI-6800 small plant chamber containing a Parafilm-covered pot with (b) and without (c) the plant. The measurement without the plant was made after the measurement with the plant, on the same pot. **d, e,** Representative time courses of the raw transpiration rate measured with the plant (d) and of the soil evaporation background measured without the plant (e), both based on an assumed leaf area of 10 $cm^2$. **f,** Corrected transpiration rates after adjustment for the actual leaf area and subtraction of the soil evaporation background (Equation 1 in Materials and Methods). **g,** Enlarged view of the corrected transpiration rates from 4 min before to 2 min after cutting, with the time axis shifted to set the cut at $t = 0$. Red dashed lines indicate the cut time, and the red shaded region indicates the 1-min interval immediately before cutting, over which the corrected transpiration rate was averaged to obtain the representative value for each experiment. In d to g, C2 (dark green) and C20 (light green) are two replicates with a higher and a lower transpiration rate. All measurements were made in the LI-6800 small plant chamber at a vapor pressure deficit (VPD) of 0.8 kPa and $CO_2$ of 420 µmol $mol^{-1}$ (Materials and Methods). The transpiration data of all replicates are summarized in Table **S9**.

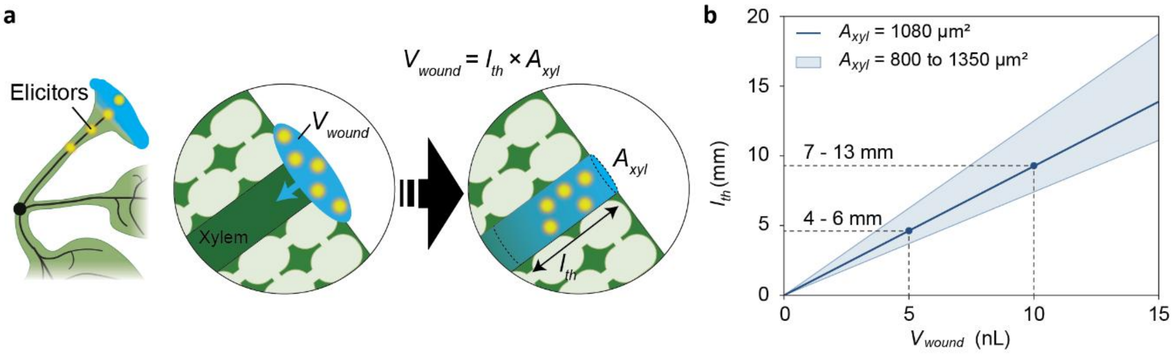


**Fig. S4. Estimation of the length threshold, $l_{th}$. a,** Schematic illustration of how the wound liquid is drawn into the xylem and how its volume ($V_{wound}$) sets the threshold length, $l_{th} = V_{wound}/A_{xyl}$ where $A_{xyl}$ is here the total cross-sectional area of the vessels of the three bundles of the petiole, $A_{xyl,midrib} + 2A_{xyl,2°}$ (Equation S31). **b,** Estimated $l_{th}$ as a function of $V_{wound}$. The solid line represents the estimation based on $A_{xyl} \approx 1.1 \cdot 10^3$ $µm^2$, while the shaded region indicates the range corresponding to $A_{xyl}$= 800–1350 $µm^2$. For $V_{wound}$ = 5 and 10 nL, $l_{th}$ = about 5 mm (4 to 6 mm) and about 9 mm (7 to 13 mm), respectively.

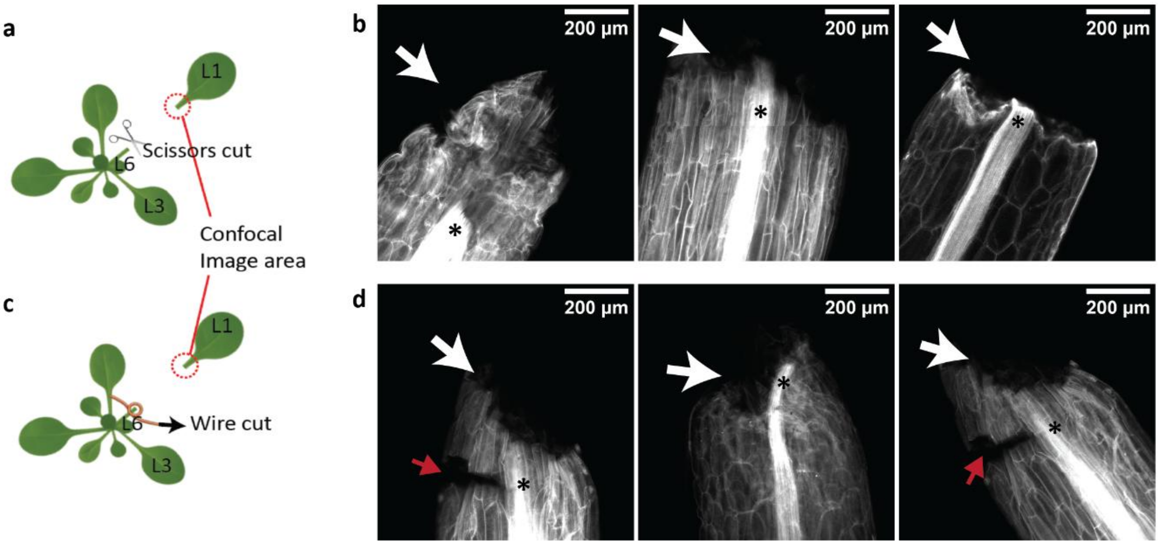


**Fig. S5. Propidium iodide staining of *Arabidopsis* leaves following a petiole cut with scissors or with the automated wire cutter. a, c,** Schematic illustrations of the scissors-cut (a) and automated wire-cut (c) procedures used to sever the L1 petiole. The red dashed circles indicate the wound sites at the remaining cut ends of the L1 petioles, which were subsequently stained with propidium iodide (PI) and examined by confocal microscopy. **b, d,** Representative confocal images of PI-stained tissue at the L1 petiole cut sites following scissors-cut (b) and automated wire-cut (d). Three independent biological replicates are shown for each treatment, arranged from left to right. Black asterisks indicate the severed midveins, white arrows indicate the primary cut sites, and red smaller arrows indicate secondary wound sites produced by the wire. Scale bars, 200 µm.

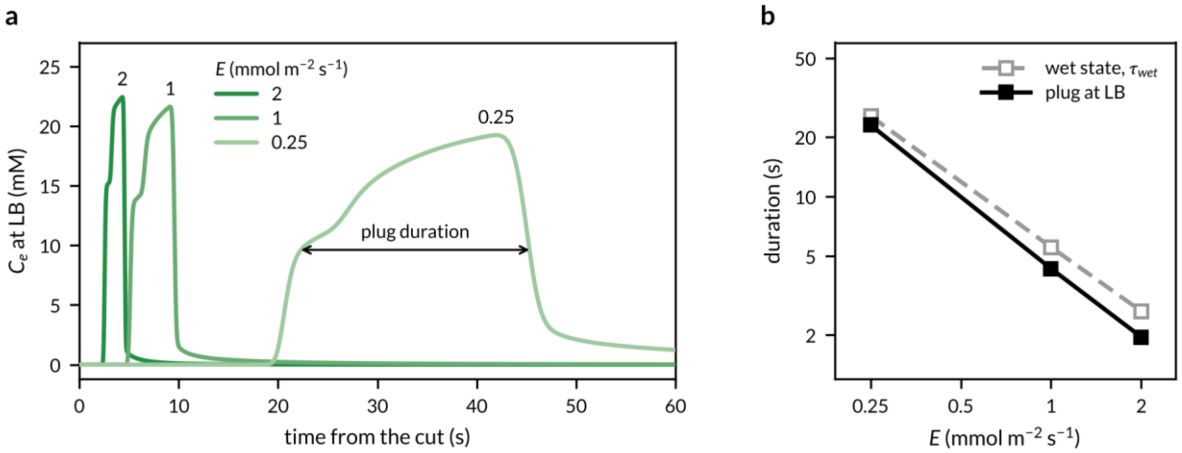


**Fig. S6. Elicitor plug at LB for different transpiration rates.** **a,** Elicitor concentration at LB, $C_e$, as a function of the time from the cut, for a cut of the L1 petiole at $l_{cut}$ = 2 mm from the stem node with $V_{wound}$ = 5 nL, $C_{wound}$ = 50 mM, and $E$ = 0.25, 1 and 2 mmol m$^{-2}$ s$^{-1}$ (light to dark green; all other parameters as in Section S4.A). The arrow marks the plug duration, which we define as the time during which $C_e$ is above half of its peak. **b,** Plug duration at LB (black) and duration of the wet state of the wound, $\tau_{wet}$ (gray, dashed), as a function of $E$. The plug duration is 23.0, 4.3 and 2.0 s, and $\tau_{wet}$ is 25.5, 5.6 and 2.6 s, for $E$ = 0.25, 1 and 2 mmol m$^{-2}$ s$^{-1}$, respectively.

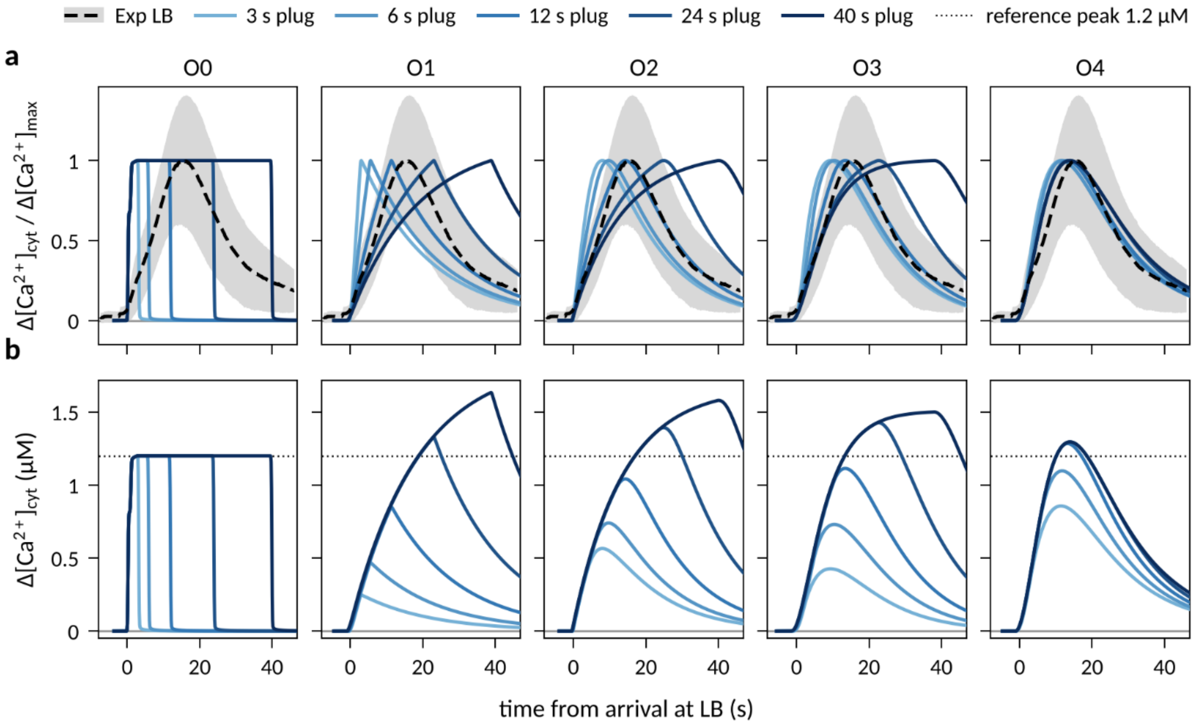


**Fig. S7. Model orders O0 to O4 (one column per order). a,** Response at LB to the five elicitor plugs (blue, light to dark for plug durations of 3 to 40 s), each normalized by its own peak and aligned at its arrival, and the measured response at LB (dashed black line, mean; gray band, ± SD across plants). **b,** The same responses in µM. Dotted line, the reference peak of 1.2 µM.

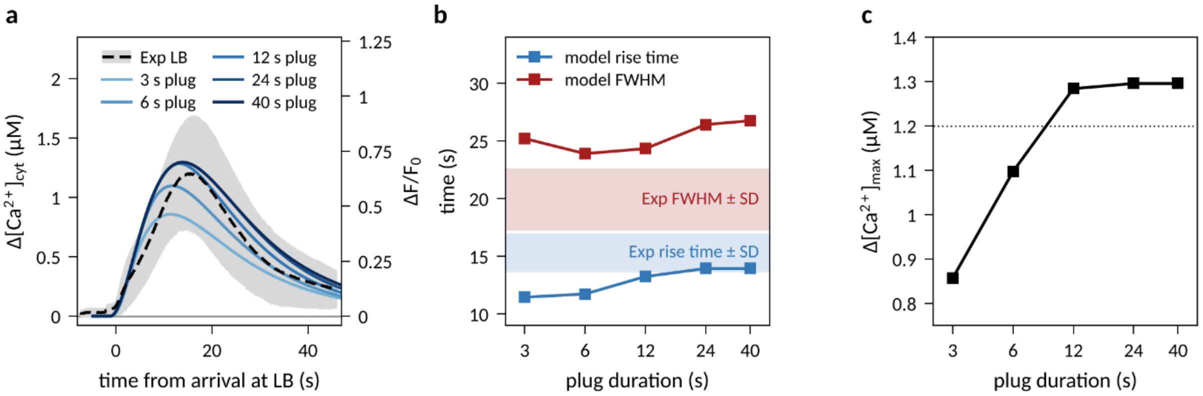


**Fig. S8. Fit of the model to the calcium response measured at LB (fitted parameters in Section S3.C). a,** Response of the model at LB to the five elicitor plugs (blue, light to dark for plug durations of 3, 6, 12, 24 and 40 s), together with the measured response (dashed black line, mean; gray band, ± SD across plants). The model response is read on the left axis, $\Delta[Ca^{2+}]_{cyt}$. The measured response is read on the right axis, $\Delta F/F_0$, which is scaled so that the mean measured peak falls at the reference peak of 1.2 µM. **b,** Rise time (blue squares) and FWHM (red squares) of the model response as a function of the plug duration (logarithmic axis). The shaded bands mark the measured mean ± SD of the rise time (blue, 15.3 ± 1.7 s) and of the FWHM (red, 19.9 ± 2.7 s). **c,** Peak of the model response as a function of the plug duration. The dotted line marks the reference peak.

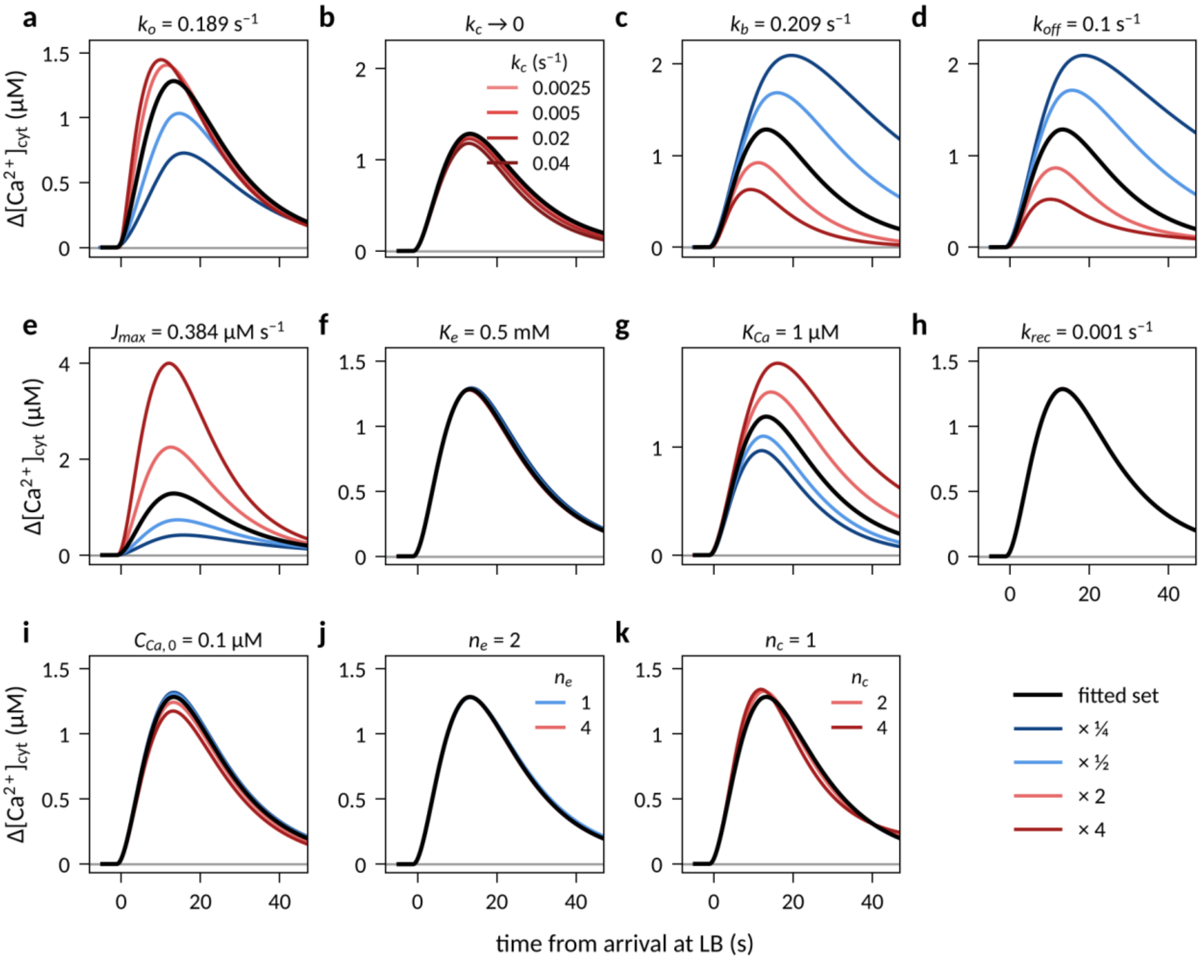


**Fig. S9. Response of the model to the 12 s elicitor plug when one parameter is changed.** In each panel (a to k), the parameter named above the panel is changed while the others are held at the fitted set; its fitted or set value is given above the panel. Black, the fitted set; blue, the parameter multiplied by ¼ and ½; red, multiplied by 2 and 4. For $k_c$, $n_e$ and $n_c$, the values are given in the panel. The vertical scale differs between panels.

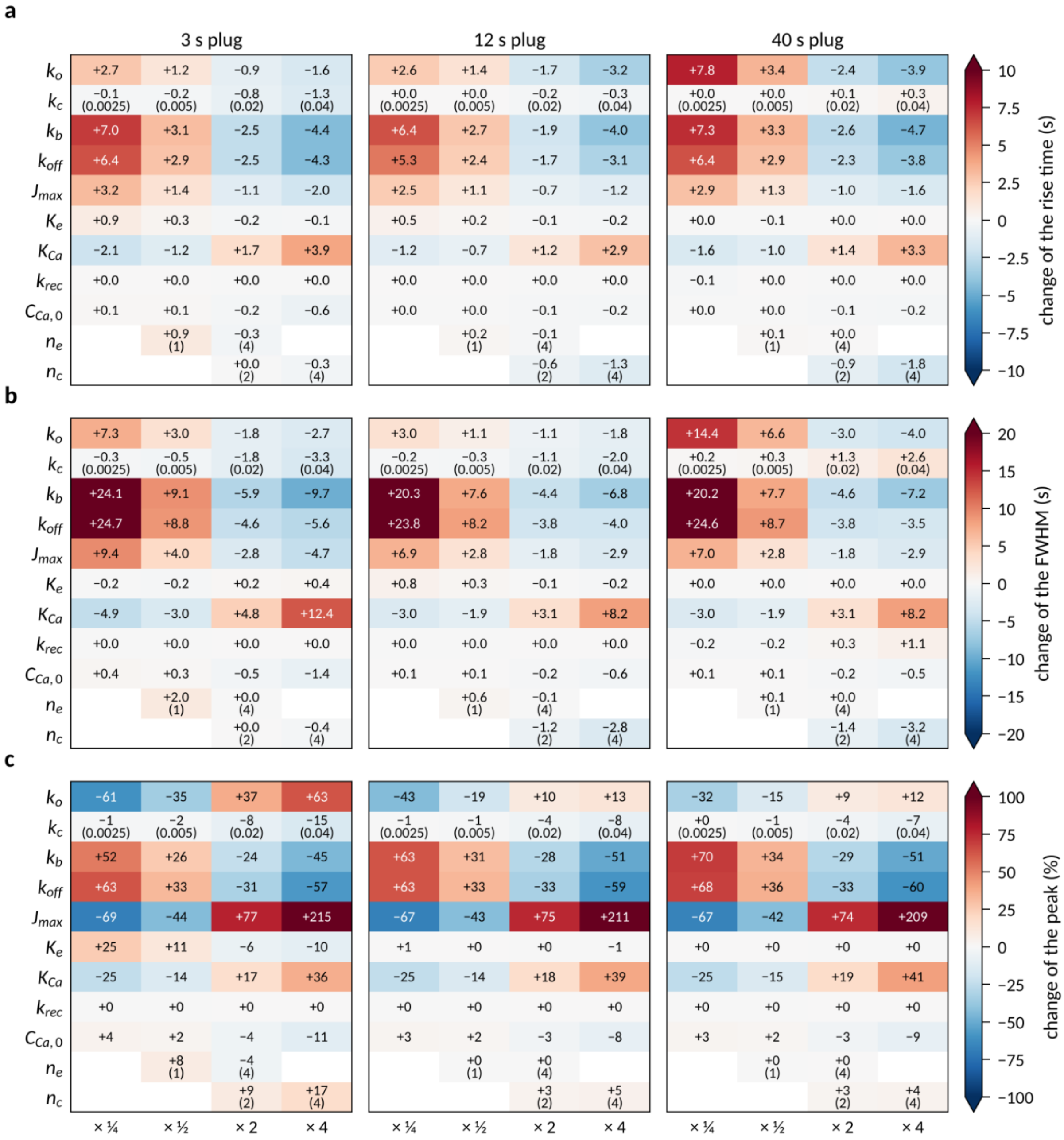


**Fig. S10. Change of the rise time (a; s), the FWHM (b; s) and the peak (c; %) of the response of the model, relative to the fitted set, when one parameter is changed, for the 3, 12 and 40 s plugs.** Red, increase; blue, decrease. For $k_c$, $n_e$ and $n_c$, the value that is used is given in brackets.

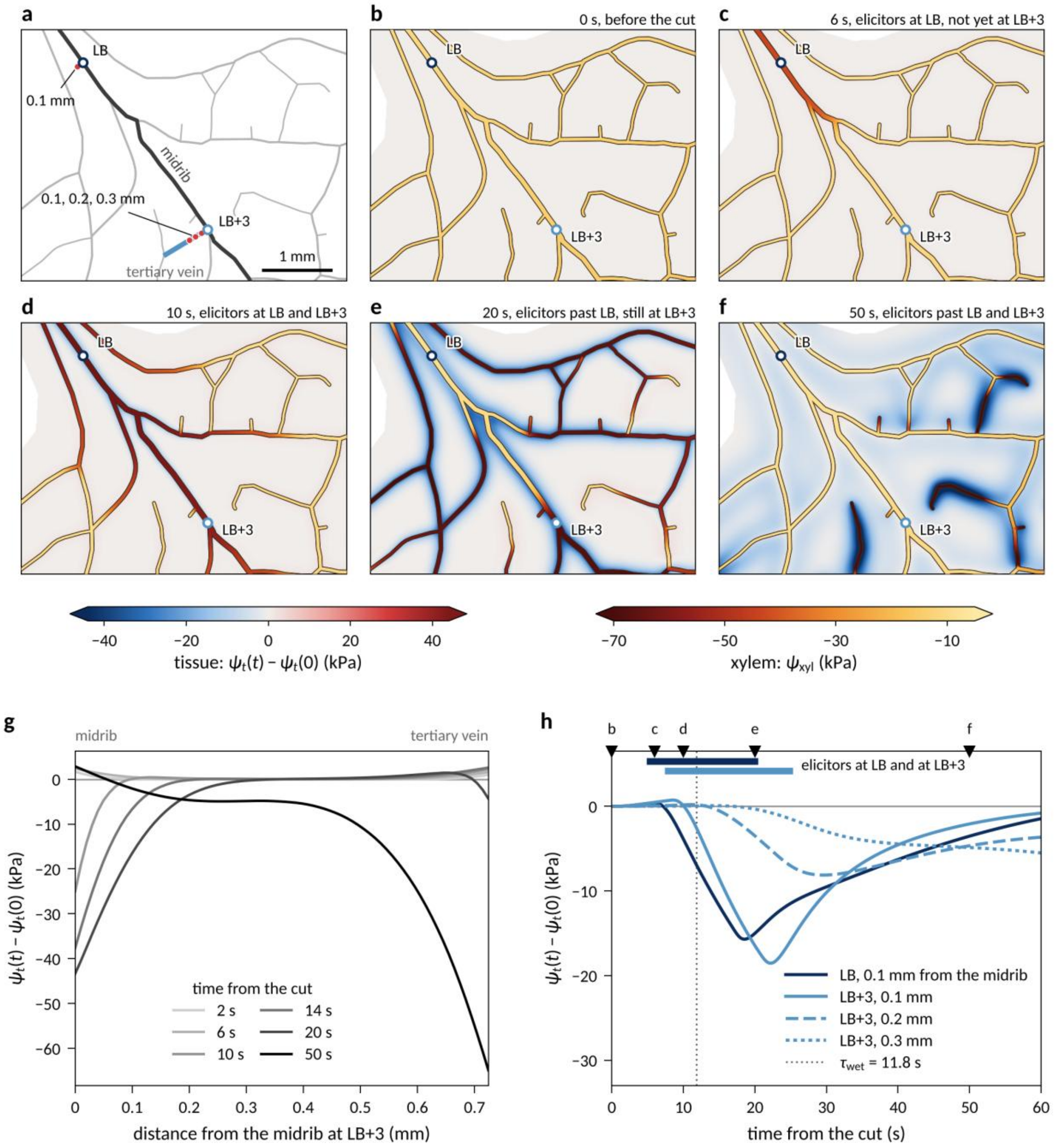



**Fig. S11. Water potential of the xylem and change of the water potential of the tissue after a petiole cut (case of Section S4.A). a,** Close-up of L3 around LB and LB+3 (open circles), with the midrib (dark) and the other veins (gray). Blue line, transect from the midrib at LB+3 to the nearest tertiary vein, 0.72 mm away. Red dots, points at 0.1 mm from the midrib at LB and at 0.1, 0.2 and 0.3 mm at LB+3. Scale bar, 1 mm. **b to f,** Change of the water potential of the tissue from its value before the cut, $\psi_t(t) - \psi_t(0)$ (blue-red scale), and water potential of the xylem, $\psi_{xyl}$ (veins, yellow-red scale), before the cut (b) and 6, 10, 20 and 50 s after it (c to f). The elicitors are at LB from around 5 to 20 s and at LB+3 from around 8 to 25 s, and the wound liquid is used up at $\tau_{wet}$ = 11.8 s. Before the elicitors arrive, the changes in the tissue and in the xylem are about 3 kPa or less and are not visible on these color scales. **g,** $\psi_t(t) - \psi_t(0)$ along the transect of a. **h,** $\psi_t(t) - \psi_t(0)$ over time at the points marked in a. Bars, time during which the elicitors are at LB (dark) and at LB+3 (light); dotted line, $\tau_{wet}$; triangles, times of b to f.

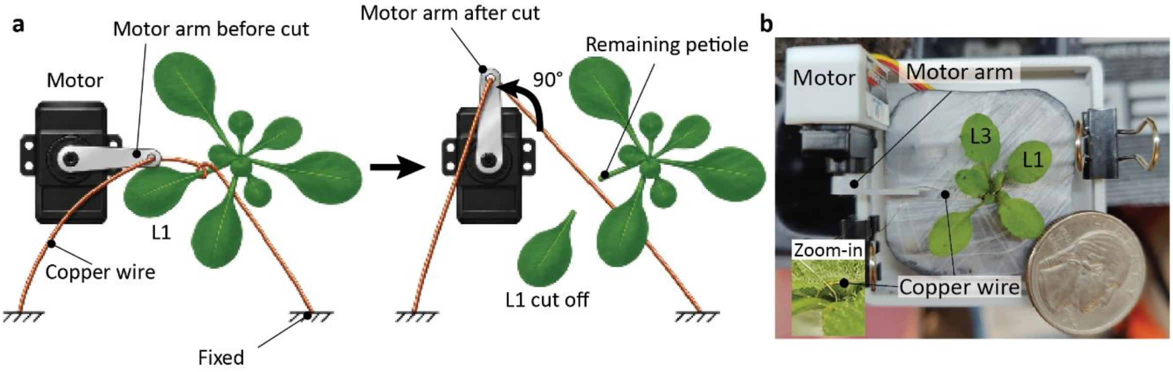


**Fig. S12. Details on the automated cutter. a,** Schematic of the in-situ wire-cutting mechanism before and after actuation. **b,** Photograph of the assembled cutting system with an *Arabidopsis* rosette. The two ends of the copper wire are fixed to the surrounding frame using clips. The inset shows a magnified view of the wire looped around the L1 petiole before actuation.

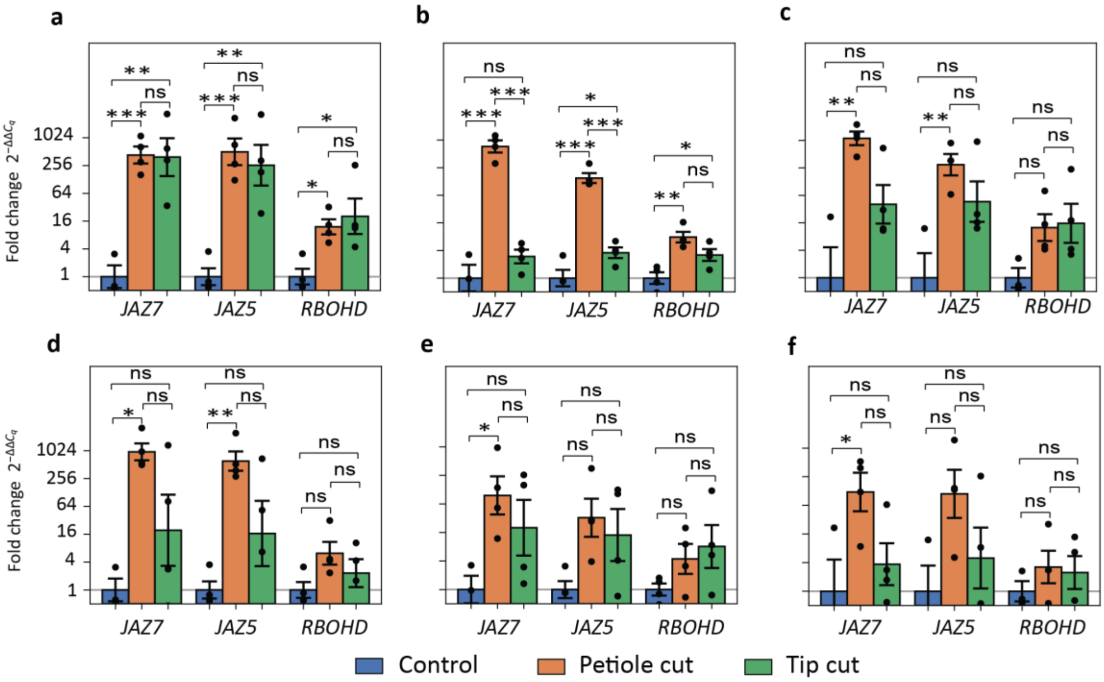



**Fig. S13. Wound-induced gene expression in local and distal leaves following petiole cut and tip cut.** Relative expression levels of *JAZ7*, *JAZ5*, and *RBOHD* in L1 (a, d), L3 (b, e), and L6 (c, f) at 30 min (a–c) and 60 min (d–f) following petiole cut or tip cut. Leaves collected and immediately frozen at 0 min served as controls (blue), while petiole cut and tip cut treatments are shown in orange and green, respectively. Bars represent relative transcript abundance $2^{-\Delta\Delta Cq}$, with error bars indicating the SE propagated from $\Delta\Delta Cq$. Statistical comparisons were performed on $\Delta Cq$ values using one-way ANOVA followed by Tukey's HSD test. Biological replicates: $n$ = 3–4 per group.

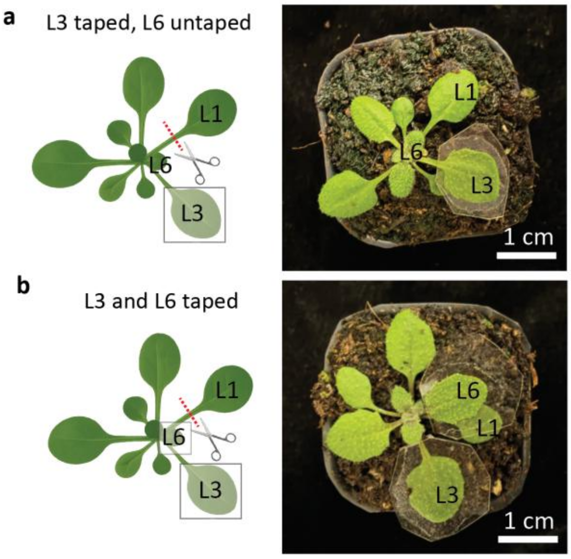


**Fig. S14. Experimental setup for leaf taping experiments. a-b,** Schematics (left) and representative photographs (right) of *Arabidopsis* plants with (a) L3 taped and L6 untaped or (b) both L3 and L6 taped. Transparent tape was applied to the leaves approximately 4 h before wounding to block transpiration. Red dashed lines indicate the site of the L1 petiole cut. Scale bars, 1 cm.

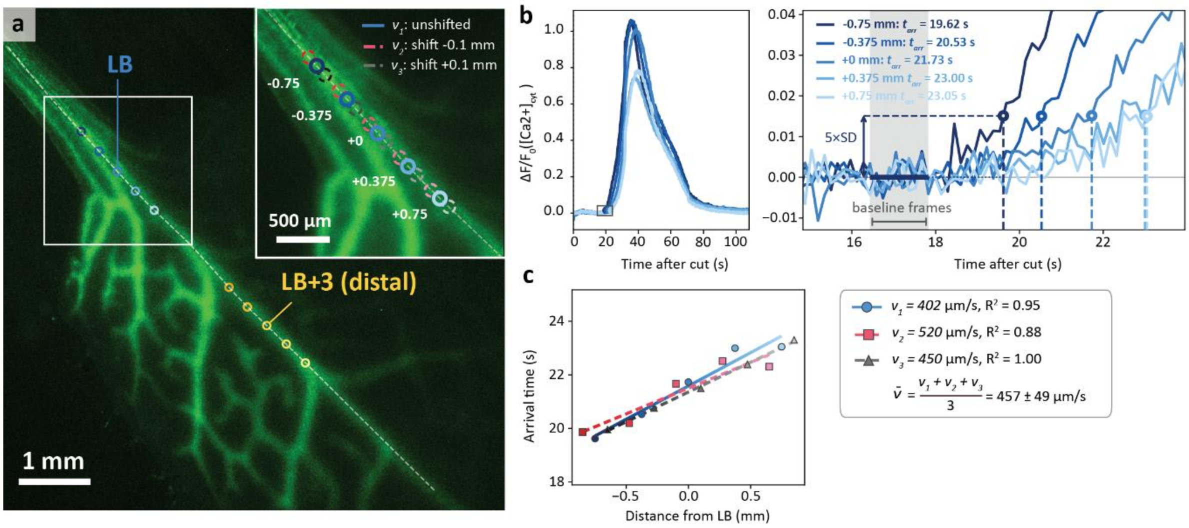


**Fig. S15. Extraction of the calcium wave velocity from fluorescence imaging. a,** Representative fluorescence image of plant C26 at $t$ = 37.7 s. The dashed line indicates the midrib path. Five circular regions of interest (ROIs; radius = 15 pixels) were positioned along the midrib at −0.75, −0.375, 0, +0.375, and +0.75 mm relative to the leaf base (LB), defined as the junction between the petiole and leaf blade. Yellow ROIs indicate the distal measurement position at LB + 3 mm. The inset shows an enlarged view of the boxed region and three sets of ROI positions used to independently estimate the propagation velocity: the original positions and two sets shifted by −0.1 mm and +0.1 mm along the midrib. The velocities calculated from these three ROI configurations are denoted as $v_1$, $v_2$, and $v_3$, respectively, and their mean was used as the final velocity estimate. **b,** Left: Normalized fluorescence intensity ($\Delta F/F_0$) over time for the five ROIs in the original configuration ($v_1$). $F_0$ defined as the mean intensity over a 10-frame baseline window. Right: Enlarged view of the boxed region showing the determination of calcium wave arrival times ($t_{arr}$). The baseline window is shaded gray. The detection threshold for each ROI was defined as its baseline mean plus five times the pooled baseline standard deviation (5 × SD). Colored circles and dashed vertical lines indicate the arrival times of the five ROIs. **c,** Linear regression of calcium wave arrival time against distance from LB for the three ROI configurations ($v_1$, circles; $v_2$, squares; $v_3$, triangles). The propagation velocity for each configuration was calculated as the inverse slope of the ordinary least-squares fit. The final propagation velocity was calculated as the mean of the three independently estimated velocities.

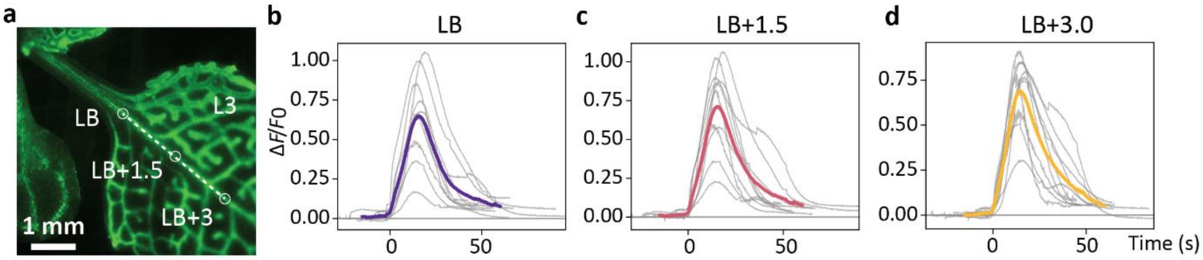


**Fig. S16. Calcium wave dynamics at different positions along the leaf midrib following a petiole cut. a,** Representative fluorescence image of an *Arabidopsis thaliana* leaf showing three regions of interest (ROIs) positioned along the leaf midrib: the leaf base (LB), 1.5 mm distal to the leaf base (LB+1.5), and 3.0 mm distal to the leaf base (LB+3.0). The white dotted line indicates the alignment of the three ROIs along the leaf midrib. **b-d,** Temporal profiles of normalized fluorescence changes ($\Delta F/F_0$) at LB (b), LB+1.5 (c), and LB+3.0 (d) following the petiole cut. Gray curves represent individual experimental replicates, while colored curves highlight representative responses at each position ($n = 10$).

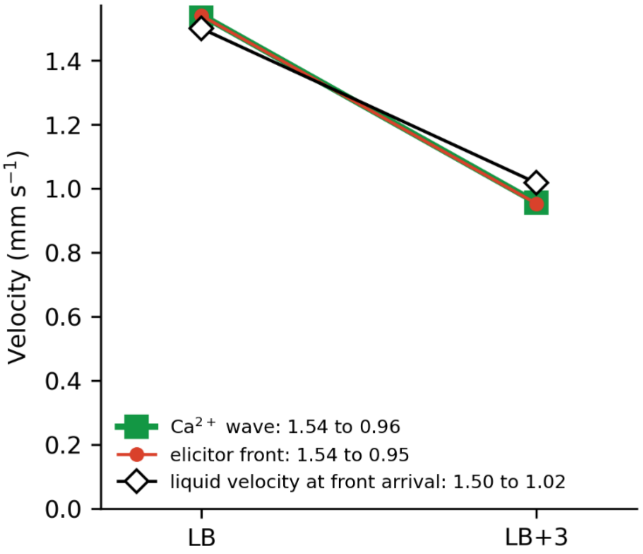


**Fig. S17. Predicted slowing of the $Ca^{2+}$ wave along the L3 midrib.** Velocity at LB and LB+3 of the $Ca^{2+}$ wave (green squares), of the elicitor front (orange circles), and of the liquid in the vessels (open diamonds), for the petiole cut of Section S4.A. The three velocities decrease from 1.54, 1.54 and 1.50 mm $s^{-1}$ at LB to 0.96, 0.95 and 1.02 mm $s^{-1}$ at LB+3, respectively. The predicted slowing of the $Ca^{2+}$ wave along the leaf is consistent with the experimental observations (Fig. 4c).

### S6. Supplementary tables

**Table S1. Symbol definition.**

| Quantity | Symbol | Units |
| --- | --- | --- |
| Tissue sheet (two-dimensional domain of the non-vascular tissue) | $\Omega$ | - |
| Vein curves (centerlines of the xylem bundles) | $\Gamma$ | - |
| Arc length along a xylem bundle | $s$ | m |
| Stem node | $N$ | - |
| Water potential | $\psi$ | Pa |
| Pressure (xylem/turgor pressure) | $P$ | Pa |
| Osmotic pressure | $\pi$ | Pa |
| Elicitor concentration | $C_e$ | $\text{mol m}^{-3}$ |
| Transpiration flux per leaf face | $E$ | $\text{mol m}^{-2}\text{ s}^{-1}$ |
| Water flux | $J$ | $\text{mol m}^{-2}\text{ s}^{-1}$ |
| Volume flow along a xylem bundle | $Q$ | $\text{m}^{3}\text{ s}^{-1}$ |
| Mean velocity in the vessels | $v_{ves}$ | $\text{m s}^{-1}$ |
| Hydraulic conductivity of the tissue | $\mathcal{k}_t$ | $\text{mol m}^{-1}\text{ Pa}^{-1}\text{ s}^{-1}$ |
| Hydraulic conductivity of a vessel | $\mathcal{k}_{ves}$ | $\text{mol m}^{-1}\text{ Pa}^{-1}\text{ s}^{-1}$ |
| Axial hydraulic conductivity of a xylem bundle | $\mathcal{K}_{xyl}$ | $\text{mol m Pa}^{-1}\text{ s}^{-1}$ |
| Hydraulic capacity of the vessels; of the tissue | $\xi_{xyl}$; $\xi_t$ | $\text{mol m}^{-3}\text{ Pa}^{-1}$ |
| Poroelastic diffusivity of the xylem bundles; of the tissue | $\kappa_{xyl}$; $\kappa_t$ | $\text{m}^{2}\text{ s}^{-1}$ |
| Cross-section of the xylem bundle | $A_{xyl}$ | $\text{m}^{2}$ |
| Thickness of the leaf (tissue sheet) | $d_{th}$ | m |
| Radius of a vessel | $l_{ves}$ | m |
| Xylem-tissue permeability | $L_{x\text{-}t}$ | $\text{m Pa}^{-1}\text{ s}^{-1}$ |
| Perimeter of the xylem-tissue interface | $\wp_{bs}$ | m |
| Soil-to-stem conductance per unit leaf area | $h_{stem}$ | $\text{mol m}^{-2}\text{ Pa}^{-1}\text{ s}^{-1}$ |
| Leaf area of the modeled plant | $A_{plant}$ | $\text{m}^{2}$ |
| Diffusion coefficient of the elicitors | $D$ | $\text{m}^{2}\text{ s}^{-1}$ |
| Effective dispersive diffusivity of the elicitors | $D_{eff}$ | $\text{m}^{2}\text{ s}^{-1}$ |
| Fractions of available, open and blocked channels | $A$, $O$, $B$ | - |
| Cytosolic calcium concentration | $C_{Ca}$ | µM |
| Molar volume of water | $\bar{\nu}$ | $\text{m}^{3}\text{ mol}^{-1}$ |
| Distance of the cut from the stem node | $l_{cut}$ | m |
| Threshold length | $l_{th}$ | m |
| Volume of the wound liquid | $V_{wound}$ | $\text{m}^{3}$ |
| Elicitor concentration in the wound liquid | $C_{wound}$ | $\text{mol m}^{-3}$ |
| Volume flow through the cut | $Q_{cut}$ | $\text{m}^{3}\text{ s}^{-1}$ |
| Duration of the wet state | $\tau_{wet}$ | s |

**Table S2. Values of the model parameters.**

| Quantity | Symbol | Value | Units | Source |
| --- | --- | --- | --- | --- |
| Leaf thickness | $d_{th}$ | 200 | µm | (*1*) |
| Leaf area of the modeled plant | $A_{plant}$ | 1.2-2.5 | $cm^2$ | this work |
| Leaf area of leaf 3 | $A_{L3}$ | 0.5-1 | $cm^2$ | this work |
| Cut position from the stem node | $l_{cut}$ | 0.5-3 | mm | this work |
| Molar volume of water | $\bar{\nu}$ | $1.8 \cdot 10^{-5}$ | $m^3\ mol^{-1}$ | - |
| Transpiration flux per leaf area | $E$ | 0.25-2 | $mmol\ m^{-2}\ s^{-1}$ | this work |
| Tissue hydraulic conductivity | $\mathcal{k}_t$ | $3 \cdot 10^{-12}$ | $mol\ m^{-1}\ Pa^{-1}\ s^{-1}$ | (*1*) |
| Tissue hydraulic capacity | $\xi_t$ | $5 \cdot 10^{-3}$ | $mol\ m^{-3}\ Pa^{-1}$ | (*1*) |
| Xylem-tissue permeability | $L_{x\text{-}t}$ | $1 \cdot 10^{-12}$ | $m\ Pa^{-1}\ s^{-1}$ | (*1*) |
| Interface perimeter: midrib, secondary, tertiary | $\wp_{bs}$ | 750, 480, 310 | µm | (*7*, *8*) |
| Axial hydraulic conductivity: midrib, secondary, tertiary | $\mathcal{K}_{xyl}$ | 4, 0.92, 0.21 ($\cdot 10^{-14}$) | $mol\ m\ Pa^{-1}\ s^{-1}$ | (*7*, *8*) |
| Cross-section of the xylem bundle: midrib, secondary, tertiary | $A_{xyl}$ | 580, 240, 100 | $µm^2$ | (*7*, *8*) |
| Vessel hydraulic capacity | $\xi_{xyl}$ | $5 \cdot 10^{-5}$ | $mol\ m^{-3}\ Pa^{-1}$ | (*1*) |
| Soil-to-stem conductance per unit leaf area | $h_{stem}$ | $2.0 \cdot 10^{-7}$ | $mol\ m^{-2}\ Pa^{-1}\ s^{-1}$ | (*8*) |
| Volume of the wound liquid | $V_{wound}$ | 5-10 | nL | Equation S30 |
| Elicitor concentration in the wound liquid | $C_{wound}$ | 50 | $mol\ m^{-3}$ | (*13*) |
| Diffusion coefficient of the elicitors | $D$ | $7 \cdot 10^{-10}$ | $m^2\ s^{-1}$ | (*31*) |
| Opening threshold | $K_e$ | 0.5 | $mol\ m^{-3}$ | (*13*, *24*, *32*) |
| Hill exponent of the opening | $n_e$ | 2 | - | (*25*) |
| Hill exponent of the blocking | $n_c$ | 1 | - | (*15*, *17*) |
| Maximal blocking rate | $k_b$ | 0.209 | $s^{-1}$ | fitted (Section S3) |
| Closing rate | $k_c$ | 0 | $s^{-1}$ | fitted (Section S3) |
| Maximal opening rate | $k_o$ | 0.189 | $s^{-1}$ | fitted (Section S3) |
| Blocking threshold | $K_{Ca}$ | 1.0 | µM | (*15*, *26*) |
| Recovery rate from the block | $k_{rec}$ | $1.0 \cdot 10^{-3}$ | $s^{-1}$ | (*13*, *14*, *27*) |
| Calcium efflux rate | $k_{off}$ | 0.10 | $s^{-1}$ | this work |
| Calcium influx with all channels open | $J_{max}$ | 0.384 | $µM\ s^{-1}$ | fitted (Section S3) |
| Resting cytosolic calcium concentration | $C_{Ca,0}$ | 0.1 | µM | (*17*, *33*) |

**Table S3. Best set of parameters for each model order.** We show the mismatch parameter, $\delta$ (shape term + peak term), and the peak and the FWHM of the response to the 3 s plug (left of the arrow) and to the 40 s plug (right of the arrow). Rates in $s^{-1}$, $J_{\max}$ in $\mu M\ s^{-1}$, $\mathcal{A}$ in $\mu M\ mM^{-1}$, $k_{on}$ in $\mu M\ mM^{-1}\ s^{-1}$, $K_e$ in mM and $k_o/K_e^2$ in $s^{-1}\ mM^{-2}$. O4 is the fitted set of Section S3.C.

| Order | Fitted values | $\delta$ (shape + peak) | Peak (μM) | FWHM (s) |
| --- | --- | --- | --- | --- |
| O0 | $\mathcal{A} = 0.051$ | 1350.5 (1350.5 + 0.0) | 1.20 → 1.20 | 2.9 → 39.6 |
| O1 | $k_{on} = 0.0043$, $k_{off} = 0.054$ | 477.2 (446.4 + 30.7) | 0.25 → 1.63 | 14.9 → 41.7 |
| O2 | $J_{max} = 0.12$, $k_{off} = 0.073$, $K_e = 0.097$ | 470.0 (455.7 + 14.2) | 0.57 → 1.58 | 19.6 → 45.9 |
| O3 | $k_o/K_e^2 = 4.2 \times 10^{-4}$, $k_c = 0.084$, $k_{off} = 0.152$, $J_{\max} = 0.31$ | 420.7 (403.9 + 16.8) | 0.43 → 1.50 | 21.9 → 46.5 |
| O4 | $k_o = 0.19$, $k_c \to 0$, $k_b = 0.21$, $J_{\max} = 0.38$ | 79.5 (76.8 + 2.7) | 0.86 → 1.30 | 25.2 → 26.7 |

**Table S4.** Rise time, FWHM and peak of the response of the model to each elicitor plug, and the difference of the rise time and of the FWHM from the values measured at LB (rise time 15.3 ± 1.7 s, FWHM 19.9 ± 2.7 s; mean ± SD across plants). The difference is given in seconds and, in brackets, divided by the measured SD (1.7 s for the rise time and 2.7 s for the FWHM). For example, for the 6 s plug, the rise time of the model is 3.6 s shorter than the measured one, i.e., 2.1 SD.

| Quantity | 3 s | 6 s | 12 s | 24 s | 40 s |
| --- | --- | --- | --- | --- | --- |
| Rise time (s) | 11.5 | 11.7 | 13.2 | 13.9 | 13.9 |
| Difference from measured, s (SD) | −3.8 (−2.3) | −3.6 (−2.1) | −2.1 (−1.2) | −1.4 (−0.8) | −1.4 (−0.8) |
| FWHM (s) | 25.2 | 23.9 | 24.3 | 26.4 | 26.7 |
| Difference from measured, s (SD) | +5.3 (+2.0) | +4.0 (+1.5) | +4.4 (+1.6) | +6.5 (+2.4) | +6.8 (+2.5) |
| Peak (μM) | 0.86 | 1.10 | 1.28 | 1.30 | 1.30 |

**Table S5. RT–qPCR analysis 30 min after cutting.** Fold changes and statistical comparisons of *JAZ7*, *JAZ5* and *RBOHD* expression in L1 (Fig. 2f), L3 (Fig. 2g) and L6 (Fig. S13) following petiole or tip cutting. Fold changes are relative to the unwounded control. $P$ values are from one-way ANOVA followed by Tukey’s HSD; $P < 0.05$ was considered significant. C, control; P, petiole cut; T, tip cut.

| | | $n$ | Fold change | ANOVA | | Tukey $p$ | | |
|---|---|---|---|---|---|---|---|---|
| **Leaf** | **Gene** | **C / P / T** | **C / P / T** | **$F$ (df)** | **$p$** | **C vs P** | **C vs T** | **P vs T** |
| L1 | *JAZ7* | 3 / 4 / 4 | 1.00 / 434 / 391 | 21.4 (2, 8) | 0.000619 | 0.000989 | 0.00111 | 0.993 |
| | *JAZ5* | 4 / 4 / 4 | 1.00 / 509 / 261 | 21.3 (2, 9) | 0.00039 | 0.000573 | 0.00128 | 0.804 |
| | *RBOHD* | 4 / 4 / 4 | 1.00 / 12.0 / 20.3 | 7.22 (2, 9) | 0.0135 | 0.0399 | 0.0153 | 0.813 |
| L3 | *JAZ7* | 3 / 4 / 4 | 1.00 / 742 / 2.96 | 71.5 (2, 8) | 7.87e-06 | 1.33e-05 | 0.243 | 2.85e-05 |
| | *JAZ5* | 4 / 4 / 4 | 1.00 / 152 / 3.58 | 67.2 (2, 9) | 3.89e-06 | 3.85e-06 | 0.0473 | 4.29e-05 |
| | *RBOHD* | 4 / 4 / 4 | 1.00 / 7.82 / 3.18 | 13.2 (2, 9) | 0.0021 | 0.00161 | 0.0431 | 0.117 |
| L6 | *JAZ7* | 3 / 4 / 4 | 1.00 / 1140 / 40.8 | 12.6 (2, 8) | 0.00334 | 0.0026 | 0.0682 | 0.077 |
| | *JAZ5* | 3 / 4 / 4 | 1.00 / 301 / 46.7 | 8.96 (2, 8) | 0.00907 | 0.00746 | 0.0521 | 0.349 |
| | *RBOHD* | 3 / 4 / 4 | 1.00 / 12.6 / 15.6 | 3.29 (2, 8) | 0.0906 | *0.136* | *0.104* | *0.978* |

**Table S6. RT–qPCR analysis 60 min after cutting.** Fold changes and statistical comparisons of *JAZ7*, *JAZ5* and *RBOHD* expression in L1, L3 and L6 following petiole or tip cutting (Fig. S13). Fold changes are relative to the unwounded control. $P$ values are from one-way ANOVA followed by Tukey’s HSD; $P < 0.05$ was considered significant. C, control; P, petiole cut; T, tip cut.

| | | $n$ | **Fold change** | **ANOVA** | | **Tukey $p$** | | |
|---|---|---|---|---|---|---|---|---|
| **Leaf** | **Gene** | **C / P / T** | **C / P / T** | **$F$ (df)** | $p$ | **C vs P** | **C vs T** | **P vs T** |
| L1 | *JAZ7* | 3 / 4 / 4 | 1.00 / 970 / 19.5 | 8.00 (2, 8) | 0.0123 | 0.0106 | 0.261 | 0.0953 |
| | *JAZ5* | 4 / 4 / 4 | 1.00 / 612 / 16.6 | 10.2 (2, 9) | 0.00492 | 0.00384 | 0.175 | 0.0757 |
| | *RBOHD* | 4 / 4 / 4 | 1.00 / 6.20 / 2.31 | 2.61 (2, 9) | 0.128 | *0.11* | *0.567* | *0.464* |
| L3 | *JAZ7* | 3 / 4 / 4 | 1.00 / 96.7 / 20.2 | 4.16 (2, 8) | 0.0577 | *0.0492* | *0.204* | *0.562* |
| | *JAZ5* | 4 / 4 / 4 | 1.00 / 32.7 / 14.1 | 3.79 (2, 9) | 0.0641 | *0.0637* | *0.167* | *0.805* |
| | *RBOHD* | 4 / 4 / 4 | 1.00 / 4.45 / 8.10 | 2.04 (2, 9) | 0.185 | *0.381* | *0.177* | *0.842* |
| L6 | *JAZ7* | 3 / 4 / 4 | 1.00 / 122 / 3.71 | 4.85 (2, 8) | 0.0418 | 0.0453 | 0.715 | 0.114 |
| | *JAZ5* | 3 / 4 / 4 | 1.00 / 112 / 5.00 | 3.18 (2, 8) | 0.0964 | *0.094* | *0.697* | *0.254* |
| | *RBOHD* | 3 / 4 / 4 | 1.00 / 3.23 / 2.47 | 0.60 (2, 8) | 0.569 | *0.558* | *0.7* | *0.962* |

**Table S7. Primer sequences used for RT–qPCR analysis.**

| Gene | Primer name | Sequence (5′–3′) |
| --- | --- | --- |
| *JAZ7* | JAZ7_qPCR-F2 | GATCCTCCAACAATCCCAAA |
| *JAZ7* | JAZ7_qPCR-R2 | TGGTAAGGGGAAGTTGCT |
| *JAZ5* | JAZ5_qPCR-F1 | TCATCGTCCTCCCAAGC |
| *JAZ5* | JAZ5_qPCR-R1 | CACCGTCTGATTTGATATGGG |
| *RBOHD* | RbohD_qPCR-F1 | CCACGTTTAATTGCCGCG |
| *RBOHD* | RbohD_qPCR-R1 | GCTAGTCGGTTGATCCCCAAA |
| *ACTIN2* | qPCR-ACTIN2-F | CTCATCTTCTTCCGCTCTTTCCCAAG |
| *ACTIN2* | qPCR-ACTIN2-R | CACCATCACCAGAATCCAGCACA |

**Table S8. Statistics between VPD and calcium wave probability.**

Y, a calcium wave was detected in leaf L3 after petiole cutting; total, number of valid replicates at each VPD. $\text{L3 calcium wave probability (\%)} = \text{Y/total} \times 100$. The lower success rate at VPD > 0.8 kPa in the preliminary experiments motivated fixing VPD at 0.8 kPa for subsequent experiments.

| VPD (kPa) | Replicates with L3 calcium wave (Y/total) | L3 calcium wave probability (%) |
| --- | --- | --- |
| 2.5 | 1/1 | 100 |
| 2 | 1/4 | 25.0 |
| 1.1 | 0/1 | 0 |
| 1 | 2/4 | 50.0 |
| 0.9 | 4/6 | 66.7 |
| 0.8 | 36/43 | 83.7 |
| 0.6 | 1/2 | 50.0 |
| 0.5 | 1/1 | 100 |
| **> 0.8** | **8/16** | **50.0** |
| **≤ 0.8** | **38/46** | **82.6** |
| **All** | **46/62** | **74.2** |

**Table S9. Transpiration data list.**

| Replicate | PAR ($\mu mol\ m^{-2}\ s^{-1}$) | $E_{before\ cut}$ ($mmol\ m^{-2}\ s^{-1}$) | $E_{after\ cut}$ ($mmol\ m^{-2}\ s^{-1}$) | Relative change (%) | Range / $E_{before\ cut}$ (%) | SE / $E_{before\ cut}$ (%) | SD / $E_{before\ cut}$ (%) |
| --- | --- | --- | --- | --- | --- | --- | --- |
| C2 | 300 | 1.293 | 1.367 | +5.7 | 7.69 | 1.14 | 2.80 |
| C4 | 100 | 0.593 | 0.606 | +2.3 | 7.33 | 1.13 | 2.78 |
| C10 | 200 | 1.498 | 1.527 | +1.9 | 4.08 | 0.64 | 1.58 |
| C12 | 100 | 1.378 | 1.655 | +20.1 | 36.21 | 6.98 | 17.11 |
| C16 | 0 | 0.492 | 0.496 | +0.8 | 4.94 | 0.80 | 1.97 |
| C20 | 50 | 0.706 | 0.774 | +9.6 | 11.54 | 1.99 | 4.87 |
| C23 | 0 | 0.219 | 0.254 | +16.3 | 30.88 | 4.99 | 12.22 |
| C24 | 200 | 1.849 | 1.860 | +0.8 | 1.27 | 0.21 | 0.51 |
| C25 | 250 | 1.749 | 1.750 | +0.1 | 0.85 | 0.14 | 0.35 |
| C26 | 0 | 0.445 | 0.454 | +2.0 | 5.45 | 0.87 | 2.14 |
| C29 | 350 | 1.270 | 1.267 | −0.3 | 3.20 | 0.47 | 1.14 |

$E_{before\ cut}$: corrected mean of the six measurements (1 min) immediately preceding the cut point. $E_{after\ cut}$: corrected mean of six consecutive measurements starting at the cut point (the first post-cut sample). PAR is the light intensity set in the chamber for each replicate. $\text{Relative change (\%)} = (E_{after\ cut}/E_{before\ cut} - 1) \times 100$. Range, SE and SD were calculated from the six post-cut sampling points and are expressed as a percentage of $E_{before\ cut}$ (value / $E_{before\ cut}$ × 100). $\text{Range} = E_{max} - E_{min}$; SD is the sample standard deviation ($n - 1$ denominator); $\text{SE} = \text{SD}/\sqrt{6}$.

**Table S10. Time spent by the calcium wave in the stem.**

| Replicate | $l_{cut}$ (mm) | $l_{3LB}$ (mm) | $v_{LB}$ (mm $s^{-1}$) | $t_{ar}$ (s) | $(l_{cut} + l_{3LB})/v_{LB}$ (s) | $t_{stem}$ (s) | $t_{stem} * v_{LB}$ (mm) | $E$ (mmol $m^{-2}$ $s^{-1}$) |
|---|---|---|---|---|---|---|---|---|
| C2 | 1.90 | 7.30 | 2.06 ± 0.34 | 10.61 ± 0.23 | 4.46 | 6.15 | 12.68 | 1.293 |
| C4 | 1.99 | 5.31 | 0.58 ± 0.03 | 14.98 ± 0.17 | 12.63 | 2.35 | 1.36 | 0.593 |
| C10 | 2.69 | 4.81 | 1.69 ± 0.02 | 10.38 ± 0.36 | 4.43 | 5.95 | 10.07 | 1.498 |
| C12 | 1.38 | 3.87 | 4.10 ± 1.15 | 2.22 ± 0.41 | 1.28 | 0.94 | 3.84 | 1.378 |
| C16 | 0.80 | 5.98 | 2.33 ± 0.30 | 8.94 ± 0.01 | 2.91 | 6.02 | 14.02 | 0.492 |
| C20 | 0.94 | 7.96 | 1.45 ± 0.58 | 8.41 ± 0.63 | 6.13 | 2.28 | 3.32 | 0.706 |
| C23 | 0.75 | 4.84 | 0.29 ± 0.04 | 18.11 ± 0.75 | 19.09 | −0.99 | −0.29 | 0.219 |
| C24 | 1.14 | 5.80 | 3.94 ± 2.02 | 9.95 ± 0.22 | 1.76 | 8.19 | 32.25 | 1.849 |
| C25 | 1.83 | 5.99 | 3.77 ± 0.26 | 2.01 ± 0.06 | 2.08 | −0.06 | −0.23 | 1.749 |
| C26 | 1.27 | 6.16 | 0.46 ± 0.05 | 21.59 ± 0.11 | 16.25 | 5.34 | 2.44 | 0.445 |
| C29 | 1.76 | 5.42 | 2.71 ± 0.52 | 6.37 ± 0.07 | 2.65 | 3.71 | 10.05 | 1.270 |

$l_{cut}$ is the distance from the stem to the cut on the leaf 1 petiole.

$l_{3LB}$ is the length of the leaf 3 petiole, from the stem to the leaf base.

$v_{LB}$ is the calcium wave velocity at the leaf base of leaf 3 and $t_{ar}$ the arrival time at the leaf base after the cut, as in Fig. 4b.

$t_{stem} = t_{ar} - (l_{cut} + l_{3LB})/v_{LB}$: the arrival time minus the time to travel $l_{cut}$ + $l_{3LB}$ at $v_{LB}$.

The time spent in the stem (the hidden length) is not constant across replicates.

#### Legends for Movies S1 to S9

**Movie S1. Calcium wave following a petiole cut.** Fluorescence time-lapse of an R-GECO1.2-expressing *A.th.* following a cut of the petiole of L1 near the stem (Fig. 2b). The calcium wave propagates into the distant leaves L3 and L6. Images were acquired every 1.5 s and are displayed at 10 frames per second (15 times real time). The time stamp is in seconds. Scale bar, 1 mm.

**Movie S2. Calcium wave following a tip cut.** Fluorescence time-lapse of an R-GECO1.2-expressing *A.th.* following a cut at the tip of L1 (Fig. 2c). The calcium response remains localized to the wounded leaf, and no calcium wave is detected in the distant leaves L3 and L6. Image acquisition and playback are as in Movie S1. Scale bar, 1 mm.

**Movie S3. Calcium wave following a petiole cut with transpiration suppressed in L3.** Fluorescence time-lapse of an R-GECO1.2-expressing *A.th.* following a cut of the petiole of L1 in a plant in which transpiration from L3 was suppressed by sealing both leaf surfaces with tape (Fig. 3a). The calcium wave propagates into the untaped leaf L6 but is not detected in the taped leaf L3. Image acquisition and playback are as in Movie S1. Scale bar, 1 mm.

**Movie S4. Calcium response following a petiole cut with transpiration suppressed in L3 and L6.** Fluorescence time-lapse of an R-GECO1.2-expressing *A.th.* following a cut of the petiole of L1 in a plant in which transpiration from L3 and L6 was suppressed by sealing both surfaces of each leaf with tape (Fig. 3b). No calcium wave is detected in either distal leaf. Image acquisition and playback are as in Movie S1. Scale bar, 1 mm.

**Movie S5. Assembly and operation of the automated cutter.** Demonstration of the assembly and operation of the automated cutter used for simultaneous measurements of whole-plant gas exchange and wound-induced calcium dynamics (Fig. 3f and Fig. S12). The pot is wrapped with parafilm to minimize evaporation from the soil. We loop the copper wire around the petiole of L1, and we assemble the servo motor and 3D-printed frame. We then trigger the motor via the Arduino board to cut the petiole.

**Movie S6. Numerical prediction of calcium wave propagation following a petiole cut.** Numerical prediction of the evolution of the elicitor concentration, $C_{\mathrm{e}}$ (left), and the rise in cytosolic calcium concentration above its resting value, $\Delta[\mathrm{Ca}^{2+}]\mathrm{cyt}$ (right), in the vein network of L1, L3, and L6 following a cut of the petiole of L1 (Fig. 5 and SI Section S4.A). The simulation was obtained using COMSOL with the following parameters: $l_{\mathrm{cut}} = 2$ mm, $E = 1$ mmol $\mathrm{m}^{-2}$ $\mathrm{s}^{-1}$ (indicated in the movie as 0.5 mmol $\mathrm{m}^{-2}$ $\mathrm{s}^{-1}$ per leaf surface), $V_{\mathrm{wound}} = 10$ nL, and $C_{\mathrm{wound}} = 50$ mM. The movie shows the first 100 s following the cut at four times real time. Veins are colored where the corresponding value exceeds 2% of the maximum of the color scale. Scale bar, 5 mm.

**Movie S7. Numerical prediction of the calcium response following a tip cut**. Numerical prediction of the evolution of the elicitor and cytosolic calcium concentrations, as in Movie S6, but for a cut 2 mm from the tip of L1 ($l_{\mathrm{cut}} = 12.5$ mm). Both the elicitors and the calcium response remain localized to the wounded leaf and do not reach the stem node within the 100 s shown. All other simulation parameters and visualization settings are as in Movie S6.

**Movie S8. Numerical prediction of calcium wave propagation following a petiole cut with transpiration suppressed in L3.** Numerical prediction of the evolution of the elicitor and cytosolic calcium concentrations, as in Movie S6, but with no transpiration from L3. The elicitors and the calcium wave propagate into L6, whereas in L3, the elicitors advance only approximately 1.5 mm into the petiole within the 100 s shown. All other simulation parameters and visualization settings are as in Movie S6.

**Movie S9. Numerical prediction of the calcium response following a petiole cut with transpiration suppressed in L3 and L6.** Numerical prediction of the evolution of the elicitor and cytosolic calcium concentrations, as in Movie S6, but with no transpiration from L3 and L6. The elicitors remain confined to the remaining petiole of L1 and the vicinity of the stem node within the 100 s shown, and no calcium wave propagates into the blades of L3 and L6. All other simulation parameters and visualization settings are as in Movie S6.
